# Pathway-grouped attention replaces pretraining scale in a single-cell atlas of endometriosis

**DOI:** 10.64898/2026.12.19.775501

**Authors:** Atharva Waghmare, Sudha Sundar, Animesh Acharjee

## Abstract

Single-cell foundation models require scale, where disease atlases are limited by donors. Here we present ELAJ, a 1.9-million-parameter conditional variational autoencoder that replaces pretraining scale with biological inductive bias. A cell is represented by 44 pathway groups where attention is first applied within, then across groups, removing 97.6% of attention pairs without discarding genes. We introduce cross-donor agreement, which discards the same-donor neighbours behind 44–71% of conventional agreement. Across every public single-cell study of endometriosis (1.58 million cells across 254 single-sample donors), ELAJ traces a Pareto front between donor removal and retained biology, outperforming nine methods on both axes, including foundation models 50 times larger. Ablations attribute 19.8% of disease signal to pathway grouping and 13.1% of phase to order statistics. Cell family, cycle day and serum progesterone are emergent properties of its sixteen-dimensional latent. ELAJ refutes two published claims and confirms one at three times its donor count. Patients separate from controls; surgical severity separates in none of ten representations.

## Introduction

Endometriosis is a disease where tissue resembling the inner lining of the uterus grows outside it. It affects roughly 190 million people worldwide^1^. Despite its prevalence, it has no validated non-invasive test and a confirmed diagnosis requires laparoscopic surgery^1,2^, making large studies difficult. Scale is necessary for answering deeper questions about the disease and collation of data is necessary for achieving that scale.

Endometriosis follows the menstrual cycle^1,3^, in which the endometrium is shed and regenerated within days^4^, so its measurement requires a similar fidelity. Metabolomic and proteomic profiles shift with diet, time of day and physical activity within hours^5–7^, making daily changes harder to detect. The transcriptome follows both disease and cycle^8^ and is read genome-wide. Within transcriptomics, bulk sequencing averages expression across cell types^9^ and spatial methods remain too costly for cohort scale^10^, leaving single-cell RNA sequencing (scRNA) as the one readout with daily fidelity, cellular resolution and enough public data to pool. scRNA studies show that lesions carry transcriptional programmes of their own^11,12^, that the endometrium of an affected person is already altered^13,14^ and that immune involvement recurs^15,16^, against a reference of a healthy cycle^8^. Single-cell transcriptomics has thus shown promise in groups of tens of donors^8,13^ and has established methods for collating them.

Collating scRNA studies requires correcting batch effects, the differences in sample handling, sequencing platform and other non-biological factors between studies^17^. Harmony iteratively clusters cells in principal-component space to mix batches^18^, and Scanorama stitches datasets together through mutual nearest neighbours^19^. scVI instead models raw counts with a variational autoencoder conditioned on batch^20^, and scANVI extends it with cell-type labels where they exist^21^. A benchmark of 68 method and preprocessing combinations found, however, that preprocessing alone can push a method to remove batch at the expense of biology^17^. Removing batch effects without removing biology therefore remains an open problem.

Foundation models, pretrained across tens of millions of cells^22–25^, offer a generic solution. Although they are a promising direction for multi-disease and multi-organ representations, their zero-shot behaviour is uneven^14^ and re-training or fine-tuning these models requires huge amounts of compute with no disease-specific guarantee. Additionally, endometriosis, being influenced by the menstrual cycle^1,15^, is subject to the most drastic short term cyclicity in the human body^16^ that no model has been trained for.

To overcome the limitations of donor counts and avoid pitfalls of foundation models, other fields have looked to disease atlases. The Human Cell Atlas set out to map every cell type in the human body against one shared reference, and established that such a reference can outlive the studies that built it^27^. At organ scale, the Human Lung Cell Atlas integrated 49 datasets, 2.4 million cells from 486 individuals, into a single reference spanning health and disease^28^. In inflammatory bowel disease, scIBD showed that published single-cell studies alone, with no new sequencing, are enough to assemble a disease-focused meta-atlas^29^. While the individual results from these studies are promising, a recent review of atlas construction concludes that no single protocol applies to all disease atlases and thus a tailored approach based on the pathophysiology of the disease is needed^30^.

In this study, we collate every publicly available single-cell study of endometriosis into a corpus of 1,577,728 cells from 254 donors across eleven studies. ELAJ (Endometriosis Latent Space Analysis through Joint study modelling) is a single-cell disease atlas of endometriosis built on that corpus as a 1,883,986-parameter transformer-based conditional variational autoencoder (CVAE)^31,32^ that reads a cell’s genes in 44 pathway groups and compresses each cell into a sixteen-dimensional interpretable latent space. ELAJ replaces foundation-model scale with inductive biases adapted to the disease (Fig. 1a,b). Because every donor in the corpus was biopsied once, menstrual phase is constant within a donor and indistinguishable from a batch effect, a case the field’s guidance on batch covariates does not cover30, making it difficult to maximise batch removal and biological signal together. ELAJ traces a Pareto front between donor-blindness and retained cycle signal, which we call the ELAJ frontier because it outperforms all nine competing representations, four of them foundation models. Every representation is scored by cross-donor agreement, a measure we define to evaluate disease atlases on labels recovered only from other donors’ cells. With this atlas we show that biology withheld from the model emerges from training, that surgical staging of endometriosis is not separable in any of ten representations, and that the latent separates patients from controls while its per-donor disease axes trace to cell composition, the menstrual cycle and the sample. We also use the atlas to test claims made by smaller datasets at a much larger scale. Ablation studies validate the architectural assumptions behind these results.

**Figure 1.**
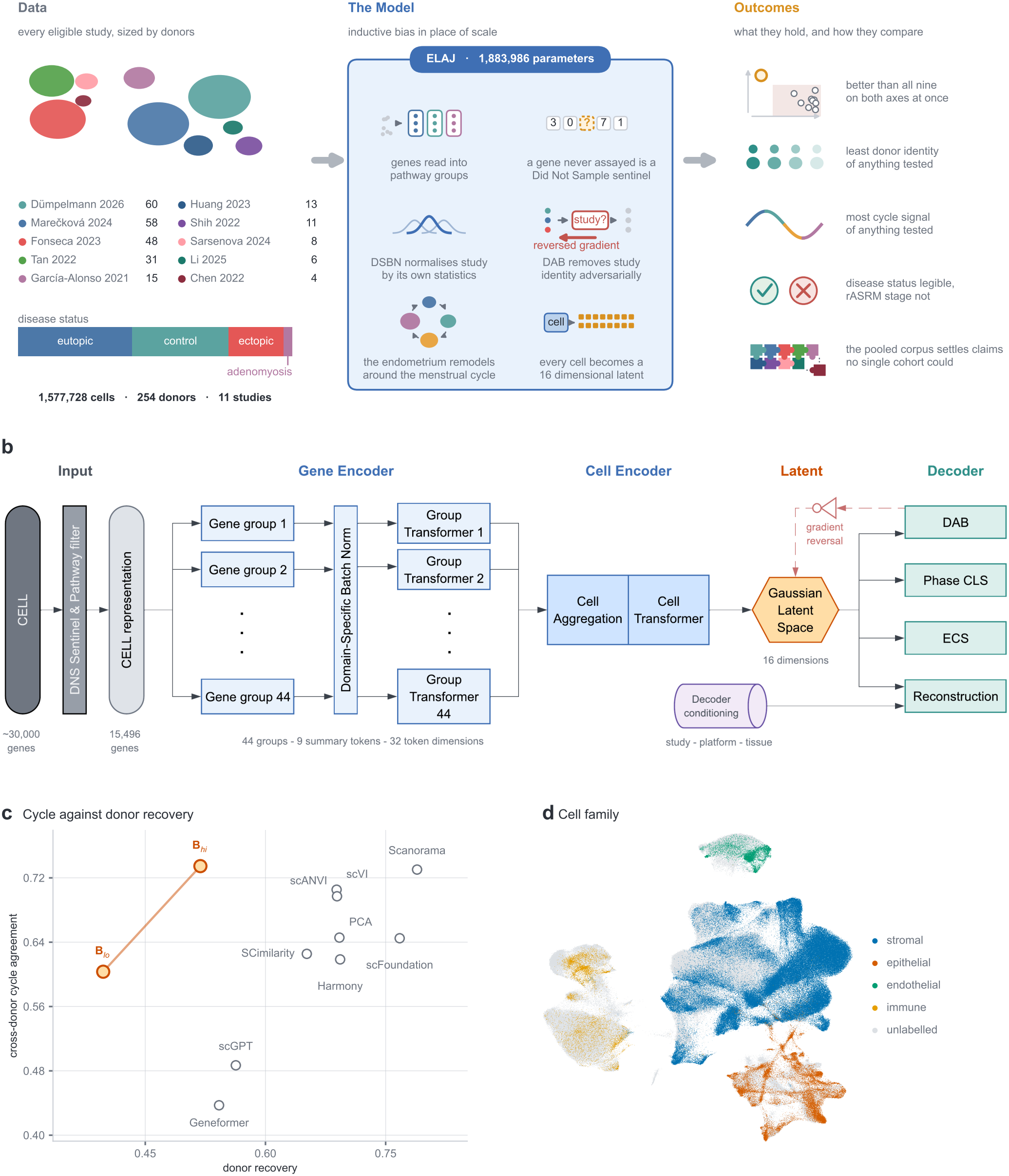
ELAJ as a model, and the main findings. ELAJ pools eleven endometrial single-cell studies into one sixteen-dimensional latent that keeps more cycle biology and less donor identity than nine alternatives. a, Overview. Data: every eligible public study, drawn by its donor count (254 donors, 1,577,728 cells), with the corpus split by disease status. Model: the inductive biases that replace pretraining scale. Outcomes: what the trained latent holds and how it compares. b, Architecture. A cell enters as the genes shared across the corpus, reduced to the 15,496 that map to one of 44 pathway groups; a gene a study never assayed is carried by a did-not-sample (DNS) sentinel, not a zero. Each group is normalised per study (domain-specific batch normalisation, DSBN) and summarised by its own transformer into nine tokens of 32 dimensions; a cell transformer compresses the 396 tokens to sixteen Gaussian dimensions. Four heads read the latent: domain-adversarial study removal (DAB), whose gradient is reversed on its way to the encoder; reconstruction, conditioned on study, platform and site, which never reach the encoder; elastic cell similarity (ECS); and a menstrual-phase classifier (Phase CLS). Disease status is given to no part of the model. c, Cross-donor agreement on menstrual phase against donor recovery, both on the same held-out donors, for the two reported ELAJ configurations (B_hi_, B_lo_, joined) and nine alternatives: five integration and dimension-reduction methods and four pretrained foundation models. Up and to the left is better. d, The B_hi_ latent, 400,000 of all cells drawn at random, by cell family; cells without a family label are grey. Uniform manifold approximation and projection (UMAP)^52^.

## Results

The results of this study are divided across 3 main categories. The first is about how ELAJ performs against foundation models and other baselines. These represent a numerical evaluation of the model, describe the frontier, and outline model performance against benchmarks. The second category of results is understanding what ELAJ itself is doing. This covers analysis of the ELAJ latent space, ablation studies, and other ways of understanding the model itself. The third category of results is the discoveries made and claims validated by ELAJ. Here we test claims made by component datasets.

### Batch effects and biology have a measurable trade-off

In this corpus, each donor is sampled only once, which creates a structural confound between batch effects and biological signal that cannot be disentangled. Two training-time coefficients, the adversarial weight and the KL term, let ELAJ optimise both confounding variables together, creating a Pareto front we call the ELAJ frontier. Table 1 compares ELAJ against nine other models and we find that ELAJ is simultaneously better on preserving biological signal and removing donor identity.

**Table 1.**
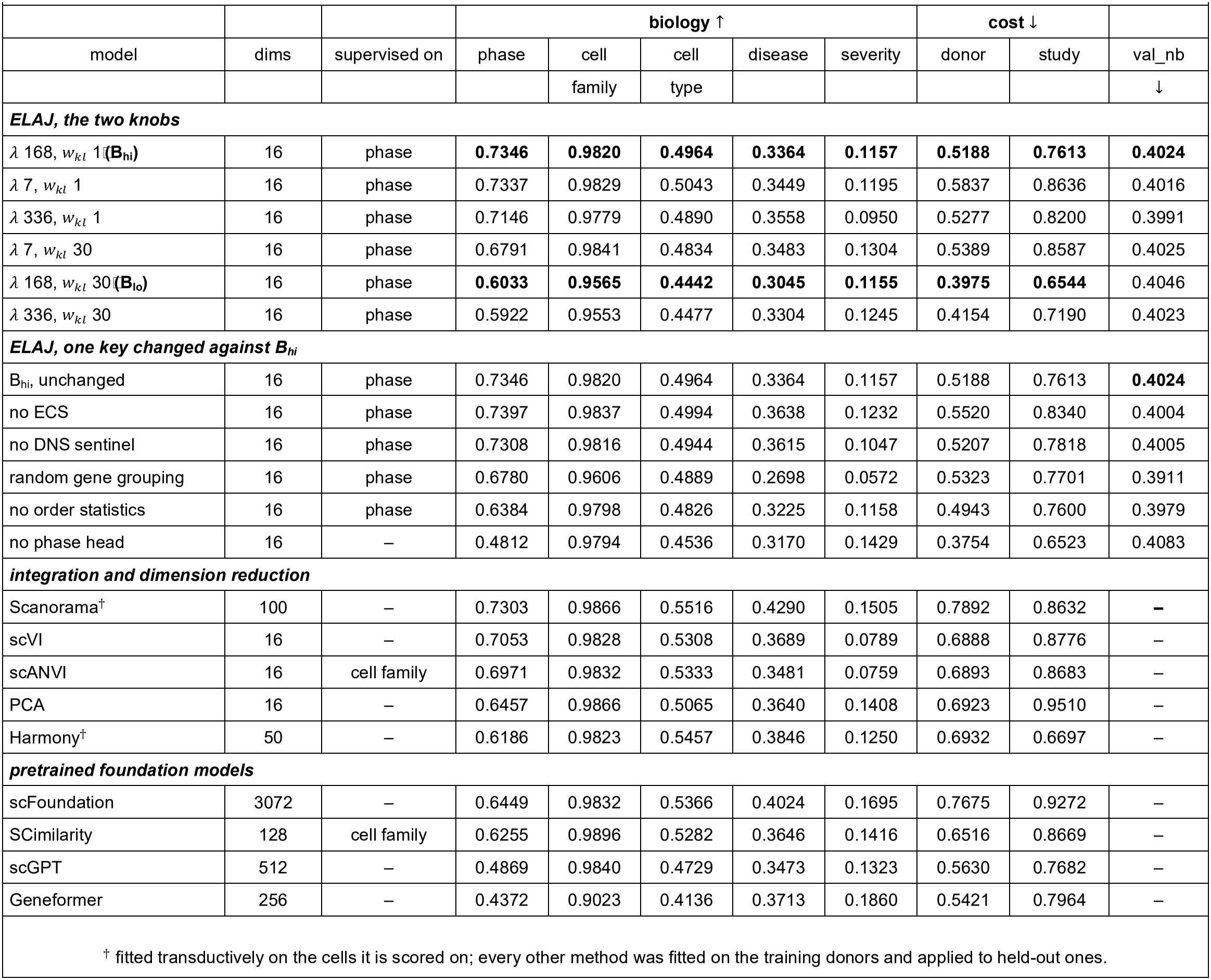
Every representation on every axis. Cross-donor agreement, reported as excess over chance, for menstrual phase, cell family and merged severity; k-nearest-neighbour agreement for the forty-five-way cell type and for donor identity; pooled control-against-eutopic agreement for disease; and kNN study purity for study separation, rescaled so that 0 is perfectly mixed and 1 fully separated. ↑ marks an axis where more is better and ↓ one where less is. Held-out split throughout. val_nb is held-out negative-binomial reconstruction loss per cell at the selected checkpoint, which only the ELAJ arms have. Rows are ordered within each block by cross-donor menstrual phase, except the ablations, where the base arm leads because the rest are single-key changes against it. λ is the adversarial weight and w_kl_ the information cost. Every value is on the same held-out donors.

|  |  |  | **biology** ↑ |  |  |  |  | **cost** ↓ |  |  |
| model | dims | supervised on | phase | cell | cell | disease | severity | donor | study | val_nb |
|  |  |  |  | family | type |  |  |  |  | ↓ |
|---|---|---|---|---|---|---|---|---|---|---|
| ***ELAJ, the two knobs*** |  |  |  |  |  |  |  |  |  |  |
| *λ* 168, *w<sub>kl</sub>* 1 **(B<sub>hi</sub>)** | 16 | phase | **0.7346** | **0.9820** | **0.4964** | **0.3364** | **0.1157** | **0.5188** | **0.7613** | **0.4024** |
| *λ* 7, *w<sub>kl</sub>* 1 | 16 | phase | 0.7337 | 0.9829 | 0.5043 | 0.3449 | 0.1195 | 0.5837 | 0.8636 | 0.4016 |
| *λ* 336, *w<sub>kl</sub>* 1 | 16 | phase | 0.7146 | 0.9779 | 0.4890 | 0.3558 | 0.0950 | 0.5277 | 0.8200 | 0.3991 |
| *λ* 7, *w<sub>kl</sub>* 30 | 16 | phase | 0.6791 | 0.9841 | 0.4834 | 0.3483 | 0.1304 | 0.5389 | 0.8587 | 0.4025 |
| *λ* 168, *w<sub>kl</sub>* 30 **(B<sub>lo</sub>)** | 16 | phase | **0.6033** | **0.9565** | **0.4442** | **0.3045** | **0.1155** | **0.3975** | **0.6544** | 0.4046 |
| *λ* 336, *w<sub>kl</sub>* 30 | 16 | phase | 0.5922 | 0.9553 | 0.4477 | 0.3304 | 0.1245 | 0.4154 | 0.7190 | 0.4023 |
| ***ELAJ, one key changed against B<sub>hi</sub>*** |  |  |  |  |  |  |  |  |  |  |
| B<sub>hi</sub>, unchanged | 16 | phase | 0.7346 | 0.9820 | 0.4964 | 0.3364 | 0.1157 | 0.5188 | 0.7613 | **0.4024** |
| no ECS | 16 | phase | 0.7397 | 0.9837 | 0.4994 | 0.3638 | 0.1232 | 0.5520 | 0.8340 | 0.4004 |
| no DNS sentinel | 16 | phase | 0.7308 | 0.9816 | 0.4944 | 0.3615 | 0.1047 | 0.5207 | 0.7818 | 0.4005 |
| random gene grouping | 16 | phase | 0.6780 | 0.9606 | 0.4889 | 0.2698 | 0.0572 | 0.5323 | 0.7701 | 0.3911 |
| no order statistics | 16 | phase | 0.6384 | 0.9798 | 0.4826 | 0.3225 | 0.1158 | 0.4943 | 0.7600 | 0.3979 |
| no phase head | 16 | – | 0.4812 | 0.9794 | 0.4536 | 0.3170 | 0.1429 | 0.3754 | 0.6523 | 0.4083 |
| ***integration and dimension reduction*** |  |  |  |  |  |  |  |  |  |  |
| Scanorama<sup>†</sup> | 100 | – | 0.7303 | 0.9866 | 0.5516 | 0.4290 | 0.1505 | 0.7892 | 0.8632 | **–** |
| scVI | 16 | – | 0.7053 | 0.9828 | 0.5308 | 0.3689 | 0.0789 | 0.6888 | 0.8776 | – |
| scANVI | 16 | cell family | 0.6971 | 0.9832 | 0.5333 | 0.3481 | 0.0759 | 0.6893 | 0.8683 | – |
| PCA | 16 | – | 0.6457 | 0.9866 | 0.5065 | 0.3640 | 0.1408 | 0.6923 | 0.9510 | – |
| Harmony<sup>†</sup> | 50 | – | 0.6186 | 0.9823 | 0.5457 | 0.3846 | 0.1250 | 0.6932 | 0.6697 | – |
| ***pretrained foundation models*** |  |  |  |  |  |  |  |  |  |  |
| scFoundation | 3072 | – | 0.6449 | 0.9832 | 0.5366 | 0.4024 | 0.1695 | 0.7675 | 0.9272 | – |
| SCimilarity | 128 | cell family | 0.6255 | 0.9896 | 0.5282 | 0.3646 | 0.1416 | 0.6516 | 0.8669 | – |
| scGPT | 512 | – | 0.4869 | 0.9840 | 0.4729 | 0.3473 | 0.1323 | 0.5630 | 0.7682 | – |
| Geneformer | 256 | – | 0.4372 | 0.9023 | 0.4136 | 0.3713 | 0.1860 | 0.5421 | 0.7964 | – |

<sup>†</sup> fitted transductively on the cells it is scored on; every other method was fitted on the training donors and applied to held-out ones.

Donor recovery and cycle agreement degraded together across the six arms, spanning 0.3975 to 0.5837 and 0.5922 to 0.7346 respectively (Supplementary Note 1, Supplementary Tables 1–3 and Supplementary Figs. 1–8). The exchange rate between them was not constant. Raising the adversarial weight from 7 to 168 bought a substantial reduction in donor recovery, 0.5837 to 0.5188, and in study separation, 0.8636 to 0.7613, at no measurable cost in cycle agreement (Fig. 2a). Raising it to 336 was wasteful and worsened both. The information cost acts differently: at every adversarial weight, raising it from 1 to 30 lowered study separation and cycle agreement together, from 0.7613 to 0.6544 and from 0.7346 to 0.6033 at a weight of 168, moving a model along the trade-off rather than beyond it (Fig. 2b). Adversarial pressure is therefore cheap until it saturates, and the two reported arms bracket the point at which it does (Fig. 3).

**Figure 2.**
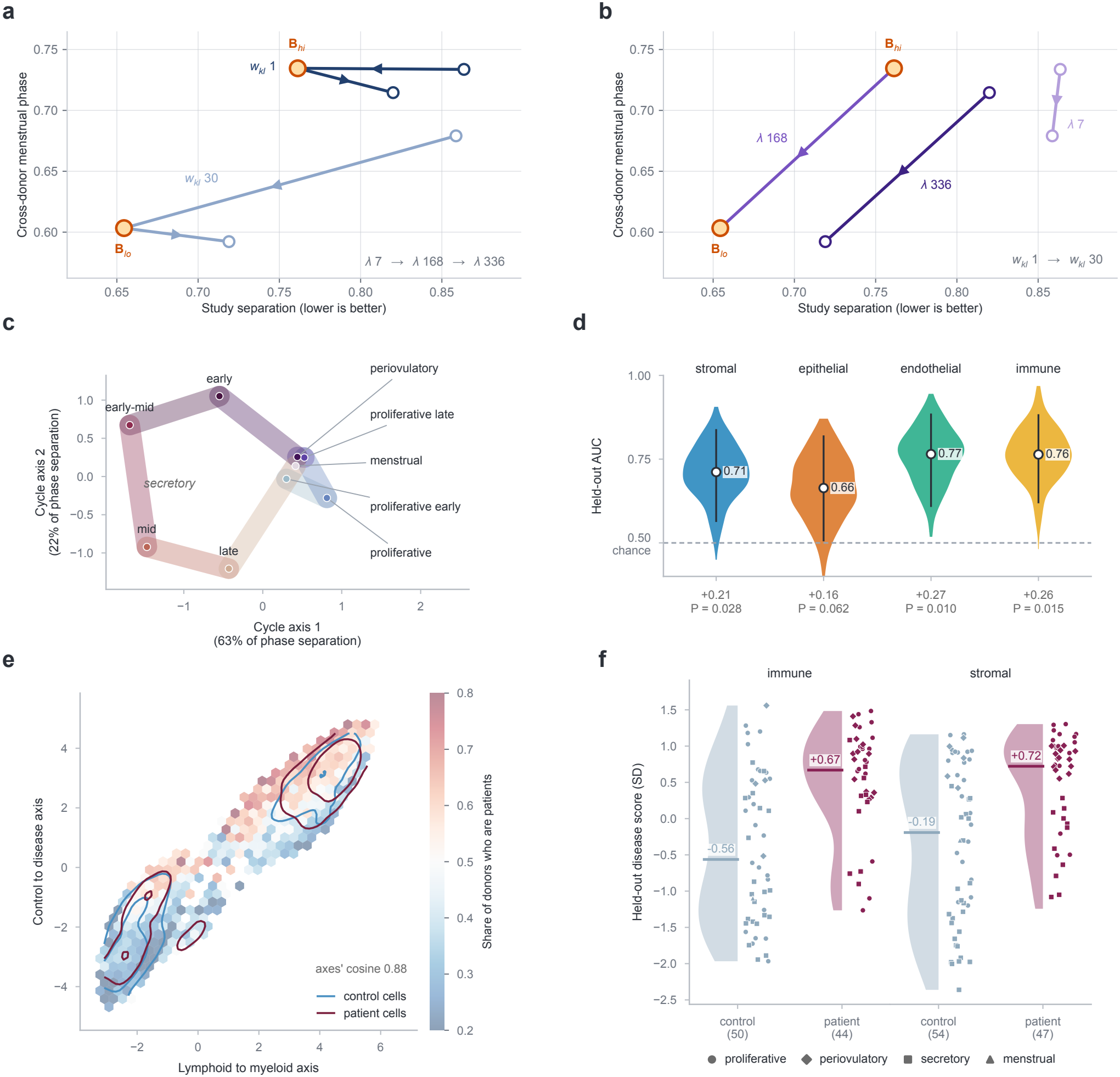
How the two knobs move the frontier. Two coefficients set the trade-off, the latent closes the cycle, and per-donor disease axes follow composition and the cycle. a, b, Six ELAJ configurations, adversarial weight λ (7, 168, 336) crossed with information cost w_kl_ (1, 30), by study separation (lower is better) and cross-donor phase agreement. Lines join equal w_kl_ in a, arrows in order of rising λ, and equal λ in b. From λ 7 to 168 study separation falls from 0.86 to 0.76 at unchanged phase agreement (0.73); raising w_kl_ moves every configuration along the trade-off. c, Centroids of the nine harmonised phases on the first two linear discriminants of phase (63% and 22% of the separation), joined in biological order by a band coloured by stage: they advance round a closed loop (mean resultant length 0.80, permutation P = 0.0018). d, Disease status read from held-out donors per cell family, as the area under the receiver operating characteristic curve (AUC) over 400 70/30 donor splits: violin, the splits; dot, median; line, 5th to 95th percentile; beneath, the median’s excess over chance (dashed) and permutation P. Stromal 101 donors, epithelial 98, endothelial 85, immune 94. e, The 29,355 immune cells two studies label lymphoid or myeloid, on the lymphoid-to-myeloid axis and the immune disease axis (cosine 0.88). Hexagons, share of donors who are patients, each counted once, blank below eight donors; blue and dark red lines, the densest 20% and 5% of control and patient cells. f, Each donor’s held-out position on the immune and stromal disease axes; shape, phase at biopsy; line and number, median; donors in brackets. Secretory-phase donors sit at the control end whatever their status. No step in d–f uses study, and disease status was never given to the model.

**Figure 3.**
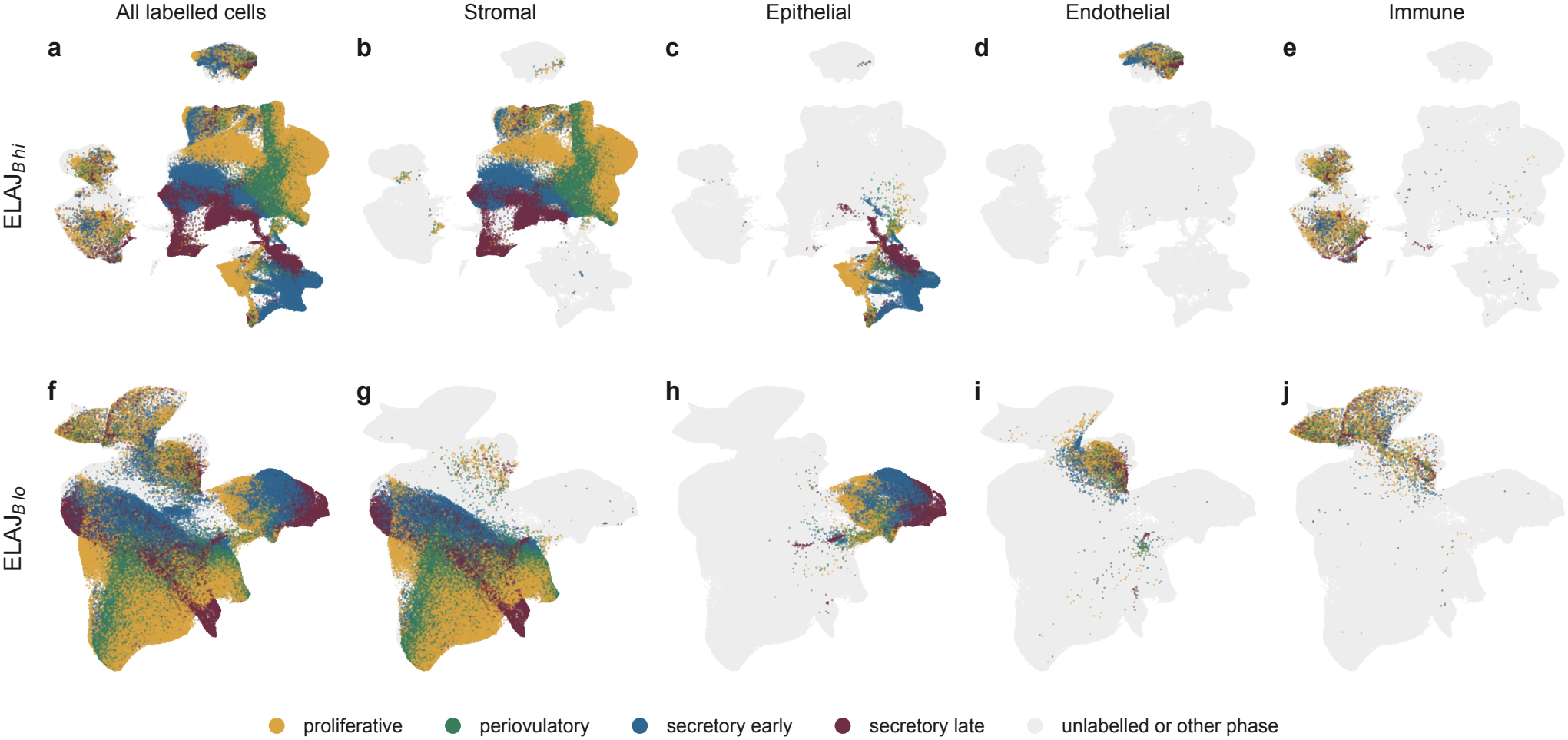
Both latents, by cell family and cycle phase. ELAJ models by cell family and cycle phase. Every panel is a UMAP of the same sixteen-dimensional latent, showing 400,000 cells drawn at random to limit overplotting. The top row (**a**–**e**) represents ELAJ_B hi_ while the bottom row (**f**–**j**) represents ELAJ_B lo_. The two arms differ only in their adversarial and KL weights. Columns represent cell family: all labelled cells (**a**, **f**), stromal (**b**, **g**), epithelial (**c**, **h**), endothelial (**d**, **i**) and immune (**e**, **j**). Colour is harmonised menstrual phase in four groups; cells with no phase label, and cells of another family in that column, are drawn in grey. Menstruation is excluded here as it carries fewer than 4,199 cells and is a distinct physiological state rather than a point on the proliferative-to-secretory axis. The contrast between the rows is the frontier of Figure 2 made visible. ELAJ_B hi_ holds the phases as contiguous territories; ELAJ_B lo_, which removes study signal substantially better, smears them. Nothing separates the two arms but the weight on each objective. The contrast between the columns is the cell-type split of the cycle. Cycle structure is sharp in stromal cells, present in epithelial, and close to absent in endothelial and immune, which is the order in which those compartments remodel across the cycle. The phase head is a single linear map over the whole latent and was never given cell family, so a split of the cycle by cell type is not something the supervision could have produced.

No competing representation reached that frontier. Scored on the identical corpus, ELAJ_BÖhi_ was better than all nine on both axes at once, with donor recovery 0.5188 against 0.5421 to 0.7892 and cycle agreement 0.7346 against 0.4372 to 0.7303 (Fig. 1c and Table 1, Supplementary Note 2, Supplementary Tables 4–6 and Supplementary Figs. 9–11). Four of the nine were pretrained foundation models, the largest carrying 100 million parameters and 50 million pretraining cells^24^ against ELAJ’s 1,883,986 parameters and zero pretraining. Pretraining scale conferred no advantage on this corpus.

### Biology is an emergent property of training

ELAJ sees only gene expression, read in forty-four Reactome and GO pathway groups, with study, tissue and platform supplied to the decoder as covariates (Fig. 4a,b). Its primary objective is reconstruction but it is semi-supervised on menstrual phase (Fig. 4c). Cell type, disease status, surgical stage, severity and grade are withheld entirely (Methods, *Composite objective*). Emergence of any of those is therefore a result of training and each is tested on the trained model across all 1,577,728 cells, discarding same-donor neighbours so that no label can be recovered trivially (Methods, *Cross-donor agreement*).

**Figure 4.**
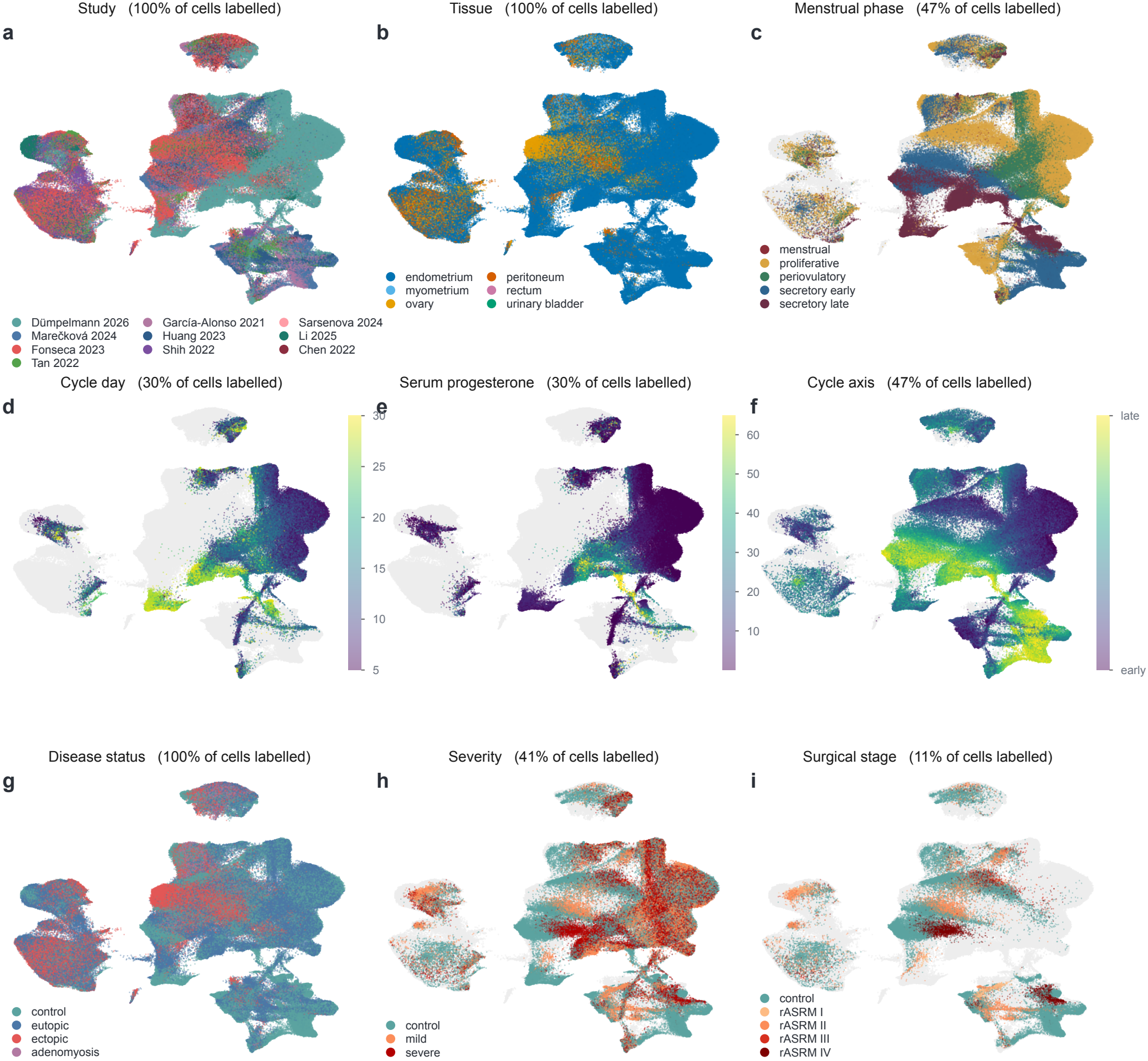
What endometriosis looks like, in nine UMAPs. Endometriosis viewed through ELAJ. All panels show the UMAP of ELAJ_B hi_’s sixteen-dimensional latent, 400,000 cells drawn at random, recoloured by one variable each: study (**a**), anatomical site (**b**), harmonised menstrual phase (**c**), cycle day (**d**), serum progesterone (**e**), position on the cycle axis (**f**), disease status (**g**), merged severity (**h**) and surgical stage (**i**). Each title gives the share of cells carrying that label, and cells without it are drawn in grey. The cycle axis in **f** is a single linear direction in the latent, fitted to the phase labels of two cohorts and never to duempelmann_2026, the only cohort recording cycle day and progesterone; it is drawn on phase-labelled cells and runs from early to late in the cycle. Severity in **h** merges the two cohorts’ vocabularies onto one three-level scale; rASRM I–II are mild, rASRM III–IV are severe. Of the nine variables only menstrual phase was supplied to the model, through one supervised head. Cycle day (**d**), serum progesterone (**e**) and the cycle axis (**f**) trace one gradient, the cycle as a continuum, held along a direction that orders a cohort it was never fitted on. Merged severity (**h**) and surgical stage (**i**) organise nothing, as in all ten representations tested. Study (**a**) and site (**b**), both decoder covariates, retain visible structure.

Supervision accounts for a minority of the cycle signal. Removing the phase head and retraining left cross-donor cycle agreement at 0.4812 against 0.7346, so 65.5% of the chance-corrected signal survived the loss of the only biological label the model was given (Table 1). What remains can be attributed to reconstruction through pathway groups instead of the classifier.

The cycle’s cellular structure was not supplied. Displacement from proliferative to secretory phase, scaled by each compartment’s own spread, reached 1.0677 in stromal cells and 0.9824 in epithelial cells, against 0.3918 in endothelial and 0.3409 in immune cells. The phase head is a single linear map over the whole latent and received no cell-type information, so that threefold ordering is an emergent property. It is also the correct ordering, since the endometrial cycle acts principally on the stromal and epithelial compartments. Fitting each compartment its own cycle direction separated them further: the epithelial, endothelial and immune directions agreed with one another and with the pooled direction, at cosines of 0.6922 to 0.9095, while the stromal direction agreed with none of them, at 0.2825 to 0.4692. Stromal cells, the compartment that decidualises, run on a cycle of their own (Fig. 3).

The cycle is held as one continuous axis rather than as nine categories. A single linear discriminant fitted to the phase labels of marecko_2024 and garcia_alonso_2021 alone accounted for 0.6319 of all phase separation in the latent, more than twice the next direction. Projected onto it, the 60 donors of duempelmann_2026, a cohort absent from that fit, ordered by the cycle day recorded at sampling at a rank correlation of 0.7565 and by serum progesterone at 0.8435 (Fig. 4d–f). Neither quantity was supplied to the model. Within the eighteen donors sharing the periovulatory label the axis still ordered their cycle days, at 0.6421 and *P* = 0.0041, so its resolution is finer than the label the model was supervised on. Across the first two cycle axes the nine phase centroids advanced round a closed loop in biological order, *P* = 0.0018 against a permutation null, with the secretory half occupying 220 degrees of arc and the proliferative half 44 (Fig. 2c). The endometrium changes more per day after ovulation than before it, and the latent is shaped accordingly.

Labels withheld from training entirely were recoverable on the frozen model. Cell family reached 0.9807 across 630,689 annotated cells (Fig. 1d) and surgical stage 0.3320, both at *P* = 0.005 against their own permutation nulls, and merged severity 0.1286 at *P* = 0.025. Surgical grade did not, at 0.0263 and *P* = 0.408. That these labels are legible at all is what makes the disease analyses below interpretable.

Two controls bound the alternative explanations. Under a best-of-sixteen linear criterion the strongest technical correlations, mitochondrial fraction at 0.3396 and genes detected at 0.3366, remained below serum progesterone at 0.4725 and epithelial pseudotime at 0.5801, neither of which the model received. Replacing the forty-four Reactome and GO groups with random groups of identical size then degraded every biological axis: cell family by 2.2%, menstrual phase by 7.7% and disease by 19.8%. Biological structure in the input is therefore a cause of the biology in the latent rather than an interpretation placed on it.

### Endometriosis severity is not biologically rooted

Severity in endometriosis is assigned through surgery rather than measured. The revised American Society for Reproductive Medicine (rASRM) system scores lesion count, depth and adhesion into stages I to IV; duempelmann_2026 grades its patients mild or severe and marecko_2024 records rASRM stage (Supplementary Note 3). Neither was given to the model.

Disease status is legible and severity is not (Fig. 4g–i). Cross-donor agreement separating control from eutopic endometrium reached 0.3364 at *P* = 0.005. Restricted to patients, mild against severe reached 0.0744 and failed its permutation null at *P* = 0.129 over 57 donors; surgical grade failed at 0.0263 and *P* = 0.408 over 60, and was negative in all six frontier arms. The only contrasts that cleared their nulls were those containing controls: merged severity at 0.1286 and rASRM stage at 0.3320, the latter with 36 of its 58 donors at stage 0. Nor is the failure peculiar to ELAJ. Scored on the same held-out donors, severity among patients was negative in all ten representations, between –0.0090 and –0.1592, and not one cleared its permutation null (*P* of 0.627 or more). Restoring the controls turns every one of the ten positive.

Cell composition does not track severity either. Across fifty-one patients the share of each family was unchanged between low and high severity, at *P* = 0.2092 for immune cells, 0.1624 endothelial, 0.9696 stromal and 0.9130 epithelial (Supplementary Table 12). The two readouts are independent, one a geometry in the latent and the other a count over transferred labels, and both fail on the same contrast. The latent separates people who have endometriosis from people who do not, but does not separate stages of endometriosis.

### Per-donor disease axes trace to composition, the cycle and the sample

Two of the eleven studies brought cell annotations; the remaining 937,122 cells were assigned a family by nearest-neighbour vote in the latent. That transfer recovers held-out annotations across studies at 0.9596 and 0.9640 balanced accuracy, against majority baselines of 0.8805 and 0.5252 (Methods, *Label transfer*). Those two annotations agree. Across the 13,034 genes both panels measure, a one-vs-rest signature per family shares 76 of its top hundred genes in stromal cells, 69 epithelial, 69 endothelial and 61 immune, at rank correlations of 0.8256 to 0.7129. Twenty within-study label shuffles never share more than three. Restricting to jointly measured genes keeps a gene absent from one panel from reading as a non-marker. marecko_2024 reports that prior atlases lack reproducible marker signatures^8^; read on one gene space, theirs reproduce. Neither the model nor the transfer received disease status. What follows tests claims each source study made from tens of donors against the pooled 194.

Cell composition does not distinguish case from control. Across those 194 donors the share of every family was unchanged between control and eutopic endometrium, at *P* = 0.6186 for immune cells, 0.7360 stromal, 0.9016 epithelial and 0.2358 endothelial, with study fitted as a covariate. duempelmann_2026 reports the same from 60 donors, where one cell type of 57 shifted. Endometriosis is not a change in which families of cells are present. Donors differ from one another far more than patients differ from controls: the spread of each family’s share across donors is 4.1 to 9.5 times the patient-control difference in its median (Supplementary Note 3, Supplementary Tables 7–19 and Supplementary Figs. 12–16).

Per donor, each family’s latent carries a direction that separates patients from controls, and each traces to a source other than disease (Fig. 2d). Fitted on 70% of donors and scored on the rest, with no study step, the control-minus-patient direction separated held-out donors at an AUC of 0.7631 in immune cells (*P* = 0.015, 94 donors), 0.7582 in endothelial cells and 0.7100 in stromal cells. Patients’ samples carry more stromal RNA in every non-stromal family, 2.07-fold in immune, 1.92 in epithelial and 1.71 in endothelial cells, so the sample differs rather than one cell type. Removing each cell’s stromal-RNA score leaves the immune direction at 0.7385 and the endothelial one at 0.5944. What remains in immune cells is the balance of myeloid against lymphoid cells, which a donor’s position tracks at a rank correlation of 0.96, and in stromal cells it is sequencing depth, at 0.69. In the immune latent the disease direction and the direction from lymphoid to myeloid cells nearly coincide, at a cosine of 0.88, so immune cells lie along one diagonal with patients’ donors concentrated at its myeloid end (Fig. 2e). Both directions also follow menstrual phase, across which patients and controls were not sampled evenly: donors biopsied in the secretory phase sit at the control end whatever their status (Fig. 2f). With phase removed they reach 0.6797 and 0.6778, at *P* = 0.080 and 0.070.

Decoded with each cell’s own covariates, the immune direction names macrophage transcripts towards patients and T and NK cell transcripts towards controls (Supplementary Note 3, 9). In the measured counts of the two annotated cohorts, 14 of its 15 leading genes are higher in patients (sign test *P* = 0.0005, 94 donors). In the held-out studies with both patients and controls, 5 of 15 are, over 25 donors. From this test alone we cannot tell whether the pattern is specific to those two cohorts or whether 25 donors is too few to see it.

### Ablation studies

Five single-key changes were made against ELAJ_BÖhi_, each retrained from scratch and scored under one protocol (Table 1, Supplementary Note 4, Supplementary Tables 20–22 and Supplementary Figs. 17–25). They are ordered here by how far the change moves the model away from a conventional CVAE.

Reassigning every gene to a random group, with group sizes, parameter count and gene space preserved exactly, produced the best held-out reconstruction in the project, 0.3911 against 0.4024. Every biological reading fell with it, merged severity by 50.6%. The decoder had found a cheaper route: its reliance on the latent relative to the covariates it is handed fell from 7.46 to 2.43, so it reconstructed by reading provenance rather than cells. A random partition of the same shape fits the corpus better and holds less of what is in it.

The phase head’s contribution is not phase. Read at every epoch on the validation split, the head-free arm’s cycle agreement climbed from 0.4977 to 0.7488, while its held-out reconstruction was lowest at the first epoch and rose at every epoch after, so checkpoint selection returned that arm before the structure had arrived. Training loss stayed within 0.0009 of ELAJ_BÖhi_ throughout, so the head costs nothing in fit. At the selected checkpoints the head-free arm recovered donors 0.1203 less well and separated studies 0.1021 less, gaps that close to 0.0327 and 0.0010 by the last epoch both arms ran. The head acts as a regulariser on the whole latent rather than as a route by which one label re-enters it.

Two components are nearly invisible in the metrics and plain in the latent. Disabling the elastic cell similarity head moved every biological axis by under 1% except disease status, which rose 8.1%, while donor recovery worsened 6.4% and study separation 9.5%; the embedding shows why, with large single-study territories appearing that ELAJ_B□i_ does not have (Supplementary Fig 23). Replacing the DNS sentinel with zeros for genes a study never assayed worsened study separation by 2.7% and moved everything else by under 1%, and there too the reorganisation is visible rather than measurable ( Supplementary Fig 24). Absence of measurement is not a measured absence.

Taking the eight order statistics out of each group’s readout, which cuts what a group hands forward from 288 numbers to 32, cost menstrual phase 13.1% and cell type 2.8% against under 0.3% on cell family. What a weighted average discards is the shape of a group’s distribution, and on this corpus that shape is a cycle mechanism rather than a general one. Across all six configurations cross-donor agreement on cell family, menstrual phase and disease status cleared the permutation floor at *p* = 0.005; merged severity cleared its null in none of them, *p* = 0.149 to 0.468, and endometriosis grade was negative in all six.

## Discussion

ELAJ is a transformer-CVAE based disease atlas for endometriosis spanning eleven scRNA studies, 1,577,728 cells and 254 donors. Every donor was biopsied once, which created a confound between biology and batch effects^30^. In ELAJ’s sixteen-dimensional latent space, donor identity is suppressed while cell identity and the menstrual cycle remain recoverable. Cell identity separates without ever having been supervised, and the cycle resolves within cell types known to interact with the menstrual cycle.

ELAJ carries 1,883,986 parameters against scFoundation’s 100 million, pretrained on over 50 million profiles^24^. Four pretrained models conferred no advantage on this corpus over ELAJ ^22,23,25,26^. scGPT’s own authors note that its pretraining does not itself mitigate batch effects^22^. ELAJ’s size is what made the trade-off measurable: eleven configurations were trained and scored on identical cells, where a zero-shot representation from fixed pretrained weights yields a single point.

The ELAJ frontier is defined on menstrual phase against donor or study identity. Both are measured across donors: a cell’s neighbours drawn from other donors are asked to carry its label, and same-donor pairs are discarded before scoring. Neither axis can therefore be won by placing each person in their own territory^33^. The frontier itself is shaped by adversarial weight and information cost. While adversarial weight improves the achievable trade-off up to a critical value and gives worse results past it, the information cost slides the model along the trade-off. Integration methods that expose one correction strength therefore report a position on this trade-off rather than an optimum^18–21^. None of the nine competing representations reached ELAJ’s cross-donor cycle agreement at a lower donor recovery. Cell identity was recovered by every one of them (Table 1), so the cycle and donor identity are the axes on which these representations differ^17^.

Cell composition does not differ between control and eutopic endometrium, confirming at 194 donors a claim made in 60^13^. The claim that endometriosis abolishes cyclical variation in immune composition failed at 112 and 101 donors against the 13 that produced it^15^. The claim that prior endometrial atlases lack reproducible marker gene signatures does not survive either: read on a common gene space, the two cohorts here that annotated their own cells share up to 76 of each family’s top hundred genes, where a label shuffle never shares more than three^8^. Read per donor, the disease axes in the latent trace to the balance of myeloid and lymphoid cells, the menstrual cycle and the sample itself. The immune axis holds in the measured counts of the two cohorts that annotated their cells. It does not replicate in two further studies, and at 25 donors we cannot tell whether the pattern is specific to the first two cohorts or too weak to see. Eleven studies had converged on overlapping findings with no means of confirming one another, because no two share donors or a cell vocabulary^8^. Confirmation, contradiction, and external replication are three functions a disease atlas is best suited to perform.

Whether a person has endometriosis was recoverable from endometrium inside the uterus. Severity, a grouping derived from rASRM staging, was legible only when controls were included. A headcount of cell families did not separate severity either. Only the separation of control from disease passed its permutation null, indicating that rASRM staging is not recoverable from single-cell expression.

The main architectural bet made by ELAJ is the replacement of scale with inductive bias. Ablation of pathway groups showed the biological axis degrading, while menstrual-phase head supervision proved to be a regulariser over the whole latent. Without the elastic cell similarity head, large single-study territories appear that ELAJ_BÖhi_ does not have. Replacing the dataset-native sentinel with zeros reorganises the latent the same visible way. Removing the pooled order statistics, which cuts what each group hands forward from 288 numbers to 32, cost the menstrual cycle heavily and cell identity almost nothing. A weighted average discards the shape of a group’s distribution, and on this corpus that shape is what the cycle is carried in.

Epithelial pseudotime and serum progesterone, neither of which the model was given, were recovered more strongly than mitochondrial fraction, library size or doublet score. The sixteen dimensions are therefore organised by biology rather than by assay variation. What the cycle axis recovers is menstrual physiology and not a re-expression of the label it was trained on: an axis fitted on two cohorts ordered a third by clinical cycle day and by circulating progesterone, resolved cycle day inside a single phase label, and closed into a loop whose secretory half occupies five times the arc of its proliferative half. A model told only which of nine phases a cell came from reconstructed the shape of the cycle those phases divide. Tissue of origin, the one label supplied through decoder conditioning, is largely absent from the latent, which is the conditioning working as designed. The latent keeps what was withheld and drops what was supplied. Cell-family labels transfer across studies accurately enough to annotate the cohorts that didn’t have them, which enabled the composition tests above.

Notably, the negative results reported here are bounded by donor count rather than by biology, since the width of a permutation null is set by the number of people contributing to it. Severity and surgical stage remain claims that a larger corpus could settle. Three further constraints on this corpus, overlapping donor identifiers across one study pair, a single cohort recording cycle day, and an unstratified permutation null, are detailed in Supplementary Note 5, Supplementary Tables 23–26 and Supplementary Figs. 26–31.

Transfer beyond endometriosis rests on two conditions rather than on the disease, scarce donors and severe batch structure. A less differentiated epithelium has been reported in lesions from deconvoluted bulk and from fourteen donors^3,12^, and the fifty-eight ectopic donors pooled here could test it directly if epithelial subtypes are resolved. Because ELAJ retrains in hours, each new cohort can extend this reference rather than wait on a pretraining run to be repeated. Whether the same inductive bias scales into a pretrained model is the question these results cannot answer, since bias and corpus size are independent levers. How the grouping is built is a third lever. Ours was cut computationally from Reactome and GO with no biologist choosing which genes belong together, so a curated partition carries more prior knowledge and could be tested against it directly. Learning the assignment instead trades that knowledge for flexibility, and assignment has a combinatorial number of settings, so we would expect it to cost data and stability both. On a corpus limited by donors, a fixed partition is the conservative choice.

ELAJ establishes a sixteen-dimensional reference for pooled endometrial single-cell data. It prices donor removal against biology, recovers cell identity and the cycle’s compartment structure without supervision, separates patients from controls through cross-donor agreement, and arbitrates published claims no single cohort could settle. The broader contribution is the corpus: eleven studies that could previously only be read one at a time.

## Methods

The methods section elaborates on the full ELAJ pipeline. Starting from the data and its representation, we deconstruct all major architectural choices made in the model, and finally close with optimisation and efficiency measures. The results, ablation studies, and discussions are separated as this section only details the hypotheses for the choices made and not the outcome of those choices.

### Data collection

The corpus used in this paper is a complete record of publicly available single-cell data for endometriosis. It combines eleven single-cell and single-nucleus studies, 1,577,728 cells and 254 donors. Six anatomical sites are represented: endometrium (1,185,099 cells), ovary (180,019), peritoneum (147,917), myometrium (49,152), urinary bladder (12,867) and rectum (2,674).

Five public archives were queried automatically: the Omics Discovery Index^34^, NCBI Gene Expression Omnibus^35^, BioStudies^36^ and ArrayExpress^37^, CZ CELLxGENE Discover^38^, and the Human Cell Atlas Data Portal^27^. The term endometriosis was matched against title, description and keyword fields over the fifteen years preceding the search. A sixth archive, CNGBdb^39^, was searched manually.

A candidate dataset had to satisfy three conditions to enter the corpus: the data had to be of or contain single-cell RNA sequencing information; the sample had to be biopsied human tissue; and the data had to be relevant to endometriosis. The last constraint was left understated to accommodate relevant studies that are not necessarily of endometriosis patients. These studies were either of adenomyosis or of a normal physiological state. Adenomyosis was added because it is pathophysiologically related to endometriosis. Physiologically stable tissue was included to augment the control samples from other studies.

The corpus was de-duplicated by donor by referencing the paper published for each dataset. Each donor was given a unique identifier. Tissue site was mapped to terms from Uberon, the integrative multi-species anatomy ontology^40^, and disease state to terms from the Mondo Disease Ontology^41^. Both are controlled vocabularies with one identifier per concept, so a site recorded as endometrium in one study and as uterine lining in another resolve to the same term. A cell’s origin is therefore recorded in a standard form that any other dataset can follow. No correction was applied to the expression values themselves.

Every study identifies the sample each cell came from, so every cell can be traced to a donor. The corpus was split into training, validation and test partitions targeting a 70/15/15 ratio, with every cell from a donor placed entirely in one partition. Cells from one donor share a genotype, a hormonal state, a handling protocol and in most cases a single biopsy, so a cell-level split would place near-duplicates on both sides and measure the model on cells it had effectively already seen. One study pair deposits the same fifteen people under two sets of identifiers, so the 269 identifiers in the corpus resolve to 254 people. The fifteen were merged before splitting, so each person sits in one partition.

### Gene vocabulary

The datasets in this corpus cover a heterogeneous set of genes as gene names are also not stable.

In an effort to standardise, every gene was resolved against the HGNC approved symbol set^42^, with anything unresolved dropped and recorded against its study of origin. An alias pointing to two different approved symbols is ambiguous, and resolving it would mean guessing; all such aliases were dropped, removing 1,452 mappings.

With the names settled, the set of genes the model reads still has to be chosen. The selection used here is derived from Reactome or Gene Ontology (GO) pathway groups^43,44^. A fixed vocabulary of 15,496 genes was taken as those annotated to at least one Reactome or GO pathway, on the reasoning that a gene worth modelling is one known to participate in a biological process. This has added benefits apparent in the encoder later. Restricted to this vocabulary, the proportion of genes a pair of studies holds in common rises from 64–96% to 87–98%.

### Gene tokens

A cell is passed to the model as a single datapoint: a sequence of tokens, one per gene in the fixed vocabulary.

Each token is the sum of two parts. The first is a learned identity embedding (*e_i_*). This is a vector unique to a gene fixed for all cells. The objective of this embedding is to encode which gene we are referring to. It is a *d*_token_ dimensional vector.

The second part encodes the magnitude of a gene’s expression in a cell (*c_i_*). Gene expression in the raw input data is a number representing the occurrence of a gene in a given cell. This one-dimensional value is first library-normalised to a target sum of 10^4^ and log-transformed. The transformed value still needs to be projected to *d*_token_ dimensions from one. To project it without collapsing all genes onto a single direction, we multiply the transformed value by a learnable square matrix of size *d*_token_ (*A*) which is shared across all genes. The resultant scaled matrix (*c_i_A*) is then multiplied by the gene identity vector to get a *d*_token_ dimensional vector for gene expression. A gene token is therefore computed as:

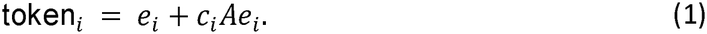

By using the gene identity vector in projecting gene expression values, equation (1) avoids a trivial low-dimensional projection. The directions of each gene expression value naturally differ because the gene identity embedding is unique per gene. A trivial projection would collapse a cell’s entire expression profile onto a single line. Conversely, a per-gene learned expression embedding would also allow unique gene directions but introduce roughly 500,000 parameters to the model. Through this method we get away with a single matrix of roughly 1,000 parameters and the identity and expression stay separable by construction.

### Unmeasured genes and the sentinel

Every entry in the corpus is marked as one of three things: a count, a measured zero, or not measured in this study. The third case is stored explicitly because zero is a value of expression and non-measured genes cannot be assumed to have a value. None of the models compared in this paper carries an input state for a gene that was not assayed. While it can be argued that most entires in the raw counts are zero and thus it would make little difference to the model, we found it important to specify unmeasured genes to the model as a Did Not Sample (DNS) sentinel.

DNS sentinel is a distinct and reserved learned vector in place of a value embedding. Crucially, it does not impact the identity embedding of a gene. Which means it doesn’t interfere with what a gene is, only how much it is measured. Unmeasured genes are also excluded from the reconstruction loss, since there is no observation to score a prediction against. This allows the model to develop a holistic and true understanding of a cell. More details about how much it affects the outcome are in the ablation studies section under results.

### Pathway gene grouping

Self-attention compares every token with every other token, so its cost grows with the square of the sequence length^45^. One token per gene over 15,496 genes is roughly 240 million pairs for a single cell. That is where the parameters and the compute of most single-cell transformers go, and it is why those models need to be trained on tens of millions of cells. This corpus has 1.58 million cells.

Previous models have either reduced the number of genes studied, compressed their input representation in a lossy manner, or just used a very large corpus. None of these are transferable to this model. Reducing the number of genes to the top two or three thousand most variable genes assumes that the genes that vary the most are the most relevant to the disease. We do not have any reason to believe this assumption holds for endometriosis. A lossy compression for input representation comes with similar assumptions.

Instead, we used the partitioning available through the Reactome and GO hierarchies and cut them into 44 groups. The hypothesis being that genes that work together biologically would have more interesting interactions and interactions between groups of genes would be more relevant than between individual genes belonging to different groups. Following this idea, attention is first run within each group and attention across groups is run afterwards. Consequently, attention work falls from 240 million pairs to 5.72 million, a reduction of 97.6%, and no data-losing assumptions have been made.

Gene membership was taken from the Reactome 2022 and GO Biological Process 2023 libraries, and each hierarchy from its own relation file, restricted to human pathways for Reactome. Both hierarchies were cut with the same procedure, which holds every group between 250 and 500 genes (Supplementary Note 6). Starting from the roots, any node with more than 500 genes was replaced by its children until no node exceeded that ceiling. Genes annotated to a replaced node but to none of its children were kept as a residual group of that node. Each gene was then assigned to the smallest node containing it, since both hierarchies allow a gene several parents, with ties broken by node identifier. Finally, groups below 250 genes were merged, smallest first, into the partner sharing their most specific common ancestor, preferring the smaller of two equally related partners. Each merged group is therefore one branch of the hierarchy and is named after that ancestor.

No merge was allowed to exceed 500 genes. The ceiling bounds the memory of attention, and because groups run in size buckets padded to their largest member (*Optimisation*), one oversized group is paid for by every group in its bucket. One group of 247 genes is left below the floor as a result.

Reactome was cut first, over all 30,962 genes of the corpus, and assigned 10,114 genes to 28 groups. It was given precedence because it is manually curated and organised by pathway, whereas GO is broader and structured as a graph rather than a tree. GO was then cut over the genes Reactome had not assigned, adding 5,382 genes in 16 groups. The resulting vocabulary has 15,496 genes in 44 groups of 247 to 493 genes, median 342, with every gene in exactly one group (Supplementary Data 5). The grouping was fixed before training and never adjusted.

Apart from parameter efficiency, gene grouping also increases the effective subspace in which gene identity lives. Each group is processed independently, and no cross-group gene interactions are attended to. The gene space is therefore block diagonal, one block per group, and the dimension actually available to represent a gene is the token width times the number of groups, 32 x 44 = 1,408, rather than the token width alone. For comparison, Gene2vec, which is the conventional off-the-shelf gene embedding, uses 512 dimensions. Effectively, a 32-dimensional token here is a slice of a gene space nearly three times wider than the standard one. The derivation is given in Supplementary Note 6, Supplementary Tables 27 and 28 and Supplementary Figs. 32 and 33.

The reason it is an effective space and the reason it is able to encode more information is the same: the block diagonal nature of the gene space matrix. Since a block diagonal matrix is a special case of a regular matrix, what each block contains is critical to expressing all genes. That is why the pathway grouping is relevant. Without that, we would be restricting the gene space to block diagonal and getting nothing in return. This is tested through an ablation study.

### Domain-Specific Batch Normalisation

A batch is drawn from one study by construction, and studies differ systematically in sequencing depth, chemistry and dissociation protocol. Those differences set the scale and spread of the token values before any biology does. Normalising with statistics pooled across the corpus would fold that variation into every token and hand the encoder a reliable study signature, in a model whose whole purpose is to not carry one.

ELAJ therefore applies domain-specific batch normalisation, inspired by scGPT^22^. One set of normalisation statistics and one affine transform are held per study, and each cell is normalised with the parameters belonging to the study it came from. The step sits on the group tokens, after grouping and before any attention, so every later stage reads values already placed on a common scale. Because the parameters are per-study, the shift and scale a study needs are absorbed here rather than being left for the latent to encode.

One detail differs from the original. scGPT holds a separate normalisation module per study and routes an entire batch through the one named by a single batch-level label, which is correct only while every cell in the batch comes from the same study. ELAJ instead keeps the per-study statistics and affine parameters in indexed tables and looks them up with the study identifier carried on each row, so a batch of mixed provenance is normalised correctly cell by cell. Batches here are still built from one study, for the reasons given above, but the normalisation no longer depends on that being true.

### Group encoders

Each group is read by its own transformer: two layers of multi-head self-attention, four heads, operating on that group’s input tokens at width 32. Within a group, attention models what any two genes are doing together in a cell. The summary of interactions inside each group is collected in a CLS token. What leaves the stage is essentially a summary of each group.

Notably, this is the first and most stark compression in the model. A cell enters as 15,496 gene tokens and 44 summary tokens are created. A 350-fold reduction. Additionally, a learned CLS token reads the group through a single query, and what it carries away is a weighted combination of what that one query attended to. Which is to say, it is a lossy form of compression. A weighted average discards the shape of a distribution. To recover more information, ELAJ concatenates eight order statistics computed over the group’s gene tokens to the learned token. The mean, the standard deviation, the minimum, the three quartiles, the maximum, and the mean of the top four are the statistics appended. Each statistic becomes its own summary token rather than being folded into one wide vector, so the next stage sees them separately.

A group therefore hands on nine summary tokens instead of one, and the hypothesis being made is explicit: a single learned query is a lossy readout of a group of genes, and that order statistics recover part of what the averaging throws away. Ablation C-4 removes the eight statistics and keeps the learned token alone, taking what each group contributes from 288 numbers back to 32.

Now, a cell enters as 15,496 gene tokens and leaves this stage as 396 summary tokens. A reduction of roughly 39-fold achieved without attending across the vocabulary and without dropping a gene.

### Cell aggregation

Up to this point the model has only looked at genes within different pathways independently. The second stage asks how the groups relate to one another.

The 396 group summaries are assembled into one sequence together with a learnable cell summary token appended. The second stage of the encoder is a transformer with two layers, four heads, and width 64. The learned cell summary token is the first representation of the complete cell inside the model.

The purpose of this stage is to allow the model to understand interaction between the individually studied gene groups. The hypothesis being that at this stage the model learns biologically relevant cellular information from an analysis of known pathway groups.

The lossy compression objection raised one level down applies here too. Consequently, the same remedy is applied again: order statistics are computed over the group-token positions and merged with the cell token. The merge projects back to width 64 rather than widening the output.

A cell therefore leaves the encoder as a single vector of width 64, narrowed from 15,496 gene tokens through 396 group summaries.

### Latent space

The latent is where the model’s most compressed understanding of a cell is calculated. Everything before it works to populate it, and everything after it exists to check that what was put there is worth having. ELAJ being a CVAE, its latent space is the main component of interpretation.

As with most CVAEs, ELAJ compresses information into a Gaussian subspace. In practice, it is sixteen Gaussian distributions: sixteen means and sixteen variances. Compared to baselines, a sixteen dimensional subspace is tiny. We arrived at this experimentally rather than theoretically. More details are given in the results section.

### Decoder conditioning

Being a CVAE, ELAJ passes metadata about a cell to the decoder. Only the deocder is conditioned in this model. Most importantly, the study a cell belongs to and the platform used for sequencing that cell, both of which help the model identify and isolate non-biological information, are passed as learned embeddings. Tissue is encoded into four levels: compartment, organ, tissue type, microsite. The combined metadata information is appended to the 64-dimensional projection of the 16-dimensional latent space to give a combined 112-dimensional vector per cell to the decoder.

This whole exercise is done to remove batch effects and non-biologically relevant information from the latent. The exception is tissue details. Tissue, referring to the site of biopsy, is provided to the decoder to remove the most obvious grouping of cells. Endometriosis is more than tissue identification. To uncover the biological signal beyond tissue, we remove the need to model tissue information.

Crucially, disease information is not given to the decoder. A decoder told which cells are diseased will not rely on the latent for the signal that separates a normal cell from a diseased one, which is counterproductive to understanding the through the latent space. Every disease result in this paper is therefore structure the model was never shown. However, one study is the sole source of both adenomyosis and myometrium in this corpus, so for those 49,606 cells the study embedding is also a disease indicator. Claims about adenomyosis are therefore selectively made.

### Reconstruction head

The decoder of ELAJ consists of 4 heads. The first, and the model’s primary objective, is reconstruction.

The reconstruction head turns the 112-dimensional context into one predicted expression level for every gene the cell’s study measures. Between 13,144 and 15,056 genes are predicted, depending on the study’s DNS count. An output layer holding one row of weights per gene would do this in 1,007,240 parameters, and would learn each gene’s response in isolation. ELAJ scores genes against the cell instead, in 122,825 parameters.

#### The design

Each gene is given a 64-dimensional query vector, derived from the 32-dimensional identity embedding the encoder uses as input. The projections are unique per pathway group, making the weight and bias an accumulation of common information among genes in each group. This is what allows two genes in different groups to have similar identity embeddings without being confused for one another.

The cell context is read into two things: a 64-dimensional vector that scores against the gene query, and a scalar that scales the resulting profile. A gene’s predicted log-expression is then given as:

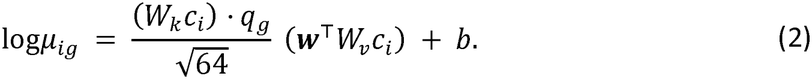

In equation (2), *q_g_* is gene *g*’s query, *c_i_* is cell *i*’s context, and *W_k_, W_v_, w*, and *b* are learned. (*w*^T^*W_v_c*_i_) is a scalar value. Since there is no per-gene value vector of the kind a regular attention layer would have, this is a bilinear scoring layer, closest in form to scGPT’sg

#### No per-gene baseline

Every term above is multiplied by something belonging to the cell, so no parameter gives a gene a constant expression level. Most count decoders end in a per-gene linear layer whose bias supplies exactly that, making the average expression profile free; here it has to be delivered through the latent or the covariates.

#### From scores to counts

Capture depth varies by an order of magnitude across this corpus. So instead of asking the model to recreate the exact counts, we pose a simpler problem: predict how much each gene contributes to the total count of the cell. The model gets library size, total count of genes in a cell, as input for this task.

#### The likelihood and the target

The model predicts the mean count of each gene, and the observed counts are scored against a negative binomial with one dispersion learned per gene. The loss is the mean negative log-likelihood over all cells and all measured genes, so every reconstruction figure in this paper is in nats per gene. Genes hidden from the encoder during training are still demanded of the decoder, which makes this masked autoencoding.

### Adversarial study removal head

The second head of the decoder is an adversarial network designed to actively remove batch information from the latent. The network is trained to predict the study that a cell came from given the latent. It is given the latent means rather than sampling from the gaussian space. This removes variational noise that the adversarial head does not need to model. To make it an adversarial network, during backpropagation the gradient is reversed before reaching the latent, making discriminator performance a pressure against batch information.

Two weights govern this. One is the share of total loss attributed to the discriminator which governs how much the model optimises for discrimination. The other is the scaling factor of the reversed gradient. This determines how much the discriminator affects the encoder. It is the second that traces the frontier reported in this paper.

As with any adversarial network, the discriminator’s capacity is a sensitive hyperparameter. A strong discriminator prevents the model from learning anything while a weaker one is easily fooled by the encoder. The failure mode of a weaker discriminator is described in the Supplementary Note 8. ELAJ uses a discriminator with three linear layers of width 256, with a leaky rectifier, no dropout, and layer normalisation after each layer.

### Elastic cell similarity head

The third head of the decoder is a selective pressure head adapted from scGPT. Notably, this head acts pairwise on the cell embeddings within a batch and not against one cell. Every pair of cells is checked against a cosine similarity threshold of 0.8. Pairs falling below the threshold are pushed away from each other while cells that clear the threshold are pulled closer together and pairs at or below zero cosine are left untouched.

In practice this acts as a sharpening term and its purpose is to make a collapsed latent expensive. A single undifferentiated cloud is as uninformative as clear study-sectioned clouds. This head stretches dissimilar cells in a batch while simultaneously pushing similar cells together. Crucially, every pair is drawn from one study because a batch is composed of one study by construction. A cross-study pair of the same cell type with a low cosine because of batch effects would be driven further apart instead of closer. That puts unnecessary pressure on the adversarial head. Confined to one study the term can sharpen within-study structure, which helps gather biologically similar cells together.

### Menstrual-phase head

The fourth head is the only head other than reconstruction that introduces new information in the model rather than moulding existing information. Cycle phase is among the largest sources of biological variation in endometrium. The menstrual phase head is a linear classifier that reads the Gaussian latent means and predicts the cell’s menstrual-cycle phase.

The reconstruction head has no pressure to isolate menstrual cycle. Each donor contributes a single biopsy in this corpus which is a data confound that needs to be taken into consideration. That relates directly to the adversarial head as it acts against menstrual cycle information simply because it has the same geometric form as a study effect. The menstrual phase head gives that trade-off a second side, so moving the adversarial strength traces a frontier rather than erasing both at once.

However, a head with hidden layers would learn how to separate the latent nonlinearly which doesn’t necessarily make the latent more informative. Instead ELAJ uses a single linear map that puts the separation pressure directly on the latent, creating a more interpretable subspace.

Notably, ELAJ is only semi-supervised on menstrual phase because 512,101 of 1,161,472 training cells have menstrual phase metadata. Unlabelled cells are not penalised. The effects of this head are quantified through ablation studies described in results.

Menstrual phase is the only label the model is given. Cell type, disease status, stage and grade have no head in any configuration reported here, so every result on those is unsupervised.

### Composite objective

The four heads are trained together through one loss value. Reconstruction acts over all genes with weight 1 while every other term is weighted against it as:

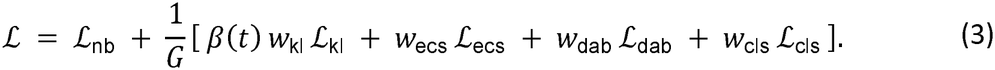

In equation (3), *w*_kl_ is 1, *w*_ecs_ 50, *w*_dab_ 0.5 and *w*_cls_ 40. Reconstruction is a mean over genes while the four bracketed terms are per-cell quantities, so each is divided by the number of genes that batch’s study measured (*G*).

The price on the latent is the usual one: the Kullback–Leibler divergence between each cell’s posterior and a unit Gaussian, summed over the sixteen dimensions and averaged over cells. β(*t*) ramps it linearly from zero over the first 5% of training steps, reaching 0.5, because until reconstruction is established the latent holds nothing worth paying for and a full price collapses it first. *w*_kl_ is the second of the paper’s two knobs: at a fixed adversarial strength it moves the model along the frontier rather than displacing the frontier itself.

*λ*_dab_ is absent from equation (3), which is deliberate. It scales the gradient as it is reversed on the way to the encoder, so it governs how much of the adversarial loss the latent feels while leaving the discriminator’s own training untouched. That is the knob which traces the frontier, and it is set to 168 in the reported arm. Only the first two terms are the model’s own objective. Checkpoint selection and early stopping read reconstruction alone.

### Cross-donor agreement

In this corpus, every donor was biopsied only once. Because of that, each donor has exactly one menstrual phase, one disease status, and one stage or grade. Each of these labels is therefore a property of the donor rather than of the cell. This means the label does not vary between cells of the same donor. Cell type is the only exception as it varies within a single biopsy.

The simplest way to determine whether the latent holds some structure for a given label is: check if cells agree with their neighbours. Functionally, take each cell’s nearest neighbours in the latent and measure how often they share its label. We refer to this as plain agreement. However, since labels are constant for cells of a single donor, the model can get away with clumping cells by donor without learning labels. This collapses the latent into a donor identifier instead of a tool to encode biological information.

Naturally, plain agreement is not able to distinguish donor clustering from label clustering. Only the latter is beneficial. Out of the agreement a plain measurement reports, between 44% and 71% is the free same-donor part. Plain agreement on a donor-constant label is therefore largely a readout of how well a model memorised the donor.

Instead we calculate cross-donor agreement. For each label, first the hundred nearest neighbours of every cell are found in the sixteen-dimensional latent and assembled into a donor-by-donor matrix. Only cells carrying the label being measured are considered. So, entry (*d, d^′^*) represents the number of neighbours of donor *d* coming from donor *d*^′^ summed over all cells. Each row therefore records where the neighbours of one donor’s cells came from. Same-donor relations are removed by discarding the diagonal (where *d=d*^′^) leaving only cross-donor relations in the matrix. Cross-donor agreement is then: the number of cross-donor relations with the same label divided by the total number of cross-donor relations. This discards the same-donor part that conflates label clustering with donor clustering.

Crucially, the raw cross-donor agreement score is subject to the prevalence of a given label. The chance rate is the probability that two random donors share a label. It is calculated as 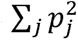. It signifies how likely it is for a model to predict the labels by naively looking at the number of donors with a given label. A label that is very prevalent would be an easy guess. Agreement is therefore reported as excess over the chance rate. Excess is 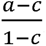, so zero is what a label-blind latent would score, one is perfect, and labels with different numbers of levels are now comparable.

The framework so far has allowed us to ignore same-donor neighbours and remove the advantage of clumping donor cells together, ignore the effects of prevalent labels, and compare across labels using excess. However one critical issue remains. What we need to know is whether an excess could have arisen by accident. Excess answers only half of that. It measures the distance between the latent’s score and the chance rate, and the chance rate is a single average. It marks the middle of what a random dealing of labels to donors would produce. It does not say how far from that middle a random dealing can land. Where few donors carry a label, the answer is far. One dealing can put several same-label donors in the same region of the latent and produce a high excess on its own. Excess cannot tell that apart from a latent that has genuinely grouped them.

The null is obtained by reassigning labels to donors. The matrix is held fixed. Only the donor-to-label map is shuffled, two hundred times, and each shuffle is scored through the same expression. This asks what agreement this latent would produce if the same labels had been dealt to different donors. That is the appropriate null for a quantity constant within a donor. The reported *p* is one-sided. It counts the observed arrangement among the possibilities, 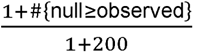, so the smallest value it can take is 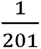.

The width of that null depends on how many donors carry the label. Each label is therefore read against its own null rather than a common threshold. The null’s 95th percentile is reported with every value, on the same excess scale: 0.06 for cell family across 34 donors, 0.18 for menstrual phase across 36, 0.12 for endometriosis grade across 18, and 0.42 for surgical stage across 16. A label carried by few donors has a wide null. An agreement that falls below it is reported as undetectable at that donor count.

Because the labels are constant within donors, the matrix is a sufficient statistic. Agreement and its null are arithmetic on a table of integers with at most one row per donor. The neighbour search that produced that table is the only step needing the whole corpus in memory. Any later regrouping of a label is recomputed from the stored matrix without re-embedding a cell.

The construction is a permutation test of assortativity on a fixed graph. The statistic is the share of edges joining same-label nodes. That is the enumerative mixing coefficient of^46^, computed here on a donor graph rather than the usual node graph. Testing it by permuting group identities against an unchanged proximity structure is the procedure of^47^. Permuting at the level of the donor rather than the cell is what^33^ prescribe. Donors, not cells, are the independent replicates in a multi-donor single-cell study.

### Comparison methods

Nine representations were computed on this corpus and scored under the estimator above. Five are integration and dimension-reduction methods: principal components as implemented in Scanpy^48^, scVI^20^, scANVI^21^, Harmony^18^ and Scanorama^19^. Four are pretrained single-cell foundation models: scGPT^22^, Geneformer^23^, SCimilarity^25^ and scFoundation^24^. Each was run at its own published default width, which is 16 dimensions for principal components, scVI and scANVI, 50 for Harmony, 100 for Scanorama, and between 256 and 3,072 for the foundation models.

Every comparison was given the 30,962 genes shared across the corpus rather than the 15,496 this model selects. Gene selection is part of the architecture being evaluated, so handing the selection to a comparison would make it part of the comparison instead.

Principal components, scVI and scANVI were fitted on the training donors and applied unchanged to held-out ones. Harmony and Scanorama have no out-of-sample projection, so each was fitted on the cells it was scored on, and Table 1 marks both. scANVI was given harmonised cell family, the label its semi-supervised objective requires.

The four foundation models were used zero-shot, through their published checkpoints and their own gene vocabularies, with no fine-tuning. Zero-shot transfer is what a pretrained representation offers a corpus it has not seen, and it is the setting in which these models have been evaluated directly^26^. SCimilarity is pretrained with supervision on cell type, so cell family is not a withheld label for it.

### Label transfer

Only two studies annotated their own cells. duempelmann_2026 and marecko_2024 supply a cell family for 640,606 cells from 118 donors. To compare cell families across the whole corpus, each of the remaining 937,122 cells was given the family held by the majority of its 25 nearest annotated cells, by Euclidean distance in the latent of the reported model and with ties broken in a fixed order. The nine target studies contribute no annotated cells, so every transfer crosses both a donor and a study by construction.

The transfer uses the four families the two studies share: stromal, epithelial, endothelial and immune. Finer annotation was available in each study separately but the labels could not be combined. Each assignment records the share of the 25 neighbours that voted for the winning family, their mean distance, and how many donors and studies they came from, so that any downstream analysis can restrict itself to confident calls.

The transfer was validated in two ways before any label was written. The first tests whether a label survives the move from one study to another. Each annotated study was used as the reference for 60,000 cells of the other, and a balanced accuracy above 0.90 was required.

Labels from marecko_2024 recovered the annotation of duempelmann_2026 at a balanced accuracy of 0.9596, and the reverse at 0.9640, with accuracies of 0.9862 and 0.9845. The second tests a tissue absent from both references. li_2025 profiles follicular fluid and annotates its cells in its own vocabulary, so its immune cells were required to be called immune. They were, at an accuracy of 0.9966. Its granulosa cells have no endometrial counterpart and were assigned to an existing family without being flagged (Supplementary Note 5).

### Optimisation

The 44 gene groups are not the same size. Real counts run from 247 to 493 genes. Running all of them in one batched call means padding every group to the largest, and attention is quadratic in sequence length, so run as one block, 46.7% of the attention arithmetic would be spent on padding.

The groups are therefore sorted by size and run in four buckets, each padded only to its own largest member (Note 7, Supplementary Table 29). This lowers the share spent on padding to 12.9%. Nothing about the model changes. Each group keeps its own weights and its own independence, and only the order they are executed in differs.

Training runs in bf16 for its efficiency. The negative-binomial loss is held in fp32 regardless, because it is not numerically safe at reduced precision.

The remaining settings are AdamW^49^ at a learning rate of 10^—3^, weight decay 10^—4^, batch size 256 and gradient clipping at 1.0 (Supplementary Note 8, Supplementary Table 30).. The weight on the Kullback–Leibler term is ramped from zero to 0.5 over the first 5% of steps, as above. The learning rate follows a cosine schedule whose period is set to a twenty-epoch horizon. That horizon fixes how long the learning rate stays high, and no arm in this project reaches it. What ends a run is early stopping on held-out reconstruction loss, with a patience of five epochs after a two-epoch warmup. A batch is drawn from one study by construction.

Every arm reported here is a single run at seed 24.

All training and evaluation ran on BlueBEAR, the University of Birmingham’s high performance computing service. Each arm was given one NVIDIA A100 with 80 GB of device memory, 16 CPU cores and 100 GB of host memory. The reported arm reached its selected checkpoint in 10 h 55 min of wall time.

### Use of large language models

This project used generative artificial intelligence. None of the architectural, experimental, curative, scientific, interpretive or directional decisions were made by it. In descending order of usage, Claude Opus 5.5, Claude Opus 5, Claude Sonnet 4.8 and Claude Sonnet 4.5 were used, accessed primarily through Claude Code, and the tasks fall into three groups. The first is code writing. The system was given the project plan, the code flow and the programmatic architecture, and was required to document every module it wrote; the code was then reviewed manually against that documentation. The second is testing. Unit, smoke and pre-flight tests were a standing requirement of every module from the outset, which produced nearly 2,000 passing tests across 115 files, run in full on the training hardware before each wave of experiments was allowed to submit and made debugging and maintenance a part of writing rather than a separate stage. The third is proofreading, including a search for logical gaps in this manuscript and in the analysis that precedes it. Every number reported here is additionally checked by two independent auditing scripts that trace it to a named file, and a manuscript cannot be built with an unsourced value in it.

## Ethics

This study is a secondary analysis of publicly available, de-identified single-cell data, and no new samples were collected. Each source study reports ethical approval and informed consent from its donors in its publication. No further ethical approval was required for this analysis.

## Data availability

This study analysed previously published data and generated no new primary data. All datasets are publicly available. Gene Expression Omnibus: GSE266265^13^, GSE247695^50^, GSE214411^15^, GSE218044^16^, GSE213216^11^, GSE203191^14^ and GSE179640^12^. ArrayExpress: E-MTAB-14039^8^. CZ CELLxGENE Discover: collections 9ddea8d9 and 968885c5^3^. CNGBdb: CNP0006183^51^. Source data are provided with this paper.

## Funding information

None

## Code availability

All code for data preparation, model training and evaluation is available at https://github.com/AtharvaOnGitHub/ELAJ under the MIT licence.

## Acknowledgements

The authors thank Ajith Kumar for discussion. The authors acknowledge the University of Birmingham’s BEAR Research Data Store; the compute BlueBEAR provided is described in Methods.

## Author contributions

A.W. designed and implemented the model, ran the experiments, performed the analysis and wrote the manuscript. A.A. supervised the project throughout, and advised on its direction, design and interpretation. S.S. advised on the clinical interpretation of the results and reviewed the manuscript. All authors read and approved the manuscript.

## Competing interests

The authors declare no competing interests.

## Notes

### Competing Interest Statement

The authors have declared no competing interest.

