## Supplementary for "Pathway-grouped attention replaces pretraining scale in a single-cell atlas of endometriosis"

**Supplementary Information**
ELAJ: a single-cell disease atlas for endometriosis

### Supplementary Note 1 The six frontier arms

The frontier in the main text is traced by six models that differ in two coefficients. In this note we report every model on every axis, the training record of each, and the latent of each under four colourings. Our purpose is to let a reader check the two claims the main text makes about the coefficients: that the adversarial weight moves the achievable trade-off and then saturates, and that the information cost slides a model along it.

#### The design

Our two coefficients are $\lambda_{\mathrm{dab}}$, which scales the reversed gradient from the adversarial study-removal head on its way into the encoder, and $w_{\mathrm{kl}}$, the weight on the Kullback–Leibler term that prices the latent (Methods, *Composite objective*). We arranged them as a three-by-two grid, $\lambda_{\mathrm{dab}}\in\{7,168,336\}$ against $w_{\mathrm{kl}}\in\{1,30\}$. Everything else is shared and byte-identical across the six configuration files, which a test in the repository enforces: the same vocabulary, the same donor-level split, seed 24, a twenty-epoch horizon with early stopping at a patience of five, and checkpoint selection by the lowest held-out reconstruction loss. We adjusted no model after its run started. Each took between 9.1 and 11.2 hours on one A100 (Table 2, Supplementary Fig. 1), which is the fact behind the main text’s claim that a model of this size can be retrained often enough to measure a trade-off rather than report a point.

#### The two coefficients do different things

Tables 1, 2 and 3 carry the six models on every axis, the training record and each cross-donor value with its permutation $P$. Two patterns run through them and they are not the same pattern.

Raising the adversarial weight buys donor-blindness, and then stops buying it. From the lowest weight to the middle one, donor recovery and study separation improve in both information-cost columns. What that costs in biology is where the two columns part: under the cheap prior the cycle and cell family do not move at all, and under the strong one both fall. Raising the weight again to the highest setting reverses the purchase, and does so in both columns and on all three axes at once, so donor recovery, study separation and the cycle are each worse than at the middle weight. A knob that improves the cost axes up to a point and then worsens everything together has saturated, and the middle weight is therefore the weight of both reported models rather than the largest one we tried.

The information cost behaves differently: it buys the same donor-blindness and charges biology for it. Raising it improves donor recovery and study separation at every one of the three adversarial weights, and at the two higher weights it takes the cycle, cell family, the sixty-way cell type and disease down in the same step. Only at the lowest adversarial weight, where there is little study signal removed to begin with, do cell family and disease hold while the cycle falls. Thus the two coefficients are distinguishable by the direction they move things in rather than by how far: a coefficient that moves the cost axes while the biology holds, and then stops, is moving the achievable trade-off, while a coefficient that moves cost and biology together is sliding a model along it. Overall, the grid is what separates the two, and a single correction strength could not have.

**Supplementary Table 1 | The six frontier models and the five ablations on the biological axes.** Cross-donor excess agreement for the cycle, cell family, merged severity, rASRM stage^1^ and grade; $k$NN agreement for the sixty-way cell type and for cell-cycle phase; pooled control-against-eutopic agreement for disease. All on the 416,256-cell held-out split.

| arm | cycle | family | cell type | cell cycle | disease | severity | stage | grade |
| --- | --- | --- | --- | --- | --- | --- | --- | --- |
| $\lambda_{\mathrm{dab}}$ 7, $w_{\mathrm{kl}}$ 1 | 0.7337 | 0.9829 | 0.5043 | 0.4720 | 0.3449 | 0.1195 | 0.1626 | $-$0.0394 |
| $\lambda_{\mathrm{dab}}$ 7, $w_{\mathrm{kl}}$ 30 | 0.6791 | 0.9841 | 0.4834 | 0.4514 | 0.3483 | 0.1304 | 0.1404 | $-$0.0430 |
| $\lambda_{\mathrm{dab}}$ 168, $w_{\mathrm{kl}}$ 1 | 0.7346 | 0.9820 | 0.4964 | 0.4627 | 0.3364 | 0.1157 | 0.1313 | $-$0.0414 |
| $\lambda_{\mathrm{dab}}$ 168, $w_{\mathrm{kl}}$ 30 | 0.6033 | 0.9565 | 0.4442 | 0.4298 | 0.3045 | 0.1155 | 0.0833 | $-$0.0383 |
| $\lambda_{\mathrm{dab}}$ 336, $w_{\mathrm{kl}}$ 1 | 0.7146 | 0.9779 | 0.4890 | 0.4643 | 0.3558 | 0.0950 | 0.1352 | $-$0.0728 |
| $\lambda_{\mathrm{dab}}$ 336, $w_{\mathrm{kl}}$ 30 | 0.5922 | 0.9553 | 0.4477 | 0.4256 | 0.3304 | 0.1245 | 0.0887 | $-$0.0366 |
| random gene grouping | 0.6780 | 0.9606 | 0.4889 | 0.4682 | 0.2698 | 0.0572 | 0.1161 | $-$0.0723 |
| no phase head | 0.4812 | 0.9794 | 0.4536 | 0.4029 | 0.3170 | 0.1429 | 0.1535 | $-$0.0227 |
| no ECS | 0.7397 | 0.9837 | 0.4994 | 0.4681 | 0.3638 | 0.1232 | 0.2190 | $-$0.0438 |
| no DNS sentinel | 0.7308 | 0.9816 | 0.4944 | 0.4729 | 0.3615 | 0.1047 | 0.0799 | $-$0.0549 |
| no order statistics | 0.6384 | 0.9798 | 0.4826 | 0.4622 | 0.3225 | 0.1158 | 0.0918 | $-$0.0358 |

**Supplementary Table 2 | The cost axes and the training record.** Donor recovery and study separation are lower-is-better. val_nb_ is the held-out negative-binomial reconstruction loss at the selected checkpoint; epochs is the number run before early stopping; best is the selected epoch; hours is wall-clock on one A100.

| arm | donor | study sep. | val${}_{nb}$ | epochs | best | hours |
| --- | --- | --- | --- | --- | --- | --- |
| $\lambda_{\mathrm{dab}}$ 7, $w_{\mathrm{kl}}$ 1 | 0.5837 | 0.8636 | 0.4016 | 10 | 4 | 10.1 |
| $\lambda_{\mathrm{dab}}$ 7, $w_{\mathrm{kl}}$ 30 | 0.5389 | 0.8587 | 0.4025 | 11 | 5 | 11.2 |
| $\lambda_{\mathrm{dab}}$ 168, $w_{\mathrm{kl}}$ 1 | 0.5188 | 0.7613 | 0.4024 | 10 | 4 | 10.2 |
| $\lambda_{\mathrm{dab}}$ 168, $w_{\mathrm{kl}}$ 30 | 0.3975 | 0.6544 | 0.4046 | 9 | 3 | 9.1 |
| $\lambda_{\mathrm{dab}}$ 336, $w_{\mathrm{kl}}$ 1 | 0.5277 | 0.8200 | 0.3991 | 10 | 4 | 10.2 |
| $\lambda_{\mathrm{dab}}$ 336, $w_{\mathrm{kl}}$ 30 | 0.4154 | 0.7190 | 0.4023 | 9 | 3 | 9.2 |
| random gene grouping | 0.5323 | 0.7701 | 0.3911 | 18 | 12 | 18.5 |
| no phase head | 0.3754 | 0.6523 | 0.4083 | 8 | 0 | 8.1 |
| no ECS | 0.5520 | 0.8340 | 0.4004 | 10 | 4 | 8.9 |
| no DNS sentinel | 0.5207 | 0.7818 | 0.4005 | 11 | 5 | 11.1 |
| no order statistics | 0.4943 | 0.7600 | 0.3979 | 10 | 4 | 9.6 |

**Supplementary Table 3 |** **Every cross-donor value with its permutation** $P$, 200 permutations of the donor-to-label map, so the floor is 0.005. The cycle and cell family clear their nulls in every model. Severity among patients and grade clear them in none, and grade is negative in all eleven.

| arm | cycle | family | severity | patients only | stage | grade |
| --- | --- | --- | --- | --- | --- | --- |
| $\lambda_{\mathrm{dab}}$ 7, $w_{\mathrm{kl}}$ 1 | 0.7337 (0.005) | 0.9829 (0.005) | 0.1195 (0.269) | $-$0.0926 (0.771) | 0.1626 (0.303) | $-$0.0394 (0.492) |
| $\lambda_{\mathrm{dab}}$ 7, $w_{\mathrm{kl}}$ 30 | 0.6791 (0.005) | 0.9841 (0.005) | 0.1304 (0.209) | $-$0.0893 (0.766) | 0.1404 (0.244) | $-$0.0430 (0.512) |
| $\lambda_{\mathrm{dab}}$ 168, $w_{\mathrm{kl}}$ 1 | 0.7346 (0.005) | 0.9820 (0.005) | 0.1157 (0.289) | $-$0.0968 (0.781) | 0.1313 (0.303) | $-$0.0414 (0.497) |
| $\lambda_{\mathrm{dab}}$ 168, $w_{\mathrm{kl}}$ 30 | 0.6033 (0.005) | 0.9565 (0.005) | 0.1155 (0.249) | $-$0.0783 (0.746) | 0.0833 (0.249) | $-$0.0383 (0.527) |
| $\lambda_{\mathrm{dab}}$ 336, $w_{\mathrm{kl}}$ 1 | 0.7146 (0.005) | 0.9779 (0.005) | 0.0950 (0.353) | $-$0.1350 (0.851) | 0.1352 (0.279) | $-$0.0728 (0.667) |
| $\lambda_{\mathrm{dab}}$ 336, $w_{\mathrm{kl}}$ 30 | 0.5922 (0.005) | 0.9553 (0.005) | 0.1245 (0.219) | $-$0.0817 (0.751) | 0.0887 (0.239) | $-$0.0366 (0.517) |
| random gene grouping | 0.6780 (0.005) | 0.9606 (0.005) | 0.0572 (0.468) | $-$0.1247 (0.801) | 0.1161 (0.323) | $-$0.0723 (0.627) |
| no phase head | 0.4812 (0.005) | 0.9794 (0.005) | 0.1429 (0.149) | $-$0.0599 (0.766) | 0.1535 (0.119) | $-$0.0227 (0.438) |
| no ECS | 0.7397 (0.005) | 0.9837 (0.005) | 0.1232 (0.274) | $-$0.0978 (0.761) | 0.2190 (0.199) | $-$0.0438 (0.522) |
| no DNS sentinel | 0.7308 (0.005) | 0.9816 (0.005) | 0.1047 (0.333) | $-$0.1137 (0.771) | 0.0799 (0.328) | $-$0.0549 (0.542) |
| no order statistics | 0.6384 (0.005) | 0.9798 (0.005) | 0.1158 (0.279) | $-$0.0785 (0.726) | 0.0918 (0.289) | $-$0.0358 (0.473) |

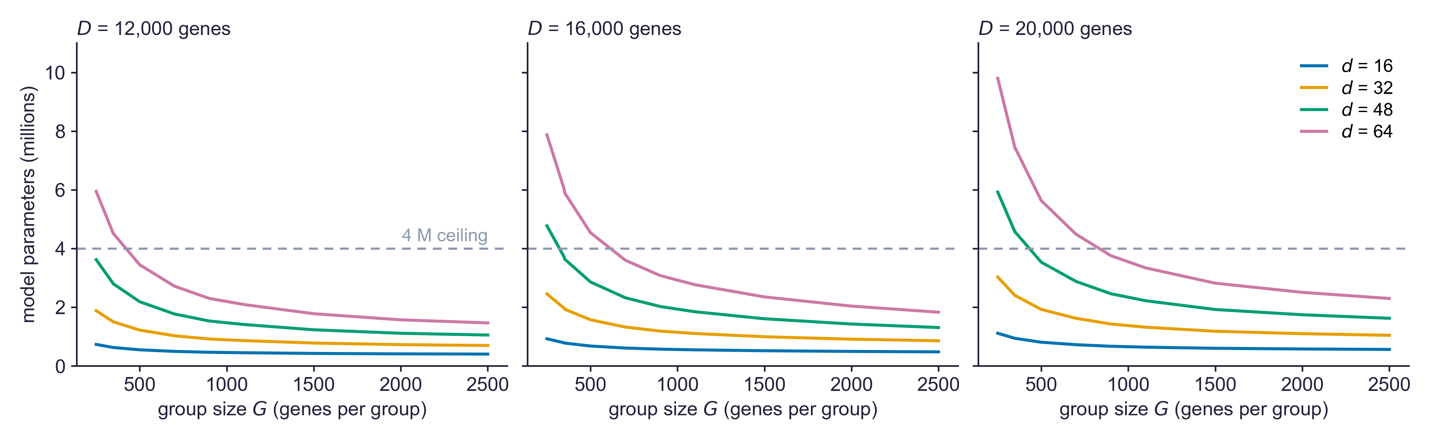

**Supplementary Fig. 1 | Every model in this paper trains in about ten hours, which is what makes a trade-off measurable rather than a point.** Wall-clock hours on one NVIDIA A100 for each of the six frontier models and the five ablations, summed over training and validation epochs. Bar colour encodes the information cost $w_{kl}$ for the frontier models and marks the ablations as counterfactuals of the base. The dotted rule is the mean. The six frontier models span 9.1 to 11.2 hours; the longest run of all is the random-grouping ablation, which went eighteen epochs before early stopping. Eleven models at this cost is around five A100-days in total, where a single pretrained model of 100 million parameters yields one fixed point and no curve.

#### What the training curves show

Supplementary Fig. 2 gives held-out and training reconstruction loss per epoch for the six models, and Supplementary Fig. 3 the per-epoch validation cycle agreement. The three $w_{\mathrm{kl}}=1$ models select epoch 4 and the three $w_{\mathrm{kl}}=30$ models epoch 3 or 5, so no selected checkpoint is a first or a last epoch and every run converged inside the horizon. Notably, the stronger prior converges one epoch earlier and pays for it in reconstruction, 0.4046 against 0.4024 at $\lambda_{\mathrm{dab}}=168$. In every run the validation cycle agreement rises over the first two to four epochs and then plateaus, and the selected checkpoints sit on the plateau.

One caution about that readout. It is $k=30$ on 19,972 validation cells and is not the benchmark’s cross-donor agreement, which is $k=100$ on the full held-out split. We use it as a trajectory and not as a value to quote.

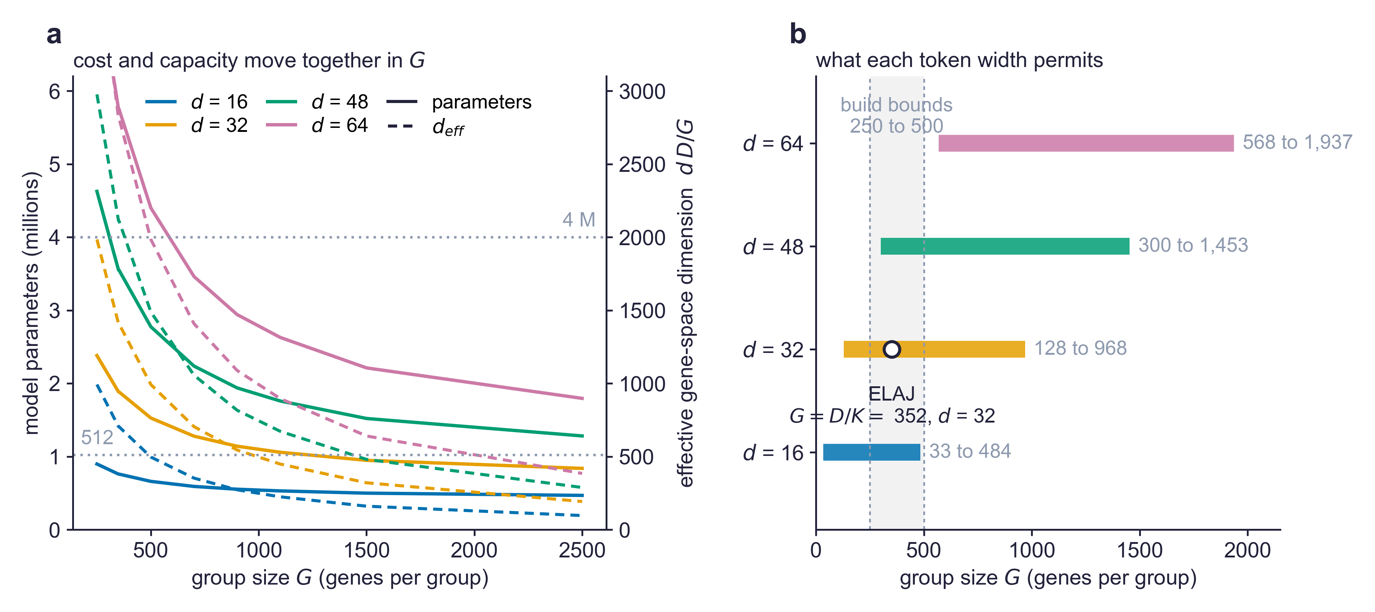

**Supplementary Fig. 2 | No selected checkpoint is a first or a last epoch, and the stronger prior converges earlier and fits worse.** Held-out (solid) and training (dotted) negative-binomial reconstruction loss per cell, per epoch, for the six frontier models, each line named at its right-hand end. Colour encodes the information cost, blue $w_{kl}=1$ and red $w_{kl}=30$, so three models share each colour and the name on the line is what tells them apart. Filled circles mark the checkpoint selected by lowest held-out loss. The three $w_{kl}=1$ models select epoch 4 and the three $w_{kl}=30$ models epoch 3 or 5, so every run converged inside the twenty-epoch horizon with none stopping at an endpoint. At $\lambda_{dab}=168$ the stronger prior pays 0.4046 against 0.4024 in held-out loss.

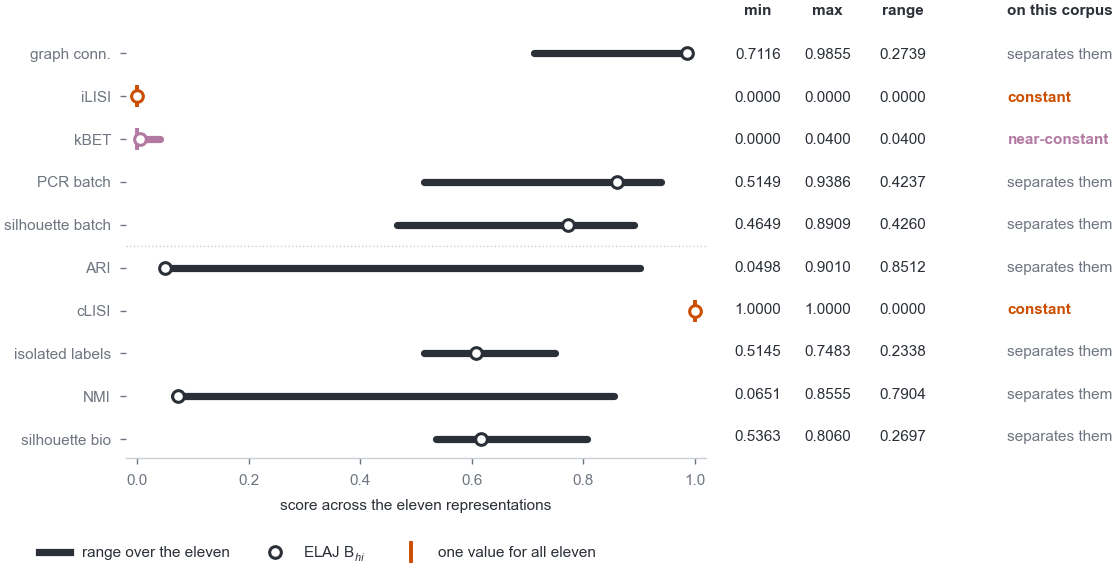

**Supplementary Fig. 3 | Cycle structure arrives in the first two to four epochs and then plateaus, and every selected checkpoint sits on that plateau.** Per-epoch validation cross-donor cycle agreement for the six frontier models, each line named at its right-hand end, with colour encoding the information cost as in Supplementary Fig. 2. Open rings mark the checkpoint selected by lowest held-out reconstruction loss, which is chosen without reference to this quantity. One caution about the scale: this readout is $k=30$ on 19,972 validation cells and is not the benchmark’s cross-donor agreement, which is $k=100$ on the full 416,256-cell held-out split, so it is read as a trajectory and never quoted as a value.

#### The latent of each arm

Supplementary Figs. 4 to 8 give a two-dimensional UMAP^2^ of five of the six latents over the same 400,000 cells, each under four colourings: cell family, study with the eleven-hue palette of Fig. 1, menstrual phase and disease status. Nothing moves between the four panels of a figure except the colour. We pinned the index of those cells to a file so that every model is drawn on identical cells. The sixth latent is the reported B_hi_, which main-text Fig. 4 gives under nine colourings including these four, and that figure is the one to read the other five against.

The study panels put the frontier in a form the column cannot. At $\lambda_{\mathrm{dab}}=7$ the largest study holds a territory of its own and several smaller studies sit in lobes that touch nothing (Supplementary Figs. 4 and 5). At the middle weight the studies interleave through a central mass while the largest still dominates one side (main-text Fig. 4a). Under the stronger information cost the embedding is a single connected body with studies interleaved throughout (Supplementary Fig. 6), and doubling the adversary again does not continue that progression (Supplementary Figs. 7 and 8). That is the order of the study-separation column read as geography: what the scalar gives as three numbers, the pictures give as the location of the separation that is left, which is the thing a reader would want to know before trusting the scalar. The phase panels run the other way, losing contiguity in the same order, and the disease panels are the control: no model organises the embedding by disease status, which is what makes the cross-donor disease figures worth reporting as scalars and not as pictures.

Overall, the six models and their embeddings make one point in two forms. Pushing the adversary harder buys donor-blindness until it saturates, and pricing the latent higher buys the same donor-blindness by giving up biology, so a single correction strength is a position on a trade-off rather than a description of one.

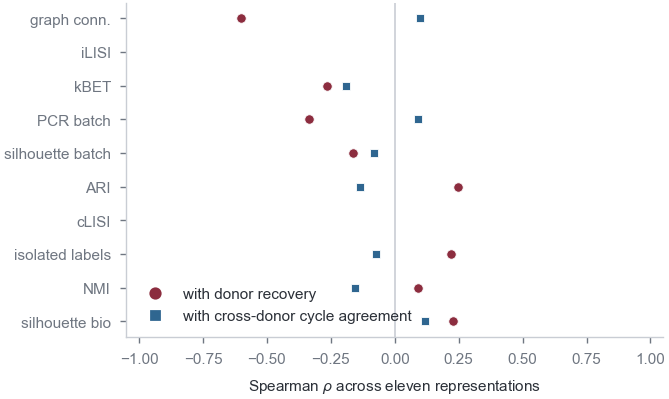

**Supplementary Fig. 4 | The** $\lambda_{dab}=7$**,** $w_{kl}=1$ **latent**, the same 400,000 cells under four colourings: **a** cell family, **b** study with the eleven-hue palette of Fig. 1, **c** harmonised menstrual phase and **d** disease status. Nothing moves between the four panels except the colour, and the same cells appear in every figure of this series and in main-text Fig. 4, which is ELAJ B_hi_ and the model to read the others against. Cells lacking a label are grey. This is the weakest adversary of the grid. The largest study holds a territory of its own and several smaller studies sit in lobes that touch nothing, which is the 0.8636 study separation of Table 2 seen as geography.

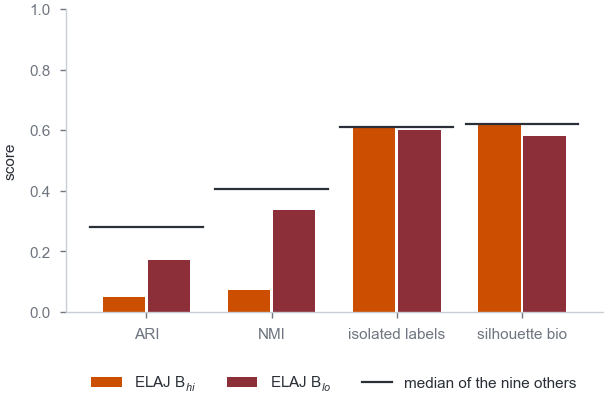

**Supplementary Fig. 5 | The** $\lambda_{dab}=7$**,** $w_{kl}=30$ **latent**, the same 400,000 cells under four colourings: **a** cell family, **b** study, **c** harmonised menstrual phase and **d** disease status. Nothing moves between the four panels except the colour, and the same cells appear in every figure of this series and in main-text Fig. 4, which is ELAJ B_hi_ and the model to read the others against. Cells lacking a label are grey. This is the weakest adversary under the strong prior. Study territories persist, at 0.8587 separation, while the phase panel has already lost contiguity and the cycle has fallen to 0.6791.

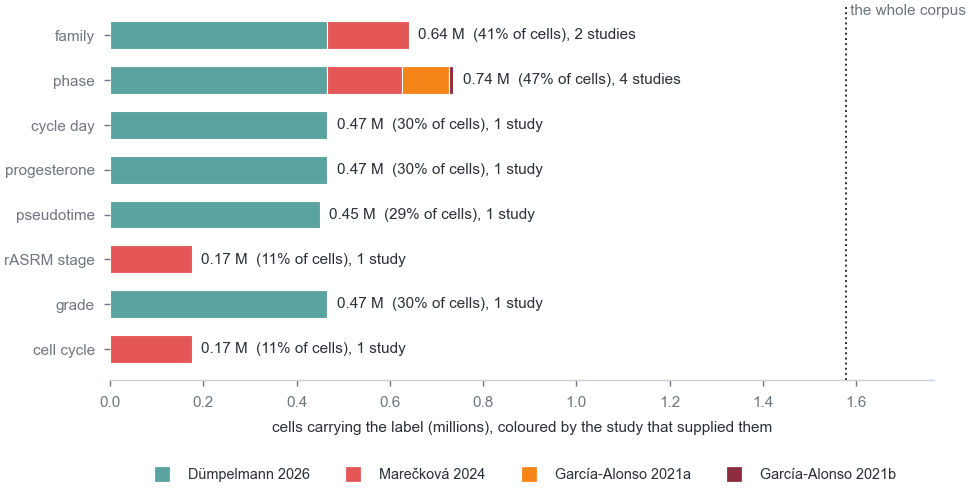

**Supplementary Fig. 6 | The ELAJ B_lo_ (**$\lambda_{dab}=168$**,** $w_{kl}=30$**) latent**, the same 400,000 cells under four colourings: **a** cell family, **b** study, **c** harmonised menstrual phase and **d** disease status. Nothing moves between the four panels except the colour, and the same cells appear in every figure of this series and in main-text Fig. 4, which is ELAJ B_hi_ and the model to read the others against. Cells lacking a label are grey. This is one of the two reported models. The embedding is a single connected body with studies interleaved throughout, the best study separation of the six at 0.6544 and the best donor recovery at 0.3975, and the phase panel is the price: 0.6033 against B_hi_’s 0.7346.

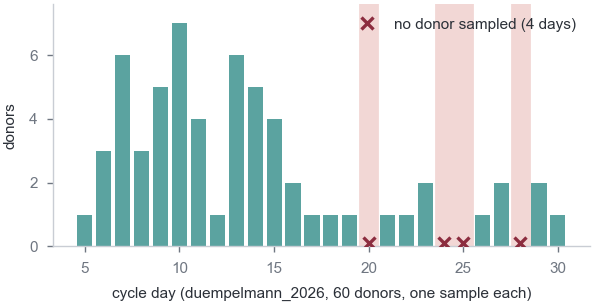

**Supplementary Fig. 7 | The** $\lambda_{dab}=336$**,** $w_{kl}=1$ **latent**, the same 400,000 cells under four colourings: **a** cell family, **b** study, **c** harmonised menstrual phase and **d** disease status. Nothing moves between the four panels except the colour, and the same cells appear in every figure of this series and in main-text Fig. 4, which is ELAJ B_hi_ and the model to read the others against. Cells lacking a label are grey. This is twice the adversarial weight of the reported model, and study separation is worse than at 168, 0.8200 against 0.7613. That is the saturation this note describes rather than a further gain.

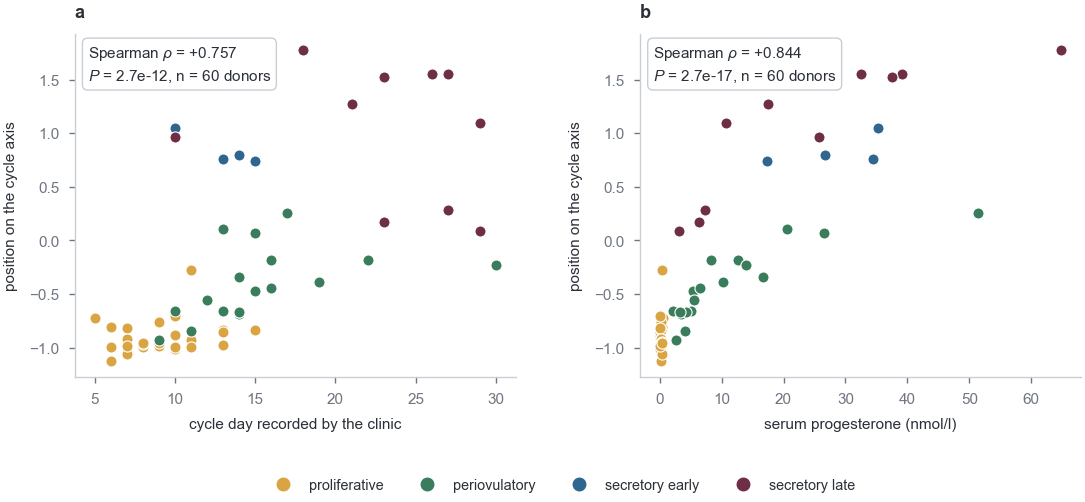

**Supplementary Fig. 8 | The** $\lambda_{dab}=336$**,** $w_{kl}=30$ **latent**, the same 400,000 cells under four colourings: **a** cell family, **b** study, **c** harmonised menstrual phase and **d** disease status. Nothing moves between the four panels except the colour, and the same cells appear in every figure of this series and in main-text Fig. 4, which is ELAJ B_hi_ and the model to read the others against. Cells lacking a label are grey. This is the strongest correction of the grid on both coefficients. It is worse than the middle weight on donor recovery, study separation and the cycle at once.

### Supplementary Note 2 The scIB scorecard on this corpus

The main text measures batch removal and biological conservation with two instruments built for this corpus, donor recovery and cross-donor agreement (Methods, *Cross-donor agreement*). The field’s standard instrument is the scIB battery^3^, ten metrics in two halves, and the atlas-building review recommends it for choosing an integration^4^. We therefore scored every representation reported in this paper on all ten. In this note we report the full scorecard, identify which of the ten separate these representations, and explain why the ones that do are ranking on something other than the quantity the paper is about. Throughout, the claim is about this corpus. scIB was built to rank integrations of multi-dataset atlases where the batch is the dataset and the biology to conserve is cell type. This note only analyses the validity of scIB metrics on this corpus.

#### What was scored

We computed ten metrics with the scib-metrics implementation on the 176,803 held-out cells that carry a cell-family label, which come from the two studies with cell type annotaions. The batch variable is study and the label has four levels. In addition, we computed seven of the ten against the sixty-level AnnotationRefined vocabulary over 132,261 cells. That vocabulary comes from a single study, so the three metrics that compare studies within a label have no second study to compare and are not defined on it.

We scored eleven representations: the two reported ELAJ models, five integration and dimension-reduction methods and four pretrained foundation models, each on the cells and gene policy recorded in the source table the main text uses. Table 4 is the scorecard on cell family and Table 5 the one on the finer vocabulary.

**Supplementary Table 4 |** **The scIB scorecard on cell family.** Eleven representations, ten metrics, 176,803 held-out cells from the two studies that annotated their cells; batch is study. The five columns on the left are scIB’s batch-correction half and the five on the right its biological-conservation half. Every metric is scaled so that one is best. The comparison representations are Harmony , Scanorama , scVI , scANVI , scGPT , Geneformer , SCimilarity and scFoundation .

| representation | graph conn. | iLISI | kBET | PCR batch | silhouette batch | ARI | cLISI | isolated labels | NMI | silhouette bio |
| --- | --- | --- | --- | --- | --- | --- | --- | --- | --- | --- |
| ELAJ B_hi_ | 0.9854 | 0.0000 | 0.0051 | 0.8603 | 0.7727 | 0.0498 | 1.0000 | 0.6066 | 0.0724 | 0.6157 |
| ELAJ B_lo_ | 0.9851 | 0.0000 | 0.0400 | 0.8295 | 0.7176 | 0.1708 | 1.0000 | 0.5991 | 0.3364 | 0.5824 |
| PCA | 0.7232 | 0.0000 | 0.0000 | 0.5249 | 0.4649 | 0.2026 | 1.0000 | 0.6098 | 0.2576 | 0.6206 |
| scVI | 0.9855 | 0.0000 | 0.0150 | 0.9268 | 0.8554 | 0.3495 | 1.0000 | 0.6055 | 0.4417 | 0.6157 |
| scANVI | 0.9832 | 0.0000 | 0.0210 | 0.9386 | 0.8656 | 0.3390 | 1.0000 | 0.6230 | 0.4473 | 0.6272 |
| Harmony | 0.9724 | 0.0000 | 0.0400 | 0.8341 | 0.8464 | 0.2821 | 1.0000 | 0.6115 | 0.4046 | 0.5910 |
| Scanorama | 0.7116 | 0.0000 | 0.0001 | 0.5149 | 0.5178 | 0.1980 | 1.0000 | 0.5738 | 0.2397 | 0.5835 |
| scGPT | 0.9685 | 0.0000 | 0.0184 | 0.9091 | 0.8909 | 0.4205 | 1.0000 | 0.6592 | 0.5735 | 0.6806 |
| Geneformer | 0.9577 | 0.0000 | 0.0001 | 0.7607 | 0.7197 | 0.0766 | 1.0000 | 0.5145 | 0.0651 | 0.5363 |
| SCimilarity | 0.8825 | 0.0000 | 0.0007 | 0.8181 | 0.7150 | 0.9010 | 1.0000 | 0.7483 | 0.8555 | 0.8060 |
| scFoundation | 0.8051 | 0.0000 | 0.0013 | 0.7689 | 0.7540 | 0.2332 | 1.0000 | 0.6681 | 0.3447 | 0.6918 |

**Supplementary Table 5 | The scIB scorecard on the sixty-level annotation.** The seven metrics that are defined when the label comes from a single study, over 132,261 held-out cells carrying duempelmann_2026’s^5^ AnnotationRefined. PCR batch is one for every representation because there is one study, so the variance explained by study is zero before and after.

| representation | graph conn. | PCR batch | ARI | cLISI | isolated labels | NMI | silhouette bio |
| --- | --- | --- | --- | --- | --- | --- | --- |
| ELAJ B_hi_ | 0.4480 | 1.0000 | 0.0306 | 0.9977 | 0.4658 | 0.3152 | 0.4589 |
| ELAJ B_lo_ | 0.3649 | 1.0000 | 0.0258 | 0.9968 | 0.4358 | 0.2726 | 0.4354 |
| PCA | 0.5006 | 1.0000 | 0.0358 | 0.9977 | 0.4622 | 0.3192 | 0.4478 |
| scVI | 0.5717 | 1.0000 | 0.0284 | 0.9980 | 0.4927 | 0.3199 | 0.4702 |
| scANVI | 0.5934 | 1.0000 | 0.0287 | 0.9981 | 0.4932 | 0.3234 | 0.4712 |
| Harmony | 0.4852 | 1.0000 | 0.0288 | 0.9984 | 0.4759 | 0.3129 | 0.4458 |
| Scanorama | 0.5340 | 1.0000 | 0.0323 | 0.9984 | 0.4877 | 0.3275 | 0.4689 |
| scGPT | 0.4931 | 1.0000 | 0.0281 | 0.9973 | 0.4912 | 0.3008 | 0.4764 |
| Geneformer | 0.3189 | 1.0000 | 0.0176 | 0.9963 | 0.4492 | 0.1854 | 0.4430 |
| SCimilarity | 0.5683 | 1.0000 | 0.0460 | 0.9981 | 0.4991 | 0.3532 | 0.4842 |
| scFoundation | 0.5648 | 1.0000 | 0.0336 | 0.9983 | 0.6071 | 0.3272 | 0.6362 |

#### What the ten metrics ask

The five batch metrics ask whether the declared batch, study identity, has stopped being visible. iLISI^6^ counts how many studies a cell’s neighbourhood draws on. kBET^7^ asks the stricter version of the same question, whether the local mix of studies matches the global one. Silhouette batch^8^ asks whether studies separate within one cell label. PCR batch compares the variance a study explains before and after integration. Graph connectivity asks whether each label’s cells still form one connected neighbour graph.

The five biological metrics ask whether the cell label survived. cLISI is iLISI’s mirror and counts how many labels a neighbourhood draws on, where one is best. Silhouette bio asks whether labels separate with a margin. Isolated labels asks whether the label present in fewest studies stays separable. ARI^9^ and NMI do something different from the other eight: they run Leiden clustering^10^ over a sweep of resolutions and report the best agreement between the clusters found and the label. Two metrics therefore score a partition, and eight score a neighbourhood. That distinction is what the rest of this note turns on.

#### iLISI, cLISI, and kBET carry no signal here

Reading down the scorecard, two columns are the same number all the way down. iLISI is 0.0000 for every one of the eleven representations, and cLISI is 1.0000 for every one. A third, kBET, moves only between 0.0000 and 0.0400. That is not what we expected to find, because these eleven representations are not alike: they differ by 0.27 in donor recovery, by 0.30 in cross-donor cycle agreement and by 0.19 in study separation. A metric that returns one value for a set of representations that differ that much is not ranking them (Supplementary Fig. 9).

Our first hypothesis was an implementation fault, so we checked the two LISI scores against their definitions. Both are a median, taken over cells, of the effective number of categories in a cell’s neighbourhood: studies for iLISI, where many is best, and labels for cLISI, where one is best. A median of that kind can only move if neighbourhoods differ in their composition from one representation to the next.

They do not, and the reason is the corpus. Our labelled cells come from two studies at a three-to-one imbalance, 132,259 against 44,544, and in every representation the typical labelled neighbourhood draws on one study and one family. One study per neighbourhood puts iLISI at its floor of zero. One family per neighbourhood puts cLISI at its ceiling of one. kBET asks the stricter form of the iLISI question and gets the same answer, which is why 0.0400 is the most any representation reaches.

The cLISI result is worth separating from the headline it resembles, because the two are easy to confuse. cLISI says a cell’s neighbours carry its own label, counting all neighbours. Cross-donor cell-family agreement says the same thing after every neighbour from the cell’s own donor has been discarded, which is a far harder test and the one the paper reports. Both saturate here, at 1.0000 and at 0.9023 to 0.9896 across the field, and they saturate for the same reason: cell family is the easy label on this corpus. The agreement between them is a check that the two instruments agree, not a second result. Three of the five batch metrics therefore carry almost no information about these eleven representations, which is the first thing the scorecard tells us.

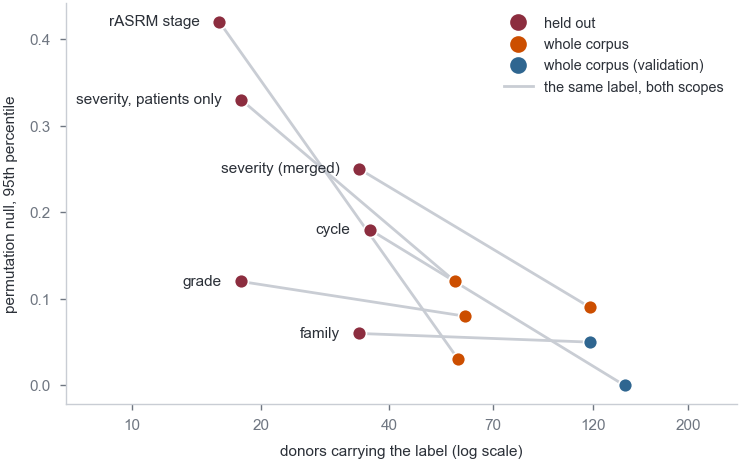

**Supplementary Fig. 9 | Two of scIB’s ten metrics return one value for every representation on this corpus, and the two that spread widest are the pair that penalises a continuous latent.** Each bar is the range one metric spans across the eleven representations of Supplementary Table 4, scored on the 176,803 held-out cells from the two studies that annotated their own, with study as the batch variable. The open circle is ELAJ B_hi_’s own score and the aligned columns give the minimum, the maximum and the range. The dotted line divides scIB’s batch half, above, from its biological half. Integration local inverse Simpson’s index (iLISI) returns 0.0000 for all eleven and cell-type LISI (cLISI) returns 1.0000 for all eleven, so neither can rank anything here; $k$-nearest-neighbour batch effect test (kBET) spans 0.0400 end to end, which is a twentieth of what the adjusted Rand index (ARI) spans at 0.8512 and normalised mutual information (NMI) at 0.7904. ARI and NMI are also the two on which ELAJ B_hi_ scores lowest and second lowest of the eleven, at 0.0498 and 0.0724, and both score a partition rather than a neighbourhood. PCR, principal component regression.

#### This corpus is an edge case for the metrics

To understand the relevance of these metrics to our study, we correlated each of them with donor recovery and menstrual phase, the two axes the paper reports, across all eleven representations. No metric was found to track either one reliably (Table 6, Supplementary Fig. 10). The largest association in either direction is graph connectivity against donor recovery at Spearman $\rho=-0.600$, $P=0.051$, and every other coefficient has $|\rho|\leq0.34$.

The explanation is in how a batch metric is defined. Each of the five takes one declared batch variable and asks whether it has stopped being visible: whether studies mix, whether the study-explained variance has fallen, whether studies separate inside a label. Each is therefore blind by construction to any grouping finer than the one it was handed. A representation that mixed the declared batch perfectly while giving every subgroup inside it a territory of its own would score full marks. The design permits that failure and cannot report it.

In this corpus the finer grouping is the donor, and it is where the problem lives. 254 people sit nested inside eleven studies and each was biopsied once, so menstrual phase, disease status and severity are constant within a person. Anything that separates people therefore separates the biology too, whether or not it has learned any of it. A metric that asks whether studies mix is silent on whether people do, and people are the level at which the confound sits.

That is the gap the paper’s own instruments were built for. Donor recovery asks the question directly, and cross-donor agreement discards every same-donor neighbour before it scores anything, so neither can be answered by giving each person their own region. The consequence for the scorecard is plain: a representation here can do well on every batch metric while memorising its donors, and the representation that recovers donors least well is not the one scIB ranks last.

**Supplementary Table 6 | Each scIB metric against donor recovery and against cross-donor cycle agreement.** Spearman rank correlations across the eleven representations; the two constant metrics have no rank order to correlate.

| metric | half | $\rho$ donor recovery | $P$ | $\rho$ cycle | $P$ |
| --- | --- | --- | --- | --- | --- |
| graph conn. | batch | $-$0.600 | 0.051 | 0.100 | 0.770 |
| iLISI | batch | – | – | – | – |
| kBET | batch | $-$0.265 | 0.431 | $-$0.192 | 0.572 |
| PCR batch | batch | $-$0.336 | 0.312 | 0.091 | 0.790 |
| silhouette batch | batch | $-$0.164 | 0.631 | $-$0.082 | 0.811 |
| ARI | bio | 0.245 | 0.467 | $-$0.136 | 0.689 |
| cLISI | bio | – | – | – | – |
| isolated labels | bio | 0.218 | 0.519 | $-$0.073 | 0.832 |
| NMI | bio | 0.091 | 0.790 | $-$0.155 | 0.650 |
| silhouette bio | bio | 0.228 | 0.501 | 0.118 | 0.729 |

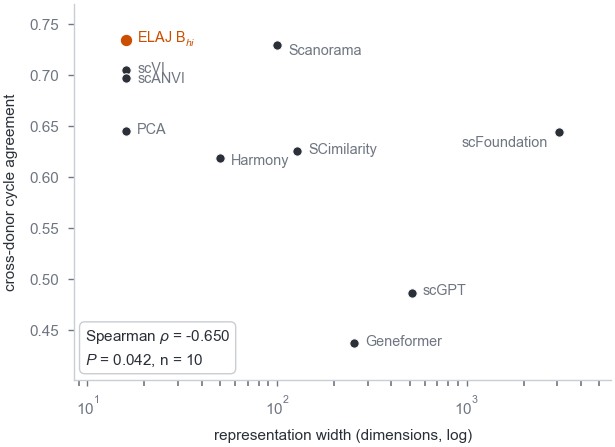

**Supplementary Fig. 10 | Each scIB metric against the two axes the paper reports.** The largest association was found in graph connectivity against donor recovery. All other correlations fell under $|\rho|<0.35$, indicating very weak to negligible correlation. Spearman rank correlations are taken across the eleven representations, so each point is one metric and $n=11$; the largest is $\rho=-0.600$ at $P=0.051$, which does not clear 0.05, and no coefficient in either column does. iLISI and cLISI are absent because a constant has no rank order. On this corpus, therefore, a representation’s scIB score carries no information about either quantity the paper reports.

#### The mismatch of objectives

ARI and NMI run Leiden clustering over a sweep of resolutions and report the best agreement between clusters and the label. On them ELAJ B_hi_ is last of eleven on ARI at 0.0498 and second to last on NMI at 0.0724, behind Geneformer’s 0.0651, while SCimilarity, which is pretrained with supervision on cell type, is first at 0.9010 and 0.8555. Conversely, ELAJ B_hi_ scores 0.9854 on graph connectivity (second to scVI by 0.0001), 0.9820 on cross-donor cell family and 0.9864 on $k$NN cell family.

These contradictory numbers are explained by the mechanism. In ELAJ, each family occupies a connected region and a cell’s neighbours are its own family, but the region does not break into discrete clusters at any resolution the sweep visits. That is because, inside each family the latent is organised along the menstrual cycle (main-text Fig. 4c, Supplementary Note 1). The clustering metric is built to reward a latent that falls into pieces coinciding with the label, so a latent that is continuous within the label scores low on it by construction. This paper being about the cycle is bound to perform worse on such a metric.

The two ELAJ models make that mechanism visible (Supplementary Fig. 11). ELAJ B_lo_, trained with the thirty-fold stronger prior, scores 0.1708 and 0.3364 on ARI and NMI against B_hi_’s 0.0498 and 0.0724. At the same time it scores lower on cross-donor cell family, 0.9565 against 0.9820, and on the cycle, 0.6033 against 0.7346. Across the one coefficient that separates the two, the clustering metrics and the neighbourhood metrics move in opposite directions. On the remaining two biological metrics, isolated labels and the biological silhouette, both models sit inside the field’s range, 0.5145 to 0.7483 and 0.5363 to 0.8060.

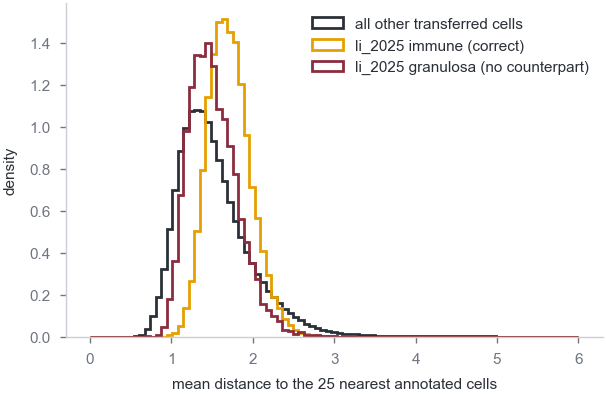

**Supplementary Fig. 11 | One coefficient moves the clustering metrics and the neighbourhood metrics in opposite directions.** The four biological metrics of the scorecard on ELAJ B_hi_ and ELAJ B_lo_, which differ only in the weight on the Kullback–Leibler term, with the median of the nine other representations drawn as a rule. The stronger prior raises ARI from 0.0498 to 0.1708 and NMI from 0.0724 to 0.3364, and over the same step it lowers cross-donor cell family from 0.9820 to 0.9565 and the cycle from 0.7346 to 0.6033. Isolated labels and the biological silhouette barely move. A metric that improves as the biology it is meant to track gets worse is reading the shape of the latent rather than its content, which is the mechanism this note argues for.

#### Conclusion

Overall, on this corpus the battery ranks representations by how sharply they cluster and by how well they mix studies. Neither is the axis on which the confound here sits. On an atlas built from many datasets with cell type as the quantity to conserve, the same battery separates methods as it was designed to. In this paper menstrual phase is the quantity to conserve, whose cyclical nature is incompatible with the metrics.

### Supplementary Note 3 The claims axis, protocol by protocol

Eleven studies were pooled to build this atlas, and ten of them made claims about endometriosis from their own cohorts. None of the ten could test another’s, because no two share donors or a cell vocabulary. Our claims axis asks which of those claims the pooled corpus can settle, and settles the ones it can. In this note we give the ledger of claims, then each test as a protocol with its full table, in the order the tests depend on one another. The label transfer that every composition test rests on is described in the main Methods (*Label transfer*), and its limits under *Beyond two studies the cell families are predictions* in Supplementary Note 5.

#### Ledger of published claims

Table 7 lists every claim that bears on the disease, with the cohort it was made from, the test we applied and the outcome. We took the claims from the papers themselves and not from any review of them. Three kinds of claim fall outside the axis and we list them so the boundary is visible: claims about cell types finer than the four families, which would need a finer transferred vocabulary; claims at the resolution of a single pathway, which our forty-four groups merge (Supplementary Note 5); and claims from the one cohort whose controls are not in the corpus. On the second of those, the constraint is the merge and not the size of what was merged: across the forty-four groups, how many genes a group holds predicts neither what it carries about cell family, Spearman $-0.058$ at $P=0.71$, nor what it carries about the menstrual cycle, $+0.130$ at $P=0.40$. A claim about glycolysis cannot be put to a group that merges glycolysis with fifteen other pathways, and splitting that group into smaller ones would not on its own make it answerable.

**Supplementary Table 7 | Published claims about endometriosis from the corpus studies, and what the pooled corpus does with each.** Donor counts are the cohort the claim was made from and the donors the test here used.

| claim | source, donors | test here, donors | outcome |
| --- | --- | --- | --- |
| eutopic endometrium of patients is transcriptionally altered | duempelmann_2026^5^, 60; tan_2022^11^, 31 | cross-donor disease agreement, 207 donor records | supported: 0.3364, $P=0.005$ |
| composition barely differs between patients and controls once phase is accounted for | duempelmann_2026, 60 | X8, per-donor composition, 194 | supported: no family moves, $P\geq0.24$ |
| severity is a dose: severe disease gives five times the differentially expressed genes of mild | duempelmann_2026, 60 | latent severity among patients, 57; composition among patients, 51 | not recoverable at this donor count, in either readout; a different quantity, not a contradiction |
| macrophages and decidualised stromal cells are the compartments most likely dysregulated | marecko_2024^12^, 58, from GWAS | X12, held-out disease direction within each family, no study step, 85 to 101 | both halves separate, immune 0.7631 and stromal 0.7100; each traces to composition, the cycle and the sample, and with phase removed neither reaches $P<0.05$ |
| prior atlases lack reproducible marker signatures | marecko_2024 | X13, below | not supported on the marker half: 61 to 76 of each family’s top hundred reproduce |
| disease abolishes the cyclical variation of immune composition | lin_2023^13^ (Huang), 13 | X3, cycle agreement by disease, 112; X3b, phase-by-disease interaction on composition, 101 | not supported in either test |
| composition differs between lesion and eutopic tissue | ferrero_2024^14^ (Sarsenova), 4 pairs | X9, per-donor composition by tissue, 151 | one family moves, epithelial 6.6-fold lower, confounded with dissociation; perivascular not resolvable |
| the same cell type differs transcriptionally by tissue site | fonseca_2023^15^, 48 | X14, tissue within a transferred family, 262 | weak residue in stromal and endothelial, $P=0.08$ and $0.10$; tissue is a decoder covariate |
| lesions carry a less differentiated, progenitor-like epithelium | garcia_alonso_2021^16^ (bulk deconvolution); tan_2022, 14 | needs epithelial subtypes | not tested; 58 ectopic donors available |
| four case-against-control findings, two at $P<{10}^{-16}$ | shih_2022^17^, 11 here | none possible | untestable: no controls in the deposited cohort |
| metabolic reprogramming in named pathways; steroid signalling; iron and senescence | ferrero_2024; li_2025^18^ | needs single-pathway resolution | not tested; the groups merge the pathways named |
| perivascular and mural cell findings in three cohorts | duempelmann_2026, tan_2022, ferrero_2024 | needs a finer vocabulary | future work |

#### Menstrual-cycle structure by disease status in the latent

The claim is that in controls the proportions of immune cells vary across the menstrual cycle and in endometriosis that variation disappears^13^, made from thirteen donors. To ask it of the latent, we computed cross-donor cycle agreement separately over control donors and over eutopic donors, and built a permutation null for the difference by reassigning disease status across donors.

We dropped the held-out restriction for this test. The phase head is one linear map from latent position to phase and cannot store which donor had which phase, and training donors scored no higher than held-out ones, 0.6422 against 0.6545. Keeping the restriction would have cost two thirds of the donors for nothing.

Over 112 donors the control excess is 0.6825 and the eutopic 0.7474, a difference of $-0.0650$ against a null spanning $-0.1802$ to $+0.1949$, $P=0.505$ (Tables 8 and 9). The claim predicts a positive difference. The measured one is small and negative, and the null is narrow enough that a difference of the size claimed would have been seen. Phase labels come from three studies, so this is a three-cohort result and not a corpus-wide one.

**Supplementary Table 8 | Cross-donor cycle agreement among control donors and among eutopic donors.**

| donors | n | cells | phases | agreement | chance | excess |
| --- | --- | --- | --- | --- | --- | --- |
| control | 61 | 307,040 | 8 | 0.7600 | 0.2443 | 0.6825 |
| eutopic | 51 | 318,936 | 6 | 0.8052 | 0.2288 | 0.7474 |

**Supplementary Table 9 | The difference between the two groups and its permutation null.**

| quantity | value |
| --- | --- |
| control minus eutopic, excess | $-$0.0650 |
| null mean | 0.0018 |
| null s.d. | 0.0961 |
| null 95% interval | $-$0.1802 to 0.1949 |
| two-sided $P$ | 0.505 |
| permutations | 2,000 |

#### Menstrual-cycle variation in composition by disease status

The claim is about proportions and not about latent geometry, so our second test uses no model output. For each of 101 donors carrying a family label, a phase and a disease status, we fitted the immune share of cells as $logit(\text{share})\sim\text{study}+\text{phase}+\text{disease}+\text{phase}\times\text{disease}$. The interaction term is the claim written as arithmetic. Our null permutes disease status across donors within study, keeping each donor’s phase and composition together, 5,000 times.

The interaction $F$ is 0.263 against a null whose 95th percentile is 3.061, $P=0.762$ (Table 10). Thus the two tests use different instruments, one the representation and one a headcount, and they agree. The second cannot be attributed to anything the model does.

**Supplementary Table 10 | The phase-by-disease interaction on immune composition**, 101 donors, study as a covariate.

| quantity | value |
| --- | --- |
| donors | 101 |
| interaction $F$, phase $\times$ disease | 0.263 |
| null mean $F$ | 0.996 |
| null 95th percentile | 3.061 |
| $P$ | 0.762 |
| permutations | 5,000 |

#### Composition of lesion and eutopic endometrium

The claim is that perivascular, endothelial and immune cells form a larger share of lesions and stromal cells a smaller one^14^, from four paired samples. For each of 151 donors we computed the share of each family over the transferred and annotated labels together, then tested eutopic endometrium against lesion tissue after study, with a permutation null of 5,000 reassignments within study. One caution about the shape of that test: the four shares sum to one and we named the families in advance, so these are not four independent attempts.

One family moves. The epithelial share falls from 0.147 in eutopic endometrium to 0.022 in lesion tissue, 6.6-fold, $F=20.9$, $P<0.0001$, and immune, endothelial and stromal do not clear (Table 11, Supplementary Fig. 12). The direction agrees with the claim. However, the source names the confound: epithelial cells are lost when fibrous lesion tissue is dissociated, and nothing in the corpus separates that from biology. The label absorption of Supplementary Note 5 would push the epithelial share in lesions up and not down, so it does not manufacture this result. Perivascular cells are not one of our four families, so the claim’s central compartment stays out of reach.

**Supplementary Table 11 | Per-donor cell-family share, eutopic endometrium against lesion tissue**, 151 donors.

| family | mean share, eutopic | mean share, ectopic | $F$ | $P$ |
| --- | --- | --- | --- | --- |
| stromal | 0.584 | 0.496 | 0.044 | 0.8180 |
| epithelial | 0.147 | 0.022 | 20.895 | $<$ 0.0001 |
| endothelial | 0.039 | 0.080 | 0.208 | 0.7002 |
| immune | 0.230 | 0.401 | 2.864 | 0.1194 |

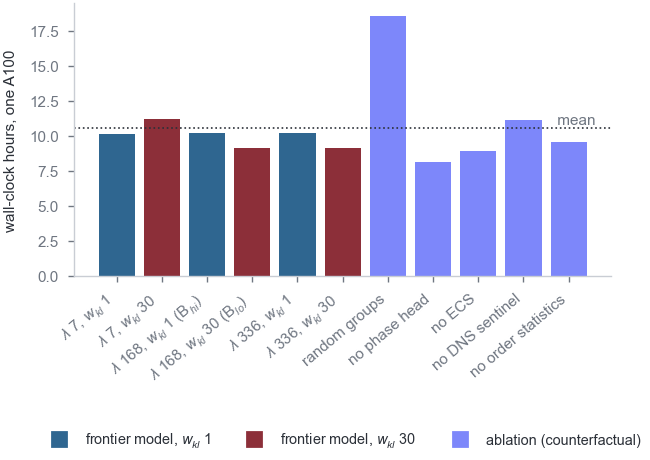

**Supplementary Fig. 12 | One family of four separates lesion tissue from eutopic endometrium, and it is the one the source study names a dissociation artefact.** Each donor’s share of each cell family over the transferred and annotated labels together, eutopic endometrium against lesion tissue, 151 donors, bars at the medians. The epithelial share falls from a mean of 0.147 to 0.022, a 6.6-fold drop at $F=20.9$ and $P<0.0001$ after study. Stromal, endothelial and immune do not clear, at $P=0.8180$, 0.7002 and 0.1194, although the immune mean nearly doubles from 0.230 to 0.401. The four shares sum to one and the families were named in advance, so these are not four independent attempts. Perivascular cells, the compartment the claim is actually about, are not one of the four families and stay out of reach.

#### Severity among patients

The claim is that severity acts as a dose, with severe disease giving five times the differentially expressed genes of mild disease^5^, from 60 donors. Two studies in the corpus record how severe each patient’s disease is, and they record it in different vocabularies. In marecko_2024, severity is the stage of the revised American Society for Reproductive Medicine (rASRM) classification^1^, which scores the number, depth and adhesion of lesions found at surgery into stages I to IV, with controls coded 0. In duempelmann_2026, each patient is graded mild or severe and controls are recorded separately. No other study in the corpus records severity.

We placed both vocabularies on one three-level scale. Controls from either study were assigned to *control*. Stages I and II, which the rASRM classification names minimal and mild disease, were assigned to *mild* together with the mild grade, and stages III and IV, moderate and severe disease, to *severe* together with the severe grade. Each cell takes its value from one source field, because each study supplies only one of the two, so no cell required the vocabularies to be reconciled against each other. The merged scale covers 641,024 cells from 118 donors: 61 controls, 29 patients with mild disease and 28 with severe disease.

A contrast that includes controls is partly a test of disease status, which the latent separates (main text). We therefore also used the same scale with controls removed, which leaves 333,984 cells from 57 patients. A single implementation of the mapping is shared by all analyses and figures in the paper, and all three forms are given per donor in Supplementary Data 3. Overall, severity is assessed in three forms: merged with controls, merged among patients only, and in each study’s own vocabulary.

We tested the claim among patients on both readouts. In the latent, cross-donor agreement for mild against severe disease was 0.0744, short of its permutation null at $P=0.129$ over 57 donors. In composition, each family’s share was computed for the 51 patients with at least 200 cells and compared between low and high severity after study, with 5,000 reassignments of severity among donors within study. No family differed, the closest being endothelial cells at $P=0.1624$ (Table 12). Severity is therefore not recoverable at this donor count in either readout. Neither readout is differential expression, the measure the source used.

**Supplementary Table 12 | Cell-family composition does not track surgical severity.** Patients only, 51 donors with at least 200 cells; low severity is mild or rASRM stage I–II and high is severe or stage III–IV. Shares are over the transferred and annotated family labels; the means are raw donor shares. $F$ is for the severity term over a model with study alone, fitted to the log-odds of each donor’s share, and P is from 5,000 reassignments of severity among donors within study.

| family | mean share, low | mean share, high | $F$ | *P* |
| --- | --- | --- | --- | --- |
| immune | 0.0911 | 0.0314 | 1.620 | 0.2092 |
| stromal | 0.7024 | 0.7907 | 0.002 | 0.9696 |
| epithelial | 0.1780 | 0.1498 | 0.012 | 0.9130 |
| endothelial | 0.0285 | 0.0281 | 2.038 | 0.1624 |

#### Disease direction within each cell family

The claim is that macrophages and decidualised stromal cells are the compartments most likely dysregulated in endometriosis, derived by integrating an atlas with the largest endometriosis GWAS^12^. To test it we looked for a direction in the latent separating control donors from eutopic donors, fitting on 70% of donors and scoring by AUC on the remaining 30%, repeated over 400 donor-level splits with a shuffled-label null. We centred study out and used donors rather than cells as the units.

Inside each family, with the studies’ own labels and no study step anywhere, a direction appears in three of the four: immune cells at an AUC of 0.7631 ($P=0.015$, 94 donors), endothelial at 0.7582 ($P=0.010$, 85) and stromal at 0.7100 ($P=0.028$, 101); epithelial reaches 0.6673 ($P=0.063$, 98). Each traces to a source other than disease. Patients’ samples carry more stromal RNA in every non-stromal family, 2.07-fold in immune, 1.92 in epithelial and 1.71 in endothelial cells, and in the stroma’s own identity genes as much as in collagens, so the sample differs rather than one cell type. Removing each cell’s stromal-RNA score from its latent leaves the immune direction at 0.7385 ($P=0.015$) and the stromal one at 0.6911 ($P=0.030$), and takes the endothelial one to 0.5944. What remains in immune cells is the balance of myeloid against lymphoid cells, which a donor’s position tracks at a rank correlation of 0.96. What remains in stromal cells is sequencing depth, at 0.69, with ribosomal transcripts on the control side. Both follow menstrual phase, across which patients and controls were not sampled evenly, and with phase removed they reach 0.6797 ($P=0.080$) and 0.6778 ($P=0.070$).

Globally, with study centred, no single direction separates the 207 donor records: 0.5360 against a shuffled 0.4820 (Table 13). Tables 14 and 15 and Supplementary Figs 13 and 14 give the per-family test with study centred, on the studies’ labels and on the transferred labels. Neither result contradicts our cross-donor disease figure, which is local. A cell’s neighbours from other donors can share its label without any single axis separating the donors.

**Supplementary Table 13 | The global control-against-case direction**, fitted and scored across donor-level splits.

| quantity | value |
| --- | --- |
| donor records | 207 |
| held-out AUC, global direction | 0.5360 |
| shuffled-label AUC | 0.4820 |
| share of shuffles above observed | 0.28 |
| cosine stability of the direction across splits | 0.8526 |

**Supplementary Table 14 | The disease direction within each family, studies’ own labels**, 118 donors. Interval is the 2.5th to 97.5th percentile over 400 splits.

| compartment | donors | ctl / case | held-out AUC | 95% interval | shuffled AUC | $P$ |
| --- | --- | --- | --- | --- | --- | --- |
| all families, pooled | 114 | 60 / 54 | 0.6048 | 0.454 to 0.750 | 0.5028 | 0.155 |
| stromal | 101 | 54 / 47 | 0.5920 | 0.437 to 0.753 | 0.4986 | 0.175 |
| epithelial | 98 | 51 / 47 | 0.4663 | 0.304 to 0.632 | 0.4898 | 0.590 |
| immune | 94 | 50 / 44 | 0.7084 | 0.566 to 0.856 | 0.4806 | 0.015 |
| endothelial | 85 | 43 / 42 | 0.6818 | 0.523 to 0.827 | 0.4864 | 0.050 |

**Supplementary Table 15 | The same test over 207 donor records with transferred labels.**

| compartment | donors | ctl / case | held-out AUC | 95% interval | shuffled AUC | $P$ |
| --- | --- | --- | --- | --- | --- | --- |
| all families, pooled | 202 | 106 / 96 | 0.5176 | 0.411 to 0.624 | 0.4710 | 0.268 |
| stromal | 175 | 86 / 89 | 0.4921 | 0.379 to 0.610 | 0.4804 | 0.445 |
| epithelial | 176 | 93 / 83 | 0.4701 | 0.338 to 0.581 | 0.4780 | 0.535 |
| immune | 162 | 76 / 86 | 0.5960 | 0.471 to 0.711 | 0.4821 | 0.072 |
| endothelial | 134 | 65 / 69 | 0.5947 | 0.481 to 0.709 | 0.4782 | 0.102 |

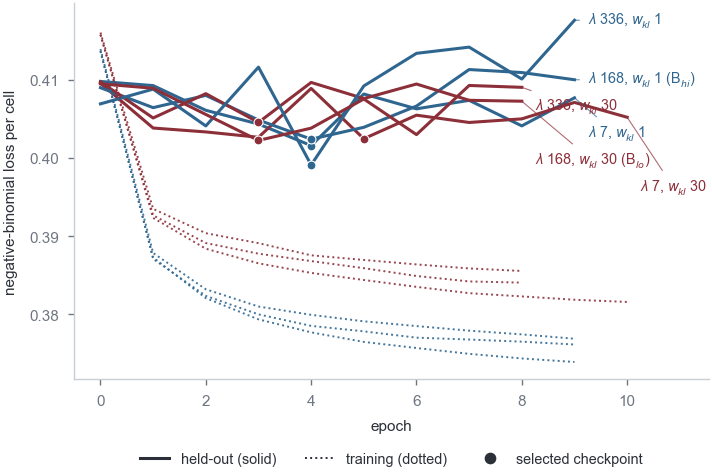

**Supplementary Fig. 13 | Pooling the four families destroys a disease direction that is legible inside the immune compartment alone.** Held-out area under the receiver operating characteristic curve (AUC) for a direction separating control from eutopic endometrium, fitted within each cell family and over all four pooled, using only the two studies that annotated their own cells. Circles are the held-out AUC with its 95% interval; the dark tick is the same procedure on shuffled labels; rows that do not clear their null are greyed and badged ns, and the aligned columns give every value including the donor count. Immune reaches 0.7084 against a shuffled 0.4806 at $P=0.015$ over 94 donors. Pooling the families falls to 0.6048 at $P=0.155$ over a larger 114, so the loss is not a loss of donors, and epithelial cells carry nothing at 0.4663. Endothelial sits at exactly $P=0.050$, which is why this figure prints every $P$ rather than replacing it with a badge.

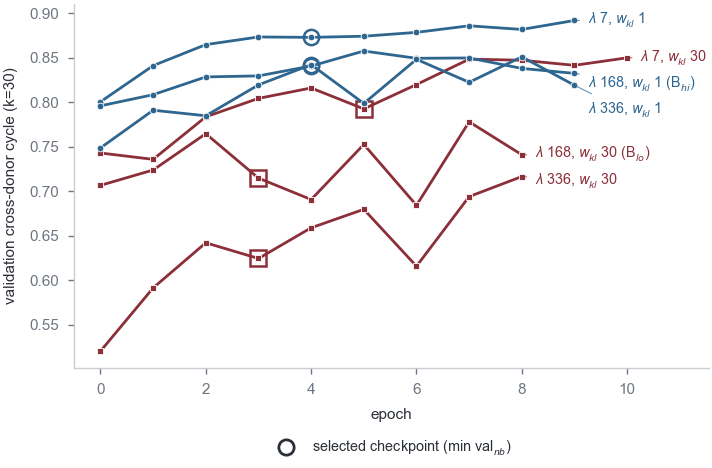

**Supplementary Fig. 14 | The same test over nearly twice the donors, on transferred labels, and nothing clears its null.** Layout and procedure as in Supplementary Fig. 13, run over 207 donor records whose cell families come from the nearest-neighbour transfer rather than from a study’s own annotation. Immune remains the strongest compartment and keeps its sign, 0.5960 against a shuffled 0.4821 at $P=0.072$ over 162 donors, but it does not strengthen with scale, and the pooled contrast falls to 0.5176. Two explanations are not separable here: transferred labels add noise, or the nine added studies are heterogeneous in ways the two annotated ones are not. Neither this figure nor Supplementary Fig. 13 should be quoted alone.

#### Genes carried by the immune disease direction

To read the immune direction as genes, we decoded all 29,355 labelled immune cells with their own covariates, moved each cell’s latent along the direction, and recorded the change in every decoded gene (Supplementary Note 9). We ranked the 8,436 genes that immune cells express at 0.1 or more per 10,000 reads. The ranking uses the study-centred direction, on which the measured-count test below was fixed before it ran; the direction with no study step decodes to the same ranking, at a rank correlation of 0.95 with 13 of the top fifteen shared.

Table 16 gives the fifteen genes that move most towards disease and Table 17 the fifteen that move most towards control; Supplementary Fig. 15 draws the whole ranking. The disease end is macrophage transcripts, complement (C1QA, C1QB, C1QC), resident and scavenger markers (F13A1, CD163, LYVE1, STAB1) and lipid-handling genes (GPNMB, TREM2). The control end is T and NK cell transcripts, XCL1, KLRB1, IFNG, CD3D and KLRD1. This is the balance of the previous subsection read as genes: it names which immune cells are more common in patients rather than how any one cell has changed. Of the prior atlas’s gene-level predictions, IGF1 rising in macrophages is the one about this compartment, and it ranks 54th of 8,436 towards disease^12^.

We tested the fifteen disease-end genes in the measured counts under a rule fixed before the data existed: the donors’ immune pseudobulk, patients against controls, at least 11 of 15 higher and a sign-test $P<0.05$ in studies the direction never saw, with immune cells chosen by measured PTPRC rather than by any label made in the latent. In the two annotated cohorts, 14 of the 15 are higher in patients (sign test $P=0.0005$, 94 donors). In the held-out studies with both patients and controls, lin_2023 and tan_2022, 5 of 15 are, over 25 donors ($P=0.94$), and the rule returns not supported. From this test alone we cannot tell whether the pattern is specific to those two cohorts or whether 25 donors is too few to see it.

Two external resources bear on the ranking. Genes the Open Targets Platform^19^ associates with endometriosis at a score of 0.1 or more rank towards the disease end (one-sided Mann-Whitney $P=0.0058$; 11 of 141 in our top 5%, against 7.1 expected). In EndometDB, 62 patient against 38 control endometria^20^, no gene differs at FDR 0.05, and our ranking is weakly related to its patient-control statistic (Spearman $\rho=0.055$; $-0.124$ in untreated patients). A bulk cohort measures how many immune cells a sample holds, not their state, so it can neither confirm nor refute a direction inside the immune compartment.

**Supplementary Table 16 | The fifteen genes moving most towards disease along the immune direction.**

| rank | gene | shift towards disease | immune cells, per 10,000 reads | Open Targets |
| --- | --- | --- | --- | --- |
| 1 | F13A1 | 0.8716 | 1.69 | – |
| 2 | C1QC | 0.7900 | 17.95 | – |
| 3 | C1QB | 0.7813 | 15.01 | 0.004 |
| 4 | GPNMB | 0.7573 | 3.25 | 0.364 |
| 5 | C1QA | 0.7538 | 17.77 | 0.002 |
| 6 | SIGLEC1 | 0.7528 | 0.59 | 0.024 |
| 7 | FN1 | 0.7325 | 10.77 | 0.387 |
| 8 | NRG1 | 0.7223 | 0.10 | 0.013 |
| 9 | CD163 | 0.6761 | 3.29 | 0.078 |
| 10 | TREM2 | 0.6732 | 1.59 | 0.003 |
| 11 | STAB1 | 0.6661 | 2.00 | – |
| 12 | RNASE1 | 0.6497 | 10.17 | 0.003 |
| 13 | RNASE2 | 0.6349 | 0.29 | – |
| 14 | ANPEP | 0.6254 | 0.78 | 0.010 |
| 15 | LYVE1 | 0.6183 | 0.69 | 0.005 |

**Supplementary Table 17 | The fifteen genes moving most towards control along the same direction.**

| rank | gene | shift towards control | immune cells, per 10,000 reads | Open Targets |
| --- | --- | --- | --- | --- |
| 1 | XCL1 | 0.7494 | 3.78 | 0.011 |
| 2 | KLRB1 | 0.7179 | 3.20 | 0.010 |
| 3 | IFNG | 0.7135 | 1.10 | 0.055 |
| 4 | XCL2 | 0.7026 | 4.27 | – |
| 5 | CD3D | 0.6824 | 1.56 | – |
| 6 | KIR2DL4 | 0.6734 | 0.28 | 0.010 |
| 7 | CTSW | 0.6653 | 3.86 | – |
| 8 | KLRD1 | 0.6630 | 1.64 | 0.039 |
| 9 | TRBC1 | 0.6576 | 1.69 | – |
| 10 | CD7 | 0.6497 | 3.54 | – |
| 11 | CD3E | 0.6456 | 1.92 | 0.004 |
| 12 | KLRK1 | 0.6344 | 0.94 | 0.028 |
| 13 | TRAT1 | 0.6331 | 0.15 | – |
| 14 | GZMM | 0.6145 | 0.92 | – |
| 15 | CD8B | 0.6130 | 0.30 | – |

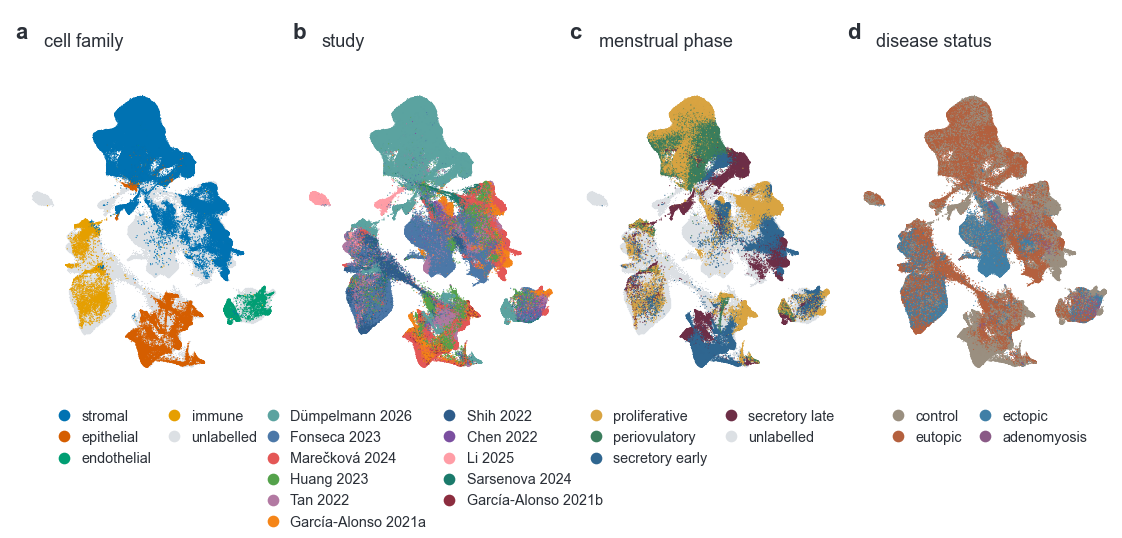

**Supplementary Fig. 15 | The decoder’s response is flat across fourteen thousand genes and turns hard at both ends, and only one of those ends replicates externally.** All 15,496 genes ranked by the decoder’s response to the immune disease direction, with the top fifteen and bottom fifteen marked. Colour at the disease end separates the four genes on an external cohort’s 66-gene upregulated list, SERPINB2, MMP27, LRRC15 and INHBA, from the four with no prior endometriosis report in the eleven pooled studies, the Open Targets Platform or PubMed, SIGLEC7, ADAMDEC1, ALPK2 and KCNH1. The gene names are in Tables 16 and 17 and are not repeated here. Four hits from fifteen draws out of 15,496 against a 66-gene list carries a hypergeometric $P=3.95\times{10}^{-7}$; the control end of the same ranking, drawn the same way against the same list, returns none.

#### Tissue site within a cell family

The claim is that the same cell type is transcriptionally different depending on the tissue it sits in^15^. Tissue is a decoder covariate, which conditions the test rather than invalidating it. Conditioning the decoder on tissue removes the latent’s obligation to encode it, so tissue structure that survives in the latent is structure the model had every reason to discard. Within each transferred family we scored (donor, tissue) units for endometrium against lesion tissue after study, 262 donors, with donor-level splits and a shuffled null.

Most tissue structure is gone. What remains sits in stromal and endothelial cells, AUC 0.6226 at $P=0.077$ and 0.6175 at 0.095, with immune and epithelial at chance (Table 18, Tissue is near-perfectly confounded with disease status here, since ovary and peritoneum are almost all ectopic donors. This is therefore the latent-level companion to the lesion composition test above and not an independent axis, and neither family clears 0.05.

**Supplementary Table 18 | Endometrium against lesion tissue within each transferred family**, 262 donors.

| family | (donor, tissue) units | endometrium | lesion | AUC | shuffled AUC | $P$ |
| --- | --- | --- | --- | --- | --- | --- |
| stromal | 229 | 171 | 58 | 0.6226 | 0.4946 | 0.077 |
| epithelial | 194 | 173 | 21 | 0.5222 | 0.4936 | 0.401 |
| endothelial | 175 | 131 | 44 | 0.6175 | 0.4935 | 0.095 |
| immune | 215 | 158 | 57 | 0.5618 | 0.5019 | 0.240 |

#### Reproducibility of marker signatures across studies

The largest prior atlas of the endometrium states that earlier atlases lack reproducible marker gene signatures, consensus annotation, and even cycle coverage^12^. We can test the marker half of that claim here and in no single cohort, because testing it needs independently annotated cohorts measured on one gene space, which is what the pooled corpus is. It is also the one test in this axis that uses the count matrices and the studies’ own annotations and never touches the model, so it is a statement about the corpus and not about ELAJ.

Two studies annotated their own cells at the family level, duempelmann_2026 with 132,259 held-out cells and marecko_2024 with 44,544, each labelling stromal, epithelial, endothelial and immune. Within each study and for each family, we derived a one-against-rest signature over every gene that study measured: the standardised mean difference, on log-transformed counts per ten thousand, between the family’s cells and the rest of that study’s cells. The statistic is deterministic, runs in two sparse passes, and is monotone in the $t$-statistic a marker ranking would use. We used the two studies’ own labels and not the transferred ones, because a signature derived from a transferred label is a reading of a prediction, and agreement between two such signatures would partly measure whether the transfer was consistent rather than whether the biology is.

Specifically, we restricted every comparison to the 13,034 genes both panels measured. A study’s panel does not measure every gene in the vocabulary, and an unmeasured gene arrives as a structural zero. Compared without the restriction, a gene absent from one panel reads as a confident non-marker there rather than as unknown, which would depress every agreement by an amount that depends on how different the two panels are. We then scored agreement two ways per family: the number of genes shared between the two studies’ top hundred, and the Spearman rank correlation between the two signatures over all 13,034 genes. Our null shuffles family labels within each study, keeping each study’s family proportions, and reruns the whole comparison twenty times. The overlap of two top-hundred lists has a floor set by the list length and the gene count, and the null is what measures that floor.

The two cohorts rank the same genes at the top for every family, sharing 61 to 76 of each other’s top hundred at rank correlations from 0.7129 to 0.8256, where twenty within-study label shuffles never share more than three genes and never leave the interval $-0.048$ to $+0.067$ (Table 19, Supplementary Fig. 16). Two cohorts that sequenced different people, in different laboratories, on different platforms, and annotated their cells independently, agree on what marks a family once they are read on one gene space. On the marker half of the claim, the signatures reproduce.

**Supplementary Table 19 |** **Agreement between the two cohorts’ per-family marker signatures, against twenty within-study label shuffles.** Jaccard is the top-hundred overlap over the union of the two lists.

| family | shared genes | top-100 overlap | Jaccard | Spearman $\rho$ | null max overlap | null $\rho$ range (20 shuffles) |
| --- | --- | --- | --- | --- | --- | --- |
| stromal | 13034 | 76 | 0.613 | 0.8256 | 2 | $-$0.036 to +0.046 |
| epithelial | 13034 | 69 | 0.527 | 0.8121 | 3 | $-$0.032 to +0.048 |
| endothelial | 13034 | 69 | 0.527 | 0.7129 | 3 | $-$0.043 to +0.067 |
| immune | 13034 | 61 | 0.439 | 0.8053 | 2 | $-$0.048 to +0.042 |

Three bounds attach to it. It is one pair of cohorts, because only two studies in the corpus annotated their own cells. It is four families, because that is the vocabulary the two share, so whether finer cell types reproduce as well is not answered here and would need the finer vocabularies reconciled first. In addition, the restriction to jointly measured genes is what makes the comparison fair and it is also a choice: a reader who compares the two cohorts on each study’s full panel will find lower agreement, and that difference is the panels and not the biology. The other half of the complaint, cycle coverage, applies to this corpus, since our phase labels come from three studies and a cycle day from one. We quote the corpus against the claim with that half conceded.

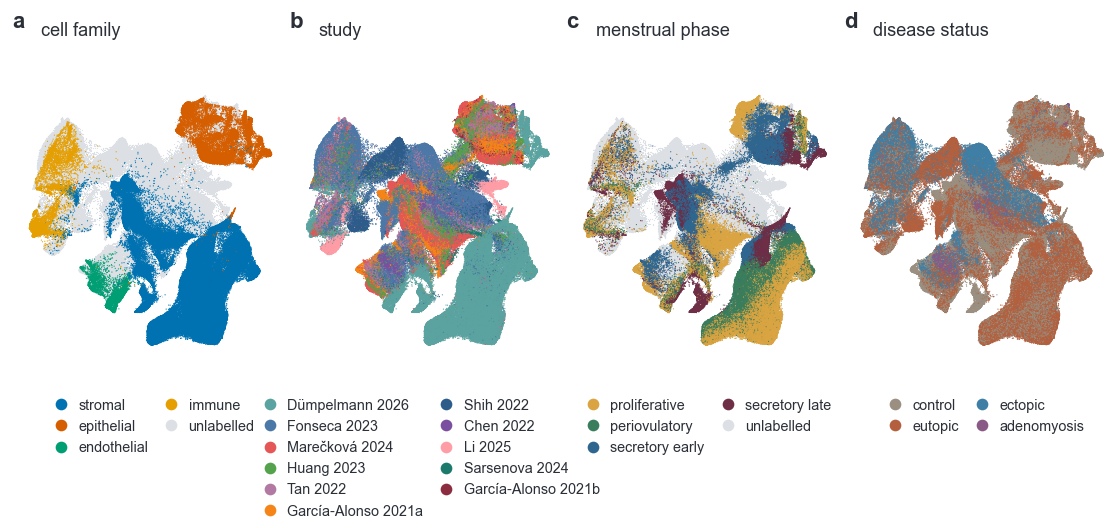

**Supplementary Fig. 16 | The two cohorts’ marker signatures agree far outside anything label shuffling produces.** Each row is one cell family; coloured points are the observed agreement between duempelmann_2026 and marecko_2024, grey points the twenty within-study label shuffles. **a**, Genes shared between the two studies’ top hundred: 76 stromal, 69 epithelial, 69 endothelial and 61 immune, against a shuffled maximum of three in any family. **b**, Spearman rank correlation between the two signatures over the 13,034 genes both panels measure: 0.8256, 0.8121, 0.7129 and 0.8053, against a shuffled range of $-0.048$ to $+0.067$. The shuffles keep each study’s family proportions and rerun the whole comparison, so they measure the floor that list length and gene count impose rather than chance alone. Neither panel is a near miss: no family’s observed value is within an order of magnitude of its own null.

#### Summary of the claims axis

Overall, of the twelve claims in the ledger we could test eight. One was supported at three times the donor count that produced it: composition not differing between patients and controls. Two were not supported, the cycle being flattened by disease, tested two ways, and the marker-signature complaint of the largest prior atlas. One was supported in direction and is confounded in this corpus, the epithelial depletion in lesions. Four were not recoverable at this donor count rather than refuted: the severity dose, both halves of the compartment prediction, which separate patients only through composition, the cycle and the sample, and the tissue effect within a family. The remaining four need either a finer cell vocabulary, a finer pathway vocabulary, or controls the deposited cohort does not contain. Every one of those eight tests was impossible in any single cohort of the corpus, and performing them is the function this atlas exists for.

### Supplementary Note 4 The ablations

We made five single-key changes against the reported model, retrained each from scratch under the protocol of Supplementary Note 1, and scored each on the same held-out cells. The main text gives each its result. In this note we give the mechanism behind each, the training record that shows it and the latent it produced. Tables 20 and 21 carry all five on every axis, with the change against the base beside each value. One rule governed all five and a test in the repository enforces it: each configuration differs from the base on exactly one declared key. A configuration that needs two keys is one whose question is confounded, and we retired one such configuration before running it.

**Supplementary Table 20 |** **The five ablations on the biological axes, with the change against the base in parentheses.** Held-out split, same protocol as Table 1.

| arm | cycle | family | cell type | disease | severity |
| --- | --- | --- | --- | --- | --- |
| ELAJ B_hi_ (base) | 0.7346 | 0.9820 | 0.4964 | 0.3364 | 0.1157 |
| random gene grouping | 0.6780 ($-$0.0566) | 0.9606 ($-$0.0214) | 0.4889 ($-$0.0075) | 0.2698 ($-$0.0666) | 0.0572 ($-$0.0585) |
| no phase head | 0.4812 ($-$0.2534) | 0.9794 ($-$0.0026) | 0.4536 ($-$0.0428) | 0.3170 ($-$0.0194) | 0.1429 (+0.0272) |
| no ECS | 0.7397 (+0.0051) | 0.9837 (+0.0017) | 0.4994 (+0.0030) | 0.3638 (+0.0274) | 0.1232 (+0.0075) |
| no DNS sentinel | 0.7308 ($-$0.0038) | 0.9816 ($-$0.0004) | 0.4944 ($-$0.0020) | 0.3615 (+0.0251) | 0.1047 ($-$0.0110) |
| no order statistics | 0.6384 ($-$0.0962) | 0.9798 ($-$0.0022) | 0.4826 ($-$0.0138) | 0.3225 ($-$0.0139) | 0.1158 (+0.0001) |

**Supplementary Table 21 | The five ablations on rASRM stage, grade and the two cost axes.** Donor recovery and study separation are lower-is-better.

| arm | stage | grade | donor | study sep. |
| --- | --- | --- | --- | --- |
| ELAJ B_hi_ (base) | 0.1313 | $-$0.0414 | 0.5188 | 0.7613 |
| random gene grouping | 0.1161 ($-$0.0152) | $-$0.0723 ($-$0.0309) | 0.5323 (+0.0135) | 0.7701 (+0.0088) |
| no phase head | 0.1535 (+0.0222) | $-$0.0227 (+0.0187) | 0.3754 ($-$0.1434) | 0.6523 ($-$0.1090) |
| no ECS | 0.2190 (+0.0877) | $-$0.0438 ($-$0.0024) | 0.5520 (+0.0332) | 0.8340 (+0.0727) |
| no DNS sentinel | 0.0799 ($-$0.0514) | $-$0.0549 ($-$0.0135) | 0.5207 (+0.0019) | 0.7818 (+0.0205) |
| no order statistics | 0.0918 ($-$0.0395) | $-$0.0358 (+0.0056) | 0.4943 ($-$0.0245) | 0.7600 ($-$0.0013) |

**Supplementary Table 22 | The training record of each ablation.** Reconstruction loss at the selected checkpoint and at the last epoch run; reliance is the decoder’s dependence on the latent relative to its dependence on the provenance covariates it is handed, in nats per gene, at the selected checkpoint.

| arm | epochs | best | train${}_{nb}$ | val${}_{nb}$ | train${}_{nb}$ last | val${}_{nb}$ last | reliance |
| --- | --- | --- | --- | --- | --- | --- | --- |
| ELAJ B_hi_ (base) | 10 | 4 | 0.3785 | 0.4024 | 0.3762 | 0.4100 | 7.46 |
| random gene grouping | 18 | 12 | 0.3756 | 0.3911 | 0.3748 | 0.3919 | 2.43 |
| no phase head | 8 | 0 | 0.4140 | 0.4083 | 0.3772 | 0.4256 | 7.87 |
| no ECS | 10 | 4 | 0.3789 | 0.4004 | 0.3761 | 0.4146 | 8.33 |
| no DNS sentinel | 11 | 5 | 0.3777 | 0.4005 | 0.3758 | 0.4164 | 5.48 |
| no order statistics | 10 | 4 | 0.3791 | 0.3979 | 0.3760 | 0.4043 | 5.01 |

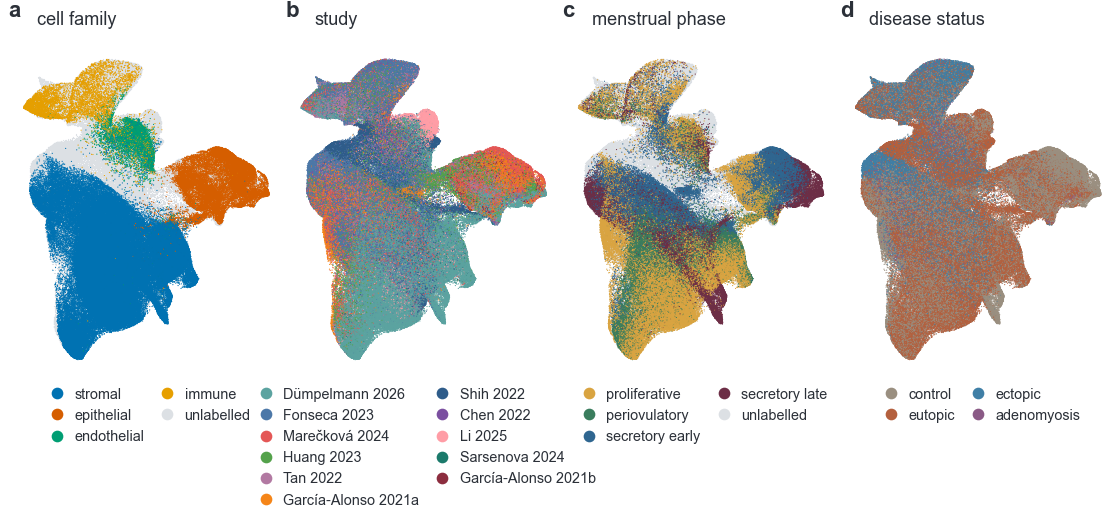

**Supplementary Fig. 17 | Two of the five ablations move the model along the trade-off and three move it off the line.** Each arrow runs from ELAJ B_hi_ to one single-key counterfactual of it, on the two axes the frontier is drawn on: donor recovery, where lower is better, against cross-donor cycle agreement. Nothing else is plotted, so the length and direction of an arrow is the whole figure. Removing the elastic cell similarity term moves up and to the right, improving the cycle to 0.7397 and worsening donor recovery to 0.5520, which is the signature of sliding along a trade-off. Removing the phase head, the pathway grouping or the order statistics moves down: the cycle falls to 0.4812, 0.6780 and 0.6384 without the cost axes paying for it. Removing the sentinel for unmeasured genes barely moves at all on these two axes, which is a limit of neighbourhood metrics rather than evidence that the component does nothing, and Supplementary Fig. 24 shows what the scalars miss.

#### Random gene grouping

To test whether the pathway partition carries biology or only cost, we reassigned every gene to a random group, holding group sizes, each gene’s position, parameter count, attention cost and effective gene space exactly as in the base. We then scored the result on every axis and read its training curves.

It trained for eighteen epochs, the longest run in the project, selected epoch 12, and reached the best held-out reconstruction of any model including the base, 0.3911 against 0.4024 (Table 22, Supplementary Fig. 18). Its training and held-out curves descend together with the smallest and most stable gap of the six, and a reader shown that curve alone would call it the best-regularised model here. Every biological axis fell with it: the cycle by 0.0566, cell family by 0.0214, disease by 0.0666 and merged severity by 0.0585, the largest biological losses of any ablation on three of the four.

The decoder’s reliance on the latent relative to the covariates fell from 7.46 to 2.43 (Supplementary Fig. 20). With the pathway structure gone the decoder found a cheaper route to the counts through provenance, which is why it reconstructs better and encodes less. What is lost is the partition and not the budget: the ablation holds group sizes, each gene’s position, parameter count, attention cost and effective gene space exactly as in the base, and across the 44 groups of the base a group’s size predicts neither what it carries about cell family, Spearman $-0.058$ at $P=0.71$, nor what it carries about the cycle, $+0.130$ at $P=0.40$. A group is informative because of which genes share it, not how many do. Thus the inductive-bias claim of the paper is demonstrated here rather than asserted, and this is also why we do not treat reconstruction loss as a model-selection criterion for a representation. Supplementary Fig. 21 shows the latent by family, study, phase and disease status. The family regions remain, which is consistent with cell family being saturated across every representation in Table 1, and the disease metric records what the picture alone cannot.

#### The phase head

To separate the contribution of the supervised head from that of the architecture, we set its weight to zero and retrained. Removing it left cross-donor cycle agreement at 0.4812 against 0.7346. Both values are already chance-corrected, so the split is their ratio: 65.5% of the signal survives the head’s removal and the head accounts for 34.5%. Cell family moved by 0.0026, so this is not a broken model reporting a broken number.

The training record says more than the scalar (Supplementary Figs. 18 and 19). Without the head, held-out reconstruction loss is lowest at epoch 0, 0.4083, and rises at every epoch after, to 0.4256 at epoch 7, while training loss falls from 0.4140 to 0.3772. The base turns at epoch 4. Over the shared epochs the two training losses stay within 0.0009 of each other, so the head costs nothing in fit. Checkpoint selection therefore returned the head-free model at epoch 0, before its structure had arrived: its per-epoch validation cycle agreement climbs from 0.4977 at the selected checkpoint to 0.7488 at epoch 4.

One number from this run should not be quoted. Donor recovery and study separation read 0.1203 and 0.1021 better than the base at the two selected checkpoints, and 0.0327 and 0.0010 better at epoch 7, the last epoch both runs reached. An under-converged latent is donor-blind because it has encoded little of anything. Overall, what the head does on this record is hold the gap between training and held-out loss closed from the first epoch, which reaches well beyond the one label it supervises. Supplementary Fig. 22 shows the selected checkpoint’s latent beside the base’s (main-text Fig. 4); the phase panel is the one to compare.

#### Elastic cell similarity

To ask what the largest weight in the objective buys, we disabled the elastic cell similarity term and retrained. Every axis moved in one direction: the cycle $+0.0051$, cell family $+0.0017$, disease $+0.0274$, and against them donor recovery $+0.0332$ and study separation $+0.0727$ worse.

A term that raises every biological axis and every cost axis when removed is paying for mixing in biology, which makes it the same kind of coefficient as $w_{\mathrm{kl}}$, one that moves the model along the trade-off rather than expanding it. Its arrow in Supplementary Fig. 17 runs along the frontier models’ own line. Notably, cell family improved when the term was removed, which a term named for cell similarity should not allow, so what it holds together is the mixing and not the families. The embedding shows what the cost axes summarise: Supplementary Fig. 23’s study panel has single-study territories that the base’s (main-text Fig. 4) does not.

#### The order statistics

Each group’s readout hands forward a learned summary token and eight pooled order statistics of its gene tokens, 288 numbers in all. To ask what the statistics carry, we kept the summary token alone, 32 numbers, and retrained. Parameter count is unchanged, because the model computes the statistics from the gene tokens and holds no parameters for them.

The cycle fell by 0.0962 and the sixty-way cell type by 0.0138, while cell family moved by 0.0022 and reconstruction improved, 0.3979 against 0.4024. Keeping the summary token alone is keeping a weighted average, and what a weighted average discards is the shape of a group’s distribution. On this corpus that shape carries the cycle and almost none of the cell identity, and it costs the model nothing in fit to throw away. The embedding agrees with the scalars for once: in Supplementary Fig. 25 the phase panel is the one that differs from the base and the family panel is not.

#### The DNS sentinel

To ask whether an unmeasured gene must be distinguishable from a measured zero, we replaced the sentinel for genes a study never assayed with a zero and retrained. Every scalar moved by less than 0.011 except study separation, which worsened by 0.0205, and disease, which rose by 0.0251. On the scalars this is the smallest change of the five.

The embedding disagrees. With the phase head, the adversary and the per-study normalisation all still running, the latent breaks into single-study regions where the base has a continuum (Supplementary Fig. 24, against the base’s study panel in main-text Fig. 4), and the decoder’s reliance ratio falls from 7.46 to 5.48. A neighbourhood metric is insensitive to that kind of reorganisation, which is a limit of the metric and not evidence that the component does nothing.

Our reasoning going in was backwards and the result corrected it. We expected the sentinel to suppress a study signal, and it does the opposite: marking unmeasured genes explicitly makes a panel more legible, not less, so removing the marker is what lets study identity organise the latent. What the sentinel buys is that the model never learns a gene is silent in a cell type when nobody looked at it. Absence of measurement stays distinct from a measured absence.

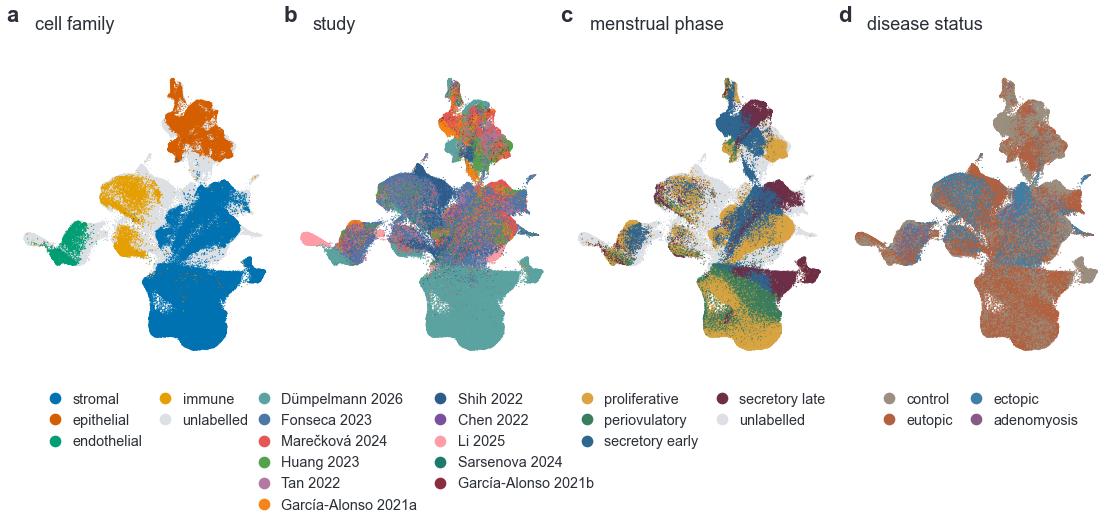

**Supplementary Fig. 18 | The model that fits the counts best is the one that has lost its inductive bias, which is why reconstruction loss is not a model-selection criterion for a representation.** Held-out (solid) and training (dotted) negative-binomial reconstruction loss per cell, per epoch, for ELAJ B_hi_ and its five single-key ablations, each line named at its right-hand end. Filled circles mark the checkpoint selected by lowest held-out loss. Random gene grouping reaches 0.3911 against the base’s 0.4024, the best held-out reconstruction of any model in this paper, and runs eighteen epochs with the smallest and most stable train-to-held-out gap of the six: a reader shown that curve alone would call it the best-regularised model here, and every one of its biological axes is worse. The head-free run is the opposite shape, lowest at epoch 0 and rising at every epoch after, while its training loss stays within 0.0009 of the base’s over the shared epochs, so the phase head costs nothing in fit and holds the gap closed from the first epoch.

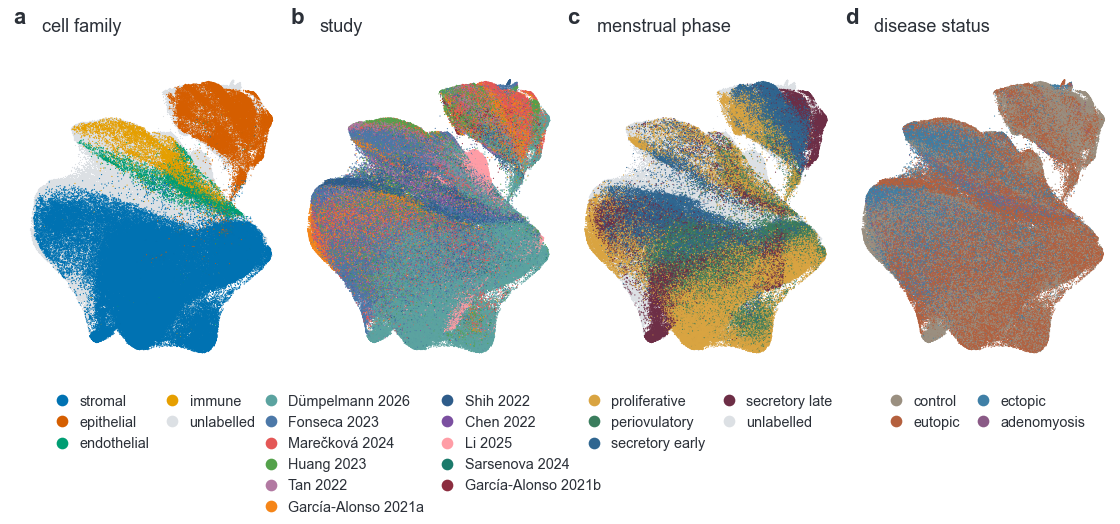

**Supplementary Fig. 19 | Checkpoint selection returned the head-free model before its cycle structure had arrived.** Per-epoch validation cross-donor cycle agreement for ELAJ B_hi_ and its five ablations, each line named at its right-hand end. Open rings mark the checkpoint selected by lowest held-out reconstruction loss, which is chosen without reference to this quantity. Removing the phase head is the one run whose selected checkpoint is its first epoch, at 0.4977, and the same run reaches 0.7488 four epochs later, so the 0.4812 reported for it in Table 20 is a floor on what the architecture retains without supervision and not a ceiling. As in Supplementary Fig. 3, this readout is $k=30$ on 19,972 validation cells rather than the benchmark’s $k=100$ on the full held-out split, and is read as a trajectory only.

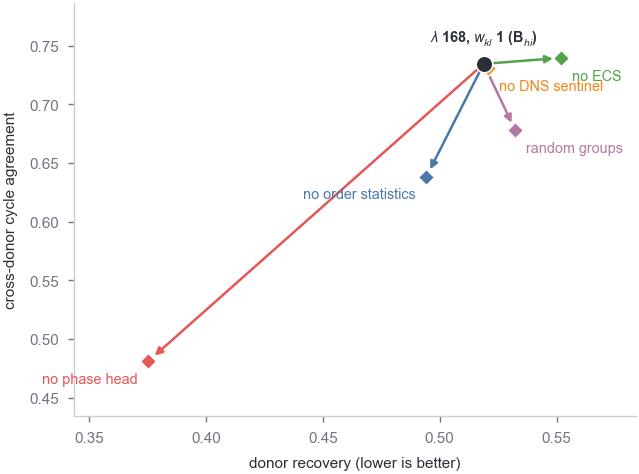

**Supplementary Fig. 20 | Taking the pathway structure away lets the decoder reach the counts through provenance instead of through the latent.** The decoder’s dependence on the sixteen-dimensional latent relative to its dependence on the study, platform and tissue covariates it is handed, in nats per gene, for every model at its selected checkpoint. ELAJ B_hi_ sits at 7.46. Random gene grouping, which holds group sizes, each gene’s position, parameter count and attention cost exactly as in the base and changes only which genes share a group, falls to 2.43, and removing the sentinel for unmeasured genes falls to 5.48. Both are the ablations whose latents break into single-study regions. A model that reconstructs better while relying on the latent less has found a cheaper route to the counts, which is the inductive-bias claim of this paper demonstrated rather than asserted.

#### What the ablations show

Overall, the five ablations separate into two kinds. The elastic cell similarity term and, in the frontier grid, the information cost move the model along the trade-off, improving biology and cost together or worsening both. The pathway grouping, the phase head and the order statistics move it off that line: each removes biological structure that the cost axes do not pay for, and the random grouping does so while fitting the counts better than any other model here. Thus the components that make this an endometrial model rather than a generic autoencoder are the three whose removal the cost axes cannot detect, and two of the three are visible only in the embedding.

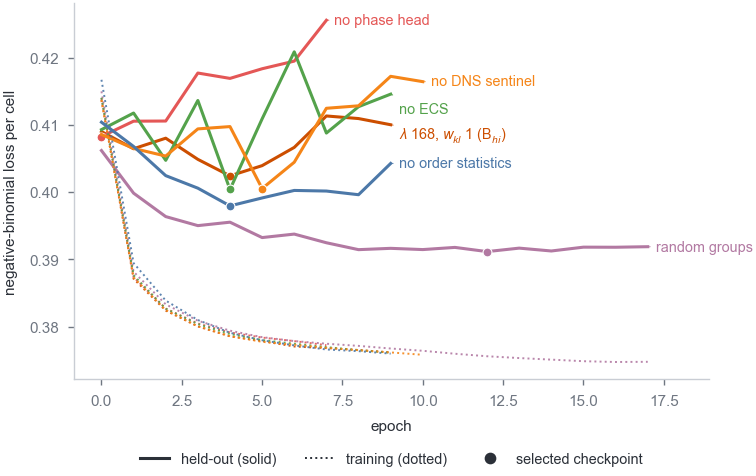

**Supplementary Fig. 21 | The random-grouping latent**, the same 400,000 cells under four colourings: **a** cell family, **b** study, **c** harmonised menstrual phase and **d** disease status. Nothing moves between the four panels except the colour, and the same cells appear in every figure of this series and in main-text Fig. 4, which is ELAJ B_hi_ and the model to read the others against. Cells lacking a label are grey. Every gene was reassigned to a random group, holding group sizes, each gene’s position, parameter count and effective gene space exactly as in the base. The family regions survive, which is consistent with cell family being saturated across every representation in Table 1, and the cycle and disease panels are where the loss sits: 0.6780 against 0.7346 and 0.2698 against 0.3364.

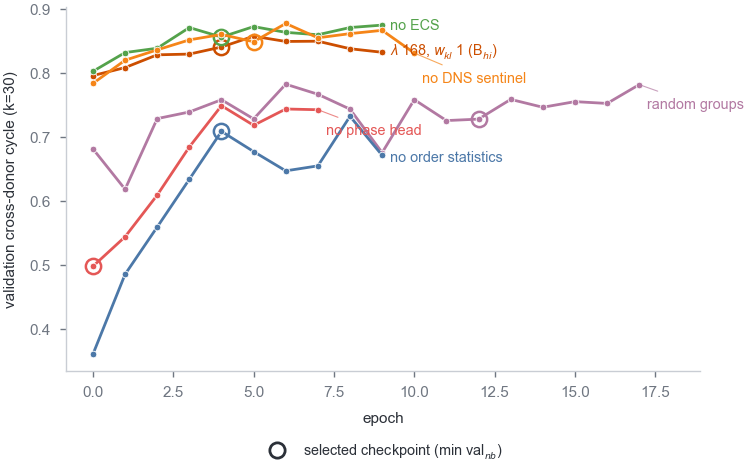

**Supplementary Fig. 22 | The head-free latent**, the same 400,000 cells under four colourings: **a** cell family, **b** study, **c** harmonised menstrual phase and **d** disease status. Nothing moves between the four panels except the colour, and the same cells appear in every figure of this series and in main-text Fig. 4, which is ELAJ B_hi_ and the model to read the others against. Cells lacking a label are grey. The supervised menstrual-phase head was given weight zero. Its phase panel is the one to compare: cross-donor cycle agreement is 0.4812 against the base’s 0.7346, so 65.5% of the chance-corrected signal survives the head’s removal and the head accounts for 34.5%. Cell family moves by 0.0026, so this is not a broken model reporting a broken number.

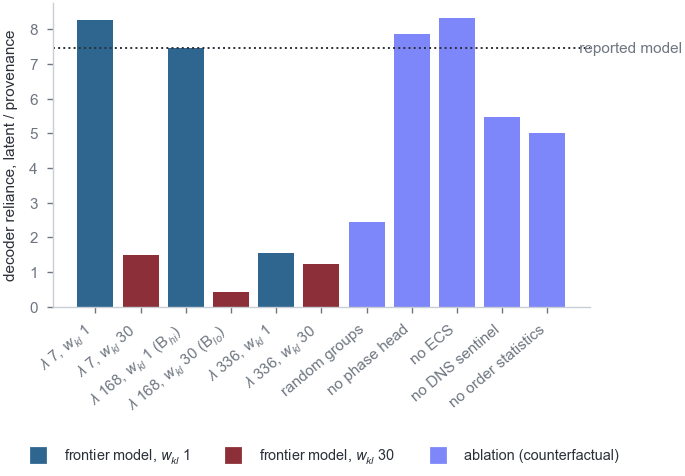

**Supplementary Fig. 23 | The no elastic cell similarity latent**, the same 400,000 cells under four colourings: **a** cell family, **b** study, **c** harmonised menstrual phase and **d** disease status. Nothing moves between the four panels except the colour, and the same cells appear in every figure of this series and in main-text Fig. 4, which is ELAJ B_hi_ and the model to read the others against. Cells lacking a label are grey. The largest weight in the objective was disabled. Its study panel carries single-study territories the base does not, which is the 0.8340 study separation against the base’s 0.7613, and every biological axis rose at the same time.

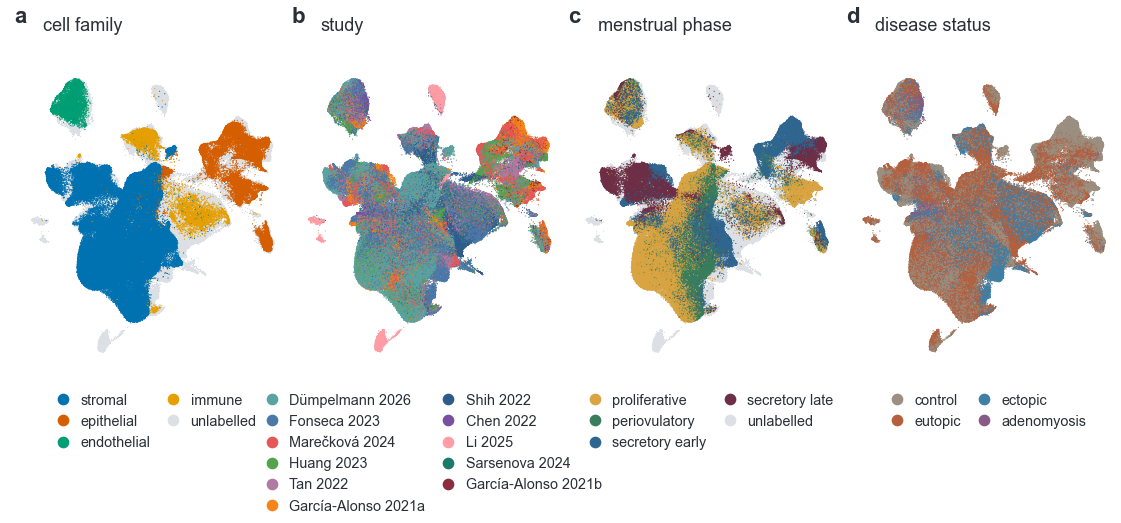

**Supplementary Fig. 24 | The no DNS sentinel latent**, the same 400,000 cells under four colourings: **a** cell family, **b** study, **c** harmonised menstrual phase and **d** disease status. Nothing moves between the four panels except the colour, and the same cells appear in every figure of this series and in main-text Fig. 4, which is ELAJ B_hi_ and the model to read the others against. Cells lacking a label are grey. The sentinel marking genes a study never assayed was replaced by a zero. Every scalar moved by less than 0.011 except study separation and disease, and the study panel disagrees with the scalars: the latent breaks into single-study regions where the base has a continuum. A neighbourhood metric is insensitive to a reorganisation of that kind.

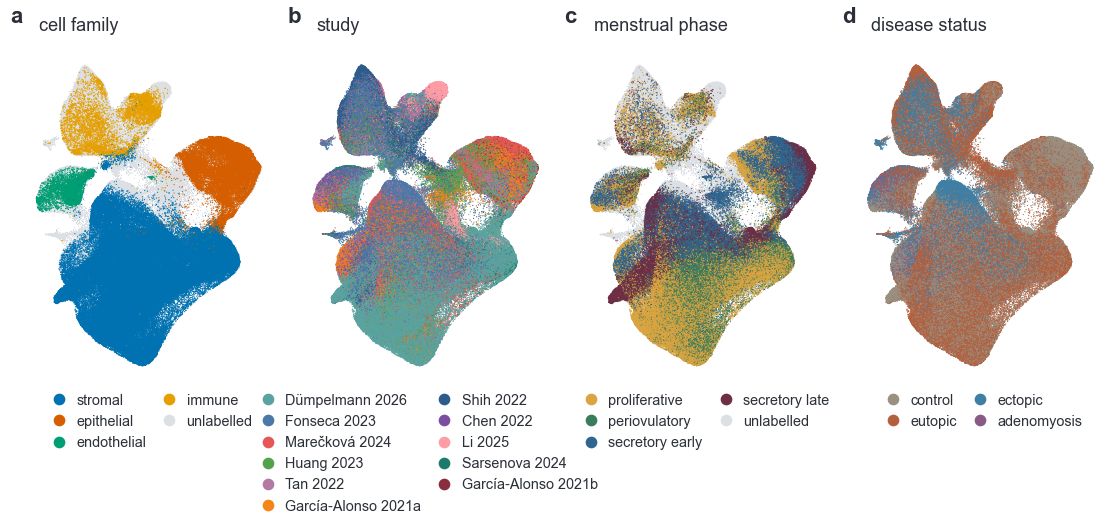

**Supplementary Fig. 25 | The no order statistics latent**, the same 400,000 cells under four colourings: **a** cell family, **b** study, **c** harmonised menstrual phase and **d** disease status. Nothing moves between the four panels except the colour, and the same cells appear in every figure of this series and in main-text Fig. 4, which is ELAJ B_hi_ and the model to read the others against. Cells lacking a label are grey. Each group’s readout was cut from a summary token plus eight pooled order statistics, 288 numbers, to the summary token alone, 32 numbers, with parameter count unchanged. The cycle fell by 0.0962 and cell family moved by 0.0022, so what a weighted average discards carries the cycle and almost none of the cell identity.

### Supplementary Note 5 Limitations

In this note we discuss limitations of this paper at length. We group them as limits of the data, limits of the estimators and limits of the claims axis.

#### Limits of the data

###### Data leakage.

One study was deposited twice, under the keys garcia_alonso_2021_a and garcia_alonso_2021_b, with the same fifteen donors under two sets of donor identifiers and fifteen shared sample identifiers. The corpus therefore holds 269 donor identifiers for 254 people, and the paper quotes 254 everywhere except where the identifier is the unit. Three consequences follow, and they differ in whether they touch a reported number.

First, the donor-level split. We reconciled identifiers before splitting for every model reported here. The loader resolves the thirty identifiers to fifteen people and assigns each person once, so the held-out set holds 70 of 254 people and no person falls on both sides of the wall. An earlier split, which predates every model reported here, did not reconcile them and placed seven of the fifteen shared samples on opposite sides (Table 23); finding that is what led us to reconcile identifiers before splitting.

Second, the whole-corpus reads. Our validation pass over all 1,577,728 cells keys on the deposited identifier rather than on the person, so the fifteen appear twice and a neighbour that is the same person under the other identifier is counted as coming from a different donor. The cross-donor estimator was built to discard exactly those neighbours, and here it cannot see them. Both deposits are control endometrium carrying a phase label and no family, severity, stage or grade, so out of the five whole-corpus cross-donor figures only the cycle is impacted.

Of the 736,312 phase-labelled cells, 110,336 (15%) belong to the fifteen people. However, error is governed by how many neighbour relations are wrongly admitted. We found this to be 1.54% of the cross-donor relations the measurement runs on. Rescoring with the identifiers resolved moves the whole-corpus cycle excess by at most 0.004. Not only is the error smaller than any inter-representation difference, it also affects all representations roughly equally.

Third, the chance rate that donor recovery is scored against. Both reads compute it over identifiers rather than people, which is 70 identifiers on the held-out split where the reported 0.5188 sits, and 269 across the whole corpus. Splitting one person into two barely moves that rate, from 0.0224 to 0.0228 on the held-out split, so the chance rate is not where the error is. What moves is the agreement itself: a cell’s neighbour that is the same person under the other identifier is counted as a neighbour from a different donor, which makes donors look harder to recover than they are. Resolving the identifiers takes held-out donor recovery from 0.4745 to 0.4810 in our own reproduction of the estimator. The figure in Table 1 is therefore flattering by roughly 0.0065, on an axis where lower is better.

**Supplementary Table 23 | The seven of fifteen shared samples that an earlier donor-level split placed on different sides of the wall.** Cell counts in parentheses. This split predates every model reported here; it is the audit that led us to reconcile identifiers before splitting.

| sample | in garcia_alonso_2021_a | in garcia_alonso_2021_b |
| --- | --- | --- |
| A30 | train (17,000) | test (376) |
| E3 | train (3,018) | val (795) |
| SAMN15049042 | val (1,958) | train (995) |
| SAMN15049043 | val (3,069) | train (990) |
| SAMN15049046 | test (2,945) | val (997) |
| SAMN15049049 | test (6,737) | train (874) |
| SAMN15049051 | train (2,025) | test (996) |

###### Label coverage.

No label in this corpus reaches half its cells, and most come from a single cohort (Table 24, Supplementary Fig. 26). That sets a ceiling on what the atlas can be asked, in three distinct ways.

**Supplementary Table 24 |** **Cells carrying each label, by study.** Donor identifiers rather than people, so the two garcia_alonso rows share fifteen donors. Six studies carry none of the eight labels.

| study | cells | donor ids | family | phase | cycle day | progesterone | pseudotime | rASRM stage | grade | cell cycle |
| --- | --- | --- | --- | --- | --- | --- | --- | --- | --- | --- |
| duempelmann_2026 | 466,176 | 60 | 465,758 | 466,176 | 466,176 | 466,176 | 449,850 | – | 466,176 | – |
| fonseca_2023 | 386,560 | 48 | – | – | – | – | – | – | – | – |
| marecko_2024 | 174,848 | 58 | 174,848 | 159,800 | – | – | – | 174,848 | – | 174,848 |
| lin_2023 | 140,032 | 13 | – | – | – | – | – | – | – | – |
| tan_2022 | 114,944 | 31 | – | – | – | – | – | – | – | – |
| garcia_alonso_2021_a | 100,096 | 15 | – | 100,096 | – | – | – | – | – | – |
| shih_2022 | 74,496 | 11 | – | – | – | – | – | – | – | – |
| wang_2022 | 49,152 | 4 | – | – | – | – | – | – | – | – |
| li_2025 | 45,312 | 6 | – | – | – | – | – | – | – | – |
| ferrero_2024 | 15,872 | 8 | – | – | – | – | – | – | – | – |
| garcia_alonso_2021_b | 10,240 | 15 | – | 10,240 | – | – | – | – | – | – |
| **all** | 1,577,728 | 269 | 640,606 | 736,312 | 466,176 | 466,176 | 449,850 | 174,848 | 466,176 | 174,848 |

It decides which questions are answerable at all. Six of the eleven studies, 782,016 cells and 115 donors, arrived with no biological annotation, so every composition claim in the paper runs on labels the model itself assigned, and the failure mode that carries is set out under *Limits of the claims axis* below. Where a label is thin the question simply cannot be put: rASRM stage reaches 11% of cells from one cohort, which is why surgical stage is read on 58 donors while disease status is read on 207.

It decides how large an effect has to be before we could see it. A label carried by few donors is scored against a wide permutation null, so the paper’s negatives on severity and grade are statements about power as much as about biology, which the next limitation takes up.

And it forces every multi-variable question to span cohorts. No cohort records cycle day, stage, grade and hormonal treatment together, so a within-cohort test of how any two of them relate does not exist here. Any such result would be a comparison between cohorts wearing the clothes of a comparison between variables.

The remedy is not more cells. A single new cohort of a few hundred donors that recorded phase, stage, treatment and a cell annotation together would answer more of these questions than another million cells of the kind already deposited, because what binds this corpus is the number of people carrying each label rather than the number of cells carrying each gene.

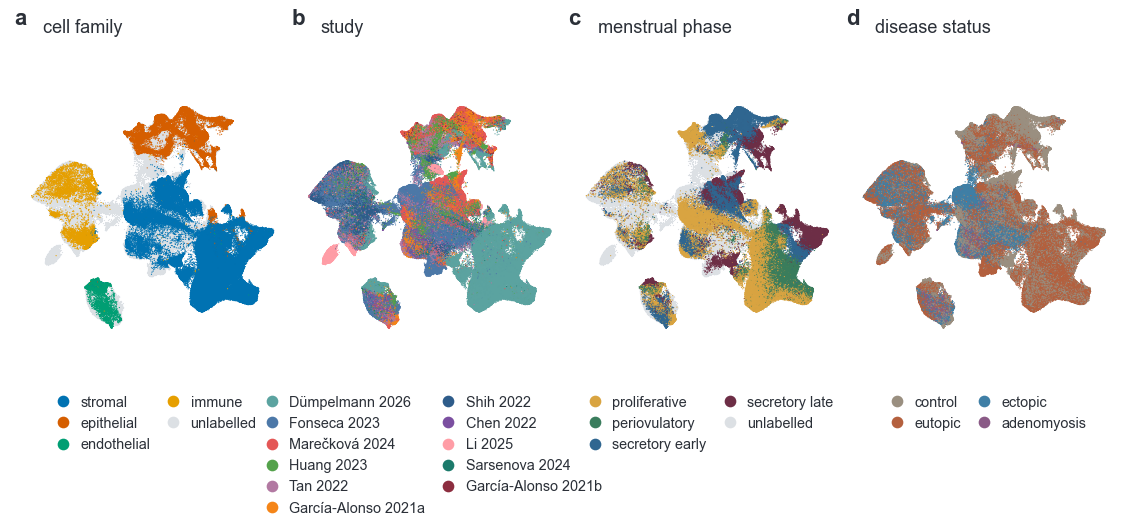

**Supplementary Fig. 26 | No label in this corpus reaches half of it, and five of the eight come from one cohort.** Each bar is one label, segmented by the studies that supplied it and measured against all 1,577,728 cells (dotted rule). Menstrual phase is the widest at 736,312 cells from three studies; cell family reaches 640,606 from two. Cycle day, serum progesterone, pseudotime and grade are duempelmann_2026 alone, and rASRM stage and cell-cycle phase are marecko_2024 alone. Six of the eleven studies, 782,016 cells from 115 donors, carry none of the eight. Coverage of this shape decides which questions can be asked rather than how precisely they are answered: a label held by one cohort cannot be replicated across cohorts, however many cells carry it.

###### The cycle day is one cohort.

Our continuous cycle trajectory rests on duempelmann_2026 alone: 466,176 cells from 60 donors contributing one sample each. We have samples from days 5 to 30, with 22 of 26 days present and days 20, 24, 25 and 28 absent (Supplementary Fig. 27). Cycle day is also the weaker of the two annotations on its own terms. It is read against a donor’s own cycle, and people have shorter and longer cycles, so the same numbered day is not the same point in the cycle from one person to the next. Endometriosis is itself associated with altered cycle length, which makes the day less reliable in exactly the donors the paper is about. We therefore lead on menstrual phase rather than on day. No conversion is involved: every cohort that supplies a phase supplies its own, from its own staging column, so phase is three cohorts’ independent judgements rather than our arithmetic on one cohort’s days. What that leaves is a different and smaller exposure, which is that those three cohorts staged their samples to their own definitions, and we have assumed those definitions agree.

What the one cohort does allow is a test of the cycle from outside it. A single linear direction in the latent, fitted to the phase labels of marecko_2024 and garcia_alonso_2021 alone, orders duempelmann_2026’s 60 donors by the cycle day the clinic recorded (Spearman $\rho$ = 0.7565, $P$ = 2.7 $\times$ 10${}^{-12}$) and by serum progesterone ($\rho$ = 0.8435, $P$ = 2.7 $\times$ 10${}^{-17}$; Supplementary Fig. 28). Neither variable was ever an input to the model or to the fit, so the day’s limits above bound how precisely the cycle can be read, not whether the latent holds it.

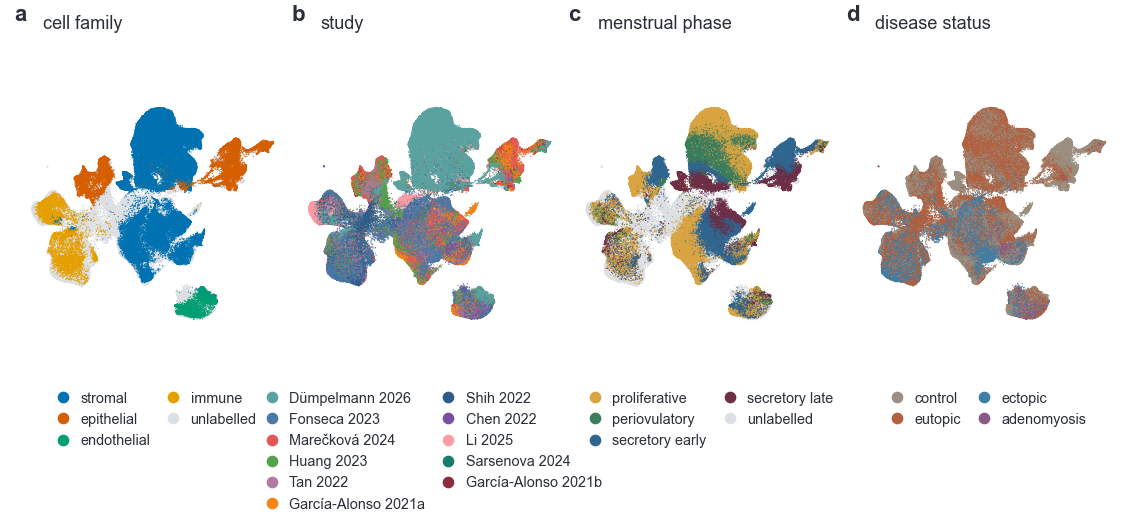

**Supplementary Fig. 27 | The continuous cycle axis rests on sixty donors from one cohort, sampled once each.** Donors per cycle day in duempelmann_2026, the only study in the corpus that records one, spanning days 5 to 30. Shaded columns with a cross are the four days on which no donor was sampled. Because each donor contributes a single sample, a cycle day is a between-donor contrast and not a trajectory followed within anyone, and cycle length varies between people and is altered by endometriosis, so the same numbered day is not the same physiological point in every donor.

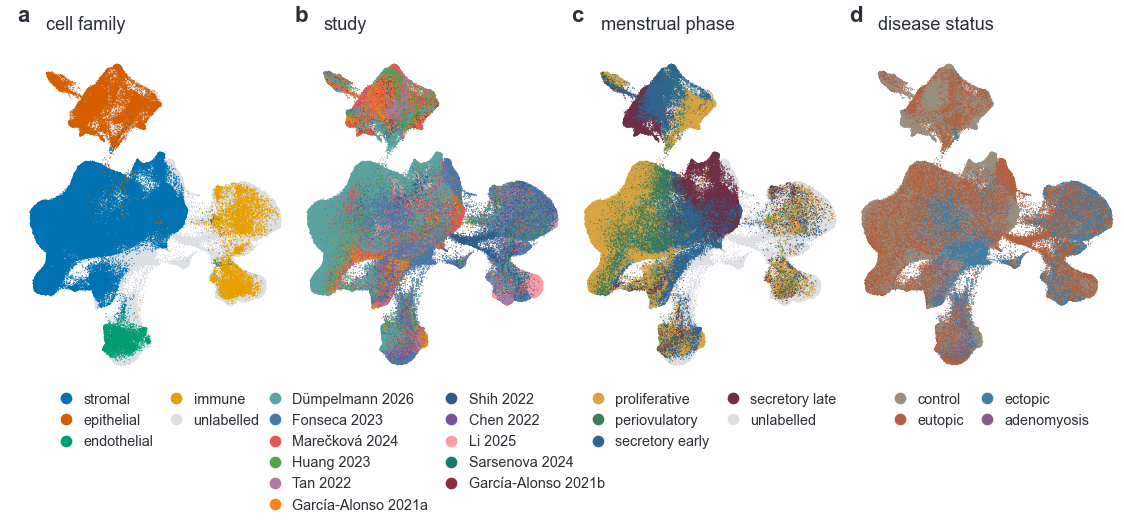

**Supplementary Fig. 28 | The cycle axis orders a cohort it was never fitted on.** Each point is one of the 60 duempelmann_2026 donors: the median position of its cells on the cycle axis against the cycle day recorded by the clinic (**a**) and against serum progesterone (**b**), coloured by the donor’s own phase label. The axis is the first linear discriminant of menstrual phase over the sixteen-dimensional latent of ELAJ${}_{B hi}$, fitted on marecko_2024 and garcia_alonso_2021 only and oriented along rising cycle day. Within the periovulatory label alone the axis still orders donors by day ($\rho$ = 0.6421, $P$ = 0.0041, 18 donors). Main-text Fig. 4f draws the same axis over the whole embedding.

###### One study is follicular fluid labelled as endometrium.

li_2025 is a single-cell atlas of pre-ovulatory follicular fluid collected at oocyte retrieval^18^. It entered the corpus labelled as endometrium and we conditioned the model accordingly. Tissue is a decoder covariate, so relabelling the data would have meant retraining, and we report the label as it was given. It is 45,312 cells, 2.87% of the corpus, from six donors, three control and three eutopic, where control marks follicular fluid from a male-factor infertility patient and eutopic follicular fluid from an ovarian endometriosis patient. Specifically, 2.87% of the disease axis carries different semantics from the other 97%, its cycles are hormonally stimulated, and it is a fluid aspirate where every other study is a tissue section. It contributes no cell-family and no phase labels, so the cycle and cell-type results are untouched. It is also the one study whose transferred composition we know to be wrong, because granulosa cells have no endometrial counterpart and the transfer absorbs them into the stromal family.

###### Hormonal treatment is inconsistent across cohorts.

Most of tan_2022’s thirty-one participants were on hormonal treatment at sampling, and duempelmann_2026 excluded treated participants by design. Treatment is not a column in any deposit, so we cannot condition on it, and any contrast that spans both cohorts inherits the inconsistency.

###### Lesion epithelium is confounded with dissociation.

Epithelial cells are 6.6 times rarer in lesion tissue than in eutopic endometrium, 0.147 against 0.022 of a donor’s cells, $P<0.0001$ over 151 donors (Supplementary Note 3). The study that reports the same direction attributes it to cell loss during dissociation of fibrous lesion tissue^14^. Nothing in this corpus separates protocol from biology on that contrast, and we report the result with its source’s caveat attached.

###### One cohort’s claims cannot be tested at all.

The deposited shih_2022 cells are eleven donors, all with disease^17^. Its four claims are case against control and include the largest effect sizes reported anywhere in the corpus, two at $P<{10}^{-16}$. Its controls and its symptomatic-undiagnosed arm are not in the corpus, so we can test none of the four.

#### Limits of the estimators

###### The permutation null is unstratified.

We build the null for every cross-donor value by reassigning the donor-to-label map across all donors at once and rescoring the fixed neighbour graph. Reassigning across all eleven studies breaks the link between a label and the study that carries it, so the null never sees whatever study structure remains in the latent. If study were fully removed the concern would be void. It is not fully removed, and the bound on how much it can matter is unkown. The correct fix is a permutation stratified within study, which keeps all 254 people and the label-to-cohort link together. We found that the size of this corpus to be a limiting factor to building it. The advantage gained by collation of data would be lost by stratification. Therefore, we did not build it.

###### A negative result here is a statement about donor count.

Our permutation null reassigns labels to donors, so its width is set by how many donors carry the label and by nothing else. At 16 donors that width reaches 0.42 on the excess scale, which is wider than any value the paper reports on any axis. A label carried by 16 donors could therefore fail its null while separating the latent perfectly, and nothing in the measurement would distinguish the two. The same label read over 118 donors is scored against a null of 0.09.

This is why every negative in the paper is quoted with its null beside it rather than with a $P$ alone, and why the four that matter are phrased as undetectable at this donor count rather than as absent: grade, held-out stage, and severity among patients on both reads. Each of those four is read over fewer donors than any negative we are willing to state, and Supplementary Fig. 29 puts every label on the one curve that governs them all. The curve, rather than any single width, is what says what a larger corpus would buy: donors are the axis the null narrows along, and cells are not.

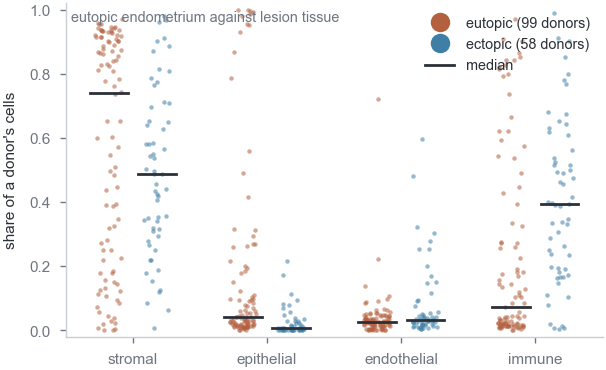

**Supplementary Fig. 29 | What a negative result can mean is set by donor count alone.** The permutation null’s 95th percentile against the number of donors carrying each cross-donor label of ELAJ B_hi_. Each label is joined across the scopes it is measured on, held out and whole corpus, so one line is one label’s null narrowing as donors arrive. The null reassigns labels to donors and nothing else, so cells do not enter: at 16 donors the 95th percentile reaches 0.42 on the excess scale, wider than any value this paper reports on any axis, and the same label read over 118 donors is scored against 0.09. A label on the left of this figure could separate the latent perfectly and still fail its null.

###### Disease agreement is partly a readout of donor memorisation.

Across the ten representations in Table 1, cross-donor disease agreement tracks donor recovery at Spearman $\rho=+0.721$, $P=0.019$, while cross-donor cycle agreement does not, at $+0.176$ and $P=0.627$ (Table 25). Disease status is constant within a donor and the pooled contrast spans studies whose base rates differ, so a representation that remembers donors is handed part of the label. This is a caveat on every disease number in the paper including our own. Notably, the cycle axis does not have this property, and that is what makes the frontier’s biological axis credible.

**Supplementary Table 25 | Spearman rank correlations across the ten representations of Table 1.** Disease agreement follows donor recovery; the cycle does not.

| x | y | Spearman $\rho$ | $P$ |
| --- | --- | --- | --- |
| width | cycle agreement | $-$0.650 | 0.042 |
| donor recovery | disease agreement | 0.721 | 0.019 |
| donor recovery | cycle agreement | 0.176 | 0.627 |
| donor recovery | cell-family agreement | 0.409 | 0.241 |

###### Representation width is not matched.

ELAJ has sixteen dimensions, and we ran the comparisons at their published widths, 16 for principal components, scVI and scANVI, 50 for Harmony, 100 for Scanorama and 128 to 3,072 for the foundation models. The bound on what this can explain runs the other way. Across the ten, width is negatively associated with cross-donor cycle agreement, $\rho=-0.650$, $P=0.042$ (Supplementary Fig. 30), and a sixteen-component principal component decomposition recovers the cycle better than scGPT at 512 dimensions, 0.6457 against 0.4869. Width-matched companions, a sixteen-component decomposition of each wide embedding scored under the same protocol, would settle it directly. We did not run them.

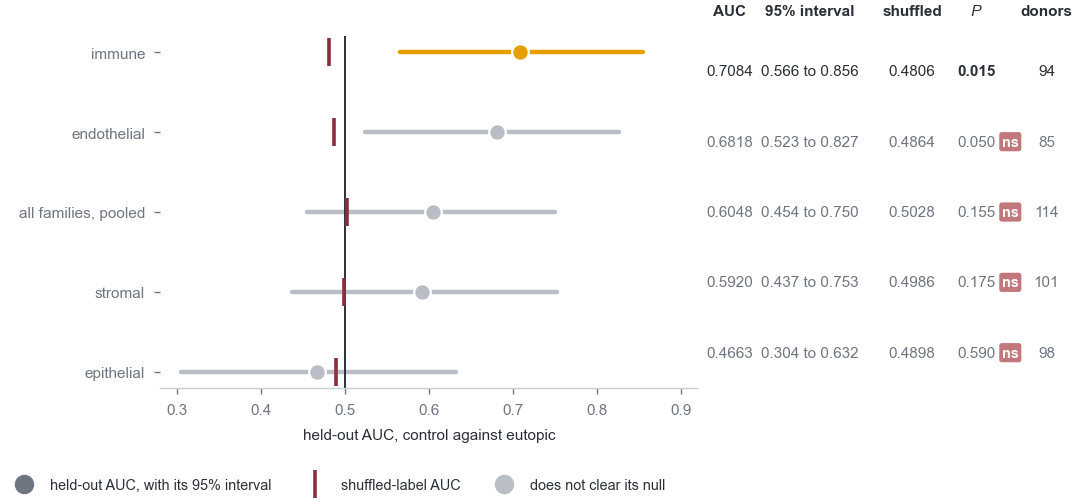

**Supplementary Fig. 30 | Wider representations recover the cycle less well, so unmatched width does not explain ELAJ’s result.** Cross-donor cycle agreement against representation width for the ten representations of Table 1, width on a log axis, with the Spearman rank correlation inset. The association is negative, $\rho=-0.650$ at $P=0.042$ over $n=10$, which runs opposite to the direction a width advantage would take: a sixteen-component principal component decomposition reaches 0.6457 where scGPT at 512 dimensions reaches 0.4869 and scFoundation at 3,072 reaches 0.6447. The bound this places is one-sided. It rules width out as the explanation of our figure; it does not establish what width would do if it were matched, which would need a sixteen-component companion of each wide embedding scored under the same protocol.

###### Every configuration is a single run.

We trained each of the six frontier models and the five ablations once, all at seed 24, so no configuration reported here has a seed replicate and run-to-run variation is not measured anywhere in the paper. The consequence is that a small difference between two arms cannot be told apart from a difference between two initialisations of one arm, and it binds on the ablations rather than on the frontier. Removing the sentinel for unmeasured genes moves five of the nine axes by less than 0.004, which is a difference we cannot currently certify as larger than nothing, whereas the effects the paper actually argues from are an order of magnitude bigger. The experiment that bounds it is a second seed of ELAJ B_hi_ differing from the reported model on the seed alone, and two runs would give a range rather than a standard deviation.

#### Limits of the claims axis

###### Beyond two studies the cell families are predictions.

Almost every published composition claim concerns a cell type in a study that did not label it, so the claims axis rests on cell families transferred from the two annotated studies to the other nine (main Methods, *Label transfer*). Nothing in the transfer reads disease status.

**Supplementary Table 26 | Validation of the cell-family transfer.** The two cross-study rows predict one annotated study from the other; the two li_2025 rows are the out-of-tissue test, the second of them a group for which no correct answer exists. Balanced accuracy weights the four families equally.

| test | accuracy | balanced | majority baseline |
| --- | --- | --- | --- |
| marecko_2024 $\to$ duempelmann_2026 | 0.9862 | 0.9596 | 0.8805 |
| duempelmann_2026 $\to$ marecko_2024 | 0.9845 | 0.9640 | 0.5252 |
| li_2025 immune, out of tissue, called immune | 0.9969 | – | – |
| li_2025 granulosa, no counterpart, called stromal | 0.9874 | – | – |

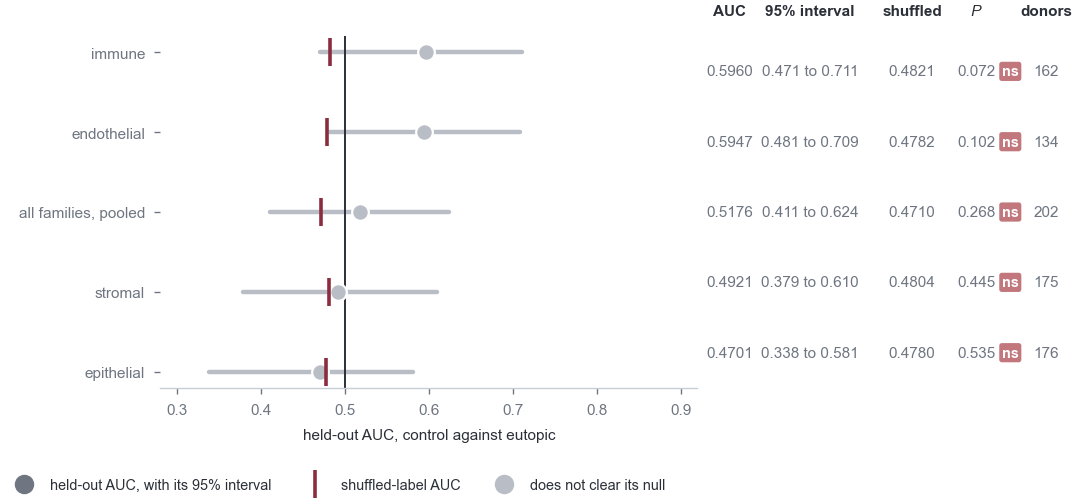

**Supplementary Fig. 31 | The cells the transfer cannot answer for are not the distant ones, so no distance threshold finds them.** Distribution of the mean distance to the 25 nearest annotated cells, for li_2025’s 15,056 granulosa cells, which have no counterpart in an endometrial vocabulary, for its 30,207 immune cells, which do, and for all 937,122 other transferred cells. Granulosa cells sit closer to the reference on average, at 1.514, than the correctly called immune cells at 1.712, with everything else at 1.528. A rejection rule cutting at any distance therefore discards more correct calls than errors, which is why the transfer is reported as accurate about what a cell is and silent about whether the question was answerable.

Across the study barrier the transfer is accurate and the number that shows it is the balanced accuracy, because the two annotated studies have very different compositions: duempelmann_2026 is 88% stromal and marecko_2024 53%, so inheriting the source’s prior alone would score 0.8805 in one direction and 0.5252 in the other. Predicting each study from the other gives 0.9596 and 0.9640 balanced (Table 26), against 0.970 and 0.996 when a third of each study’s own donors are held out, so crossing the study barrier costs almost nothing. The edge case is what bounds the method. li_2025 is follicular fluid and brought its own cell types, which makes it the only out-of-tissue test we have: its 30,207 immune cells were called immune at 0.9969 in the final transferred labels, against 0.9966 in the validation run before transfer (main Methods, *Label transfer*), so immune identity transfers across tissue, while its 15,056 granulosa cells have no counterpart in an endometrial vocabulary and 0.9874 of them were called stromal. A family the reference does not contain is not flagged. It is absorbed into whichever family it most resembles, and no quantity the transfer produces can be thresholded into catching it. Distance runs the wrong way, with granulosa cells sitting closer to the reference than li_2025’s correctly called immune cells (Supplementary Fig. 31), so every distance cut discards more correct calls than errors; and the strictest vote rule, which demands all 25 neighbours agree, rejects 11.9% of granulosa cells while losing 0.4% of the immune calls and leaves the rest confidently stromal.

So the transferred labels can be asked what a cell is, and they cannot be asked to count families in a tissue whose cell types the reference may lack. That condition holds in ovary, peritoneum, myometrium and follicular fluid, which is where the ectopic and adenomyosis donors are, and it is why the lesion composition test carries a warning the endometrium tests do not (Supplementary Note 3). The error has a direction, and on the one result it could affect it runs against us rather than for us: mesothelial cells line the peritoneum, have no endometrial counterpart, and would be pushed into the epithelial or stromal family, which would raise the epithelial share in lesions, and the share we report is lower.

The same gap shows up as a number we cannot interpret. We report the immune disease direction at 118 donors with the studies’ own labels, held-out AUC 0.7084 at $P=0.015$ over 94 donors, rather than at 207 with transferred labels, where the same procedure gives 0.5960 at $P=0.072$ over 162 donors (Supplementary Note 3). Immune stays the strongest compartment and keeps its sign at the larger count, but the signal does not strengthen with scale. Two explanations are not separable here: transferred labels add noise, or the nine added studies are heterogeneous in ways the two annotated ones are not. Neither number should be quoted alone.

###### The stromal direction does not generalise.

Inside stromal cells the held-out disease AUC is 0.5920 at $P=0.175$, so there is no stromal direction to push through the decoder. Three of the four gene-level predictions made by the largest prior atlas concern decidualised stromal cells and we cannot test them here. The fourth, IGF1 rising in macrophages, we can test and it agrees, at rank 285 of 15,496 towards disease^12^.

###### The vocabulary is coarser than some claims.

Our forty-four pathway groups are cut from Reactome^21^ and GO^22^ with 250 to 500 genes each (Supplementary Note 6). Respiratory electron transport and ATP synthesis is a group of its own. However, glycolysis, HIF-1 signalling, glutathione metabolism and AMPK signalling fall inside merged metabolism groups, and steroid signalling, iron handling and senescence have no group of their own. A claim made at the resolution of one of those pathways^14,18^ cannot be tested on a group that merges it with others. This limitation follows from how the groups were cut (Methods, *Pathway gene grouping*) and from the group size the two sizing constraints leave, which Supplementary Note 6 derives: a median of 342 genes is what makes the parameter budget and the effective gene space meet, and at that size a group spans more than one named pathway.

#### Impact of limitations

Overall, two of these limitations move a number the paper quotes and the rest bound what the paper can be asked. The duplicated identifiers raise the whole-corpus cycle figure by about one part in a hundred and flatter held-out donor recovery by a similar amount, which is why both are stated with the size of the effect rather than as a risk. The donor count behind each permutation bounds every negative result, which is why we report the null’s width beside each one rather than a $P$ alone.

The remaining items are limits on scope rather than on accuracy: forty-four pathway groups that merge the pathways some claims name, one cohort carrying a cycle day, one cohort whose controls were never deposited, a cell-family transfer that is accurate about what a cell is and silent when a cell type is missing from its reference, and a label coverage that decides which questions can be put at all. None of them is a defect we could have designed away at this corpus size. Each of them names an experiment that a cohort annotated for more than one variable at a time would make possible, which is a cheaper thing to ask the field for than more cells.

### Supplementary Note 6 The gene-group sizing

ELAJ reads a cell as 44 groups of genes rather than as 15,496 separate measurements. Three numbers fix that reading: $D$, how many genes are modelled at all; $K$, how many groups they fall into, equivalently the median group size $G\approx D/K$; and $d$, the dimension each gene occupies inside its group. This note says why those three were set where they were, which is a decision taken before training and not adjusted since.

#### Optimised variables

Parameter count is bound by the size of the corpus. With 1,577,728 cells a model of 1,883,986 parameters is just over one parameter per cell. While foundation models have been known to go over two parameters per cell, most are closer to one^23–25^. Thus, parameter count is the first variable to optimise.

The second quantity to optimise here is the dimension of the space that the genes are interpreted in. The architecture institutes that each group carries its own identifier. An architecture without this rule, $d$ is the maximum possible gene space. Therefore, a gene’s representation inside group $i$ is orthogonal to every representation inside group $j\neq i$. The gene space is thus block diagonal, and the rank of a block diagonal matrix is the sum of the ranks of its blocks. With $K$ groups of $d$ dimensions each, the effective gene-space dimension is

$$d_{\mathrm{eff}}=d\cdot K=\frac{d\cdot D}{G}.$$

(1)

A gene can be identified along $d_{\mathrm{eff}}$ dimensions making this comparable to gene embedding width in other models. gene2vec and the embedding tables of the pretrained single-cell models place a gene in 512 dimensions; Equation 1 is what we have to put beside that figure.

#### Independent variables

The cost of a transformer token inside each group is quadratic in the width of its tokens^26^. That implies that parameter count grows with $d^{2}$. From Equation 1, effective gene space grows with $d^{1}$. So raising $d$ buys representational capacity linearly and cost parameters quadratically.

On the other hand, $G$ is inversely proportional to $d_{\mathrm{eff}}$, through $K=D/G$ in Equation 1. The effect of $G$ on number of parameters can be found by:

$$P(D,G,d) = \underset{\text{gene embedding}}{\underset{⏟}{D\cdot d}} + \underset{\text{group encoders}}{\underset{⏟}{\frac{D}{G}\cdot e(d)}} + \underset{\text{everything downstream}}{\underset{⏟}{C(d)}}.$$

(2)

Each gene out of $D$ holds one embedding vector of width $d$ regardless of the group it is placed in. So the first term does not depend on the grouping at all. The groups are encoded by $K=D/G$ independent transformers rather than one shared encoder, so the second term is the only one that sees $G$. Notably, each group-level transformer, $E(d)$ in Equation 2, is quadratic in $d$ because the cost of a transformer layer is quadratic in token dimension. Everything after the group encoders reads a fixed-width aggregation, so $C(d)$ can be safely assumed constant in $G$.

Setting Equation 2 beside Equation 1 reveals the nature of the optimisation problem. Halving $G$ doubles $d_{\mathrm{eff}}$ and doubles only a part of $P$. Doubling $d$ also doubles $d_{\mathrm{eff}}$, but it doubles the first term and quadruples the second term in $P$. It also affects the rest of the model through $C(d)$. In essence, capacity and cost move together in $G$ and against each other in $d$. **So group size, not token width, buys representational capacity cheaply.** Supplementary Fig. 32 shows the cost half of that alone: parameter count against group size, at three gene counts and four token widths, with the four-million ceiling drawn across it. Every curve falls as $1/G$ and the spacing between them widens with $d$, which is the two terms of Equation 2 separating. Supplementary Fig. 33a then puts cost and capacity on the same axes, where the two fall together as $G$ rises rather than trading against each other.

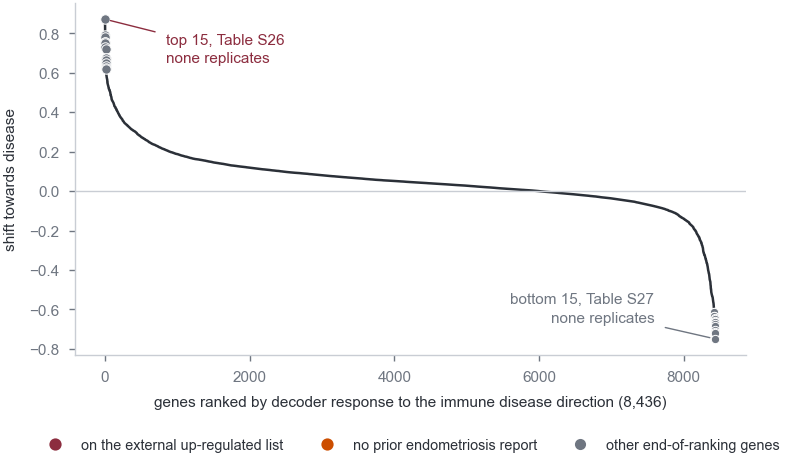

**Supplementary Fig. 32 | Parameter count against group size, across gene counts and token widths.** Every point is a model built at that configuration and counted, not a formula evaluated. The dashed line is the four-million ceiling of Constraint 1. Parameter count falls as $1/G$ because only the group-encoder term of Equation 2 sees the grouping, and it rises steeply in $d$ because that term is quadratic in token width.

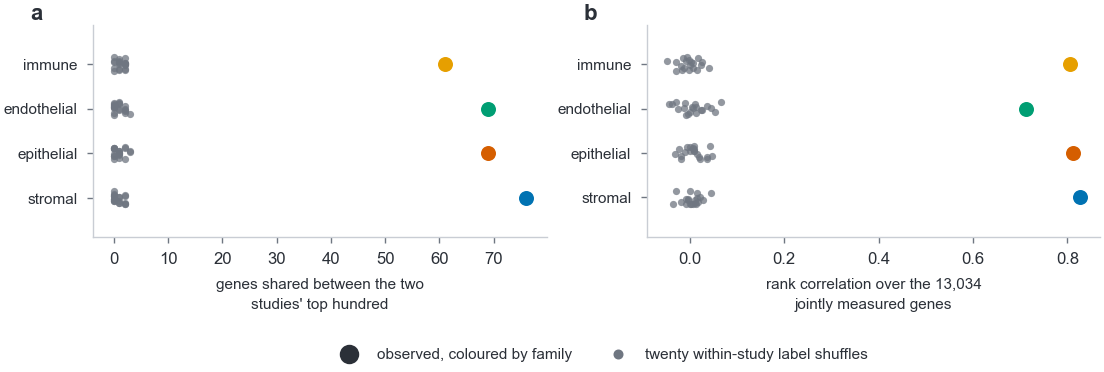

**Supplementary Fig. 33 | The two quantities together, and the band they leave.** **a**, At the shipped gene count $D=15,496$, parameter count (solid, left axis) and effective gene-space dimension (dashed, right axis) both fall as $G$ rises. Cost and capacity move together in $G$, which is what makes group size the cheap lever; the two dotted lines are the four-million ceiling and the 512-dimension floor. **b**, The group sizes each token width actually permits once both constraints are applied, from Equations 3 and 4. The shaded strip is the 250 to 500 bound applied to each individual group during construction. ELAJ is marked at $G=D/K=352$, where the median group holds 342 genes.

#### Constraints

Two constraints were set on the system in advance via estimation

1. **Fewer than four million parameters**, as a bound set by corpus size. The corpus is fixed at 1,577,728 cells and a larger model is at a much greater risk of overfitting.
2. **An effective gene-space dimension above 512**, because 512 is where the field’s gene embeddings sit. A grouped representation whose effective dimension fell below that would have a coarser understanding of a given gene than the field standard. This would likely not be recoverable through higher parameter count.

**Group size bounds.** Group size can be bounded logically on both sides, and both bounds fall out of the two constraints rather than out of a search. That is deliberate: group sizes are not fixed quantities, so an optimisation over them would be as approximate as the reasoning and considerably less legible.

**Above**, the binding constraint is the effective dimension. Rearranging Equation 1, requiring $d_{\mathrm{eff}}>512$ is requiring

$$G < \frac{d\cdot D}{512}.$$

(3)

At $D=15,496$ this caps the median group at about 970 genes for $d=32$ and about 1,940 for $d=64$, so the floor on effective dimension alone rules out the coarse groupings regardless of anything biological. The biological reading points the same way and is the stronger of the two: a larger group has had to admit more dissimilar genes, and the inductive bias the architecture rests on is the claim that a group is a coherent object. That claim weakens monotonically in $G$.

**Below**, the binding constraint is the parameter budget. The group-encoder term in Equation 2 grows as $1/G$, so shrinking the group raises parameter count without bound, and the ceiling $P<4\times{10}^{6}$ becomes

$$G > \frac{D\cdot E(d)}{4\times{10}^{6}-Dd-C(d)}.$$

(4)

Fitting Equation 2 to a sweep of models built and counted at each configuration recovers both terms, and two things about the fit matter more than its values. The form holds to $R^{2}=0.9999$, and $E(d)$ comes out independent of $D$, which is what the architecture predicts of a per-group cost. Table 27 carries the fitted terms and the band each token width permits.

**Supplementary Table 27 | The terms of Equation 2, measured, and the band each token width permits.** Fitted from models built and counted at 160 configurations; the shipped configuration reproduces at 1,883,986 parameters. Bounds are Equations 3 and 4 at $D=15,496$.

| $d$ | $E(d)$ | $C(d)$ | permitted $G$ |
| --- | --- | --- | --- |
| 16 | 7,671 | 172,713 | 33 to 484 |
| **32** | **27,579** | **172,400** | **128 to 968** |
| 48 | 59,786 | 171,072 | 300 to 1,453 |
| 64 | 104,293 | 164,631 | 568 to 1,937 |

At the shipped token width Equation 4 gives $G>128$.

**So at the shipped token width the parameter ceiling is not the binding constraint**; the construction’s own floor of 250 genes per group is stricter than anything the budget requires, and the bound that does bite is the one above. A second bound sits beside it and is not numerical. A very small group is a very strong commitment to the annotation being the right decomposition of the biology. The model is being asked to find a better representation than the annotation already encodes, and for a disease as under-studied as endometriosis a very fine grouping leaves it little room to.

**What the two inequalities leave.** Equations 3 and 4 bound the median group size from both directions at any given $d$, and the band they leave is wide. Within that band, referring to Supplementary Fig. 32 and Supplementary Fig. 33b we have a rough estimate of what a gene group should look like. During construction, each individual group is held between 250 and 500 genes so that no group is too small to summarise or too large to mean anything, and the median that falls out is 342. The shipped configuration sits inside the feasible band rather than at either edge of it.

#### What was built

Groups are cut from Reactome first and from GO biological process on the residual, with a minimum group size of 250, a maximum of 500, and genes in neither hierarchy dropped. The construction is given in full in the main Methods (*Pathway gene grouping*); Table 28 gives the outcome.

**Supplementary Table 28 | The shipped vocabulary.** Recomputed from the vocabulary ELAJ was trained on, not from an earlier build. The full gene-to-group assignment is Supplementary Data 5.

| Quantity | Value |
| --- | --- |
| Corpus gene union | 30,962 |
| Claimed by Reactome | 10,114 genes, 28 groups |
| Claimed by GO from the residual | 5,382 genes, 16 groups |
| Dropped, in neither hierarchy | 15,466 |
| Genes modelled ($D$) | **15,496** |
| Groups ($K$) | **44** |
| Token dimension ($d$) | **32** |
| Smallest group | 247 genes |
| Median group | 342 genes |
| Mean group | 352 genes |
| Largest group | 493 genes |
| Effective gene-space dimension ($d\cdot K$) | **1,408** |
| Model parameters | **1,883,986** |

**Both constraints are met.** The model carries 1,883,986 parameters against a ceiling of four million, and its effective gene space is 1,408 dimensions against a floor of 512. Notably, a representation that reads a cell through 44 pathway groups is close to three times larger than a standard 512-dimensional embedding. Consequently, the model has more room to understand each gene before it compresses its understanding of a cell in the latent space.

**Half the corpus union is dropped**: 15,466 of 30,962 genes appear in neither hierarchy, and they are excluded on the ground that a gene with no hierarchical annotation cannot be placed in a group that means anything. It is a large exclusion and it is a bet, in the same direction as every other choice here: the model can only find structure among genes somebody has already annotated. The smallest group holds 247 genes against a stated floor of 250, because the floor is applied during the cut and it prefers one group marginally below the limit than one group marginally above. The reason being that attention scales quadratically in group size so 2 smaller groups is a better bargain than one large group.

**Quantifying the grouping.** The argument above is a design argument, made before training. The ablation in the main text is what tests it: replacing the 44 groups with random groups of identical sizes, parameter count and gene space degraded every biological axis and disease status most of all, while *improving* held-out reconstruction to the best figure in the project.

### Supplementary Note 7 Size bucketing of gene groups

Each gene group is read by its own transformer, with its own weights. At a token width of 32 every matrix product inside one of these transformers is small enough that launching it costs more than computing it, so running the 44 groups one after another leaves the processor mostly idle. We therefore stacked the groups’ weights and computed several groups in one batched call. A batched call needs one sequence length, so every group in it is padded with empty positions up to the longest. Attention costs grow with the square of sequence length, so the padding is expensive: run as a single block, 46.7% of the attention arithmetic would be spent on empty positions (Supplementary Table 29).

We instead sorted the groups by size and divided them into four buckets, each padded only to its own longest group. The division is the one that minimises the total padded attention work,

$$W=\sum_{b} n_{b}L_{b}^{2},$$

(5)

where $n_{b}$ is the number of groups in bucket $b$ and $L_{b}$ its padded length, the size of its largest group plus the one learned summary token. Once the groups are sorted by size, an optimal division can always be taken as contiguous runs of the sorted list, so the exact minimum of equation (5) is found by a dynamic program over the cut points rather than approximated by splitting the list evenly. In the reported vocabulary the four buckets hold 9, 14, 13 and 8 groups, and the share of arithmetic spent on padding falls to 12.9%. Each further bucket would remove less than the one before.

Bucketing changes the order in which groups are computed and nothing else. Each group keeps its own weights. Padded positions are masked as keys, so no gene attends to them, and they are never read as outputs, so the eight pooled summary statistics are computed over a group’s real genes only. A test in the code base copies one set of weights into the bucketed and the unbucketed encoder and requires the two to give the same output for every group. The implementation can also drop the mask, and with it reach the fused attention kernel^27^, for a bucket whose groups are all one size. No bucket in the reported vocabulary is uniform, so every bucket carries a mask and the saving is in arithmetic alone.

**Supplementary Table 29 |** **The size buckets of the reported model.** Padded length includes the learned summary token. Arithmetic on padding is the share of padded attention work, $n_{b}L_{b}^{2}$ summed, spent on empty positions. Generated by running the model’s own partition on its vocabulary, and checked against the partition the training run recorded.

| Bucket | Groups | Genes per group | Padded length | Arithmetic on padding |
| --- | --- | --- | --- | --- |
| 1 | 9 | 247–265 | 266 | 6.0% |
| 2 | 14 | 283–343 | 344 | 15.7% |
| 3 | 13 | 355–422 | 423 | 14.5% |
| 4 | 8 | 436–493 | 494 | 10.9% |
| All 4 buckets | 44 | 247–493 |  | 12.9% |
| One block, for comparison | 44 | 247–493 | 494 | 46.7% |
| *Other bucket counts* | | | | |
| 2 buckets |  |  |  | 26.8% |
| 3 buckets |  |  |  | 18.0% |
| 5 buckets |  |  |  | 9.6% |
| 6 buckets |  |  |  | 7.5% |
| 8 buckets |  |  |  | 4.6% |

### Supplementary Note 8 Hyperparameters

Supplementary Table 30 lists every setting of the model reported in the main text. The settings fall into two kinds: varied for the frontier and set during development. Information cost ($w_{\mathrm{kl}}$) and adversarial weight ($\lambda_{\mathrm{dab}}$) were varied systematically for their effects on the frontier and are detailed in the main paper. The rest were set during development, some of which are detailed below. No automated hyperparameter search was used.

**Input.** On training steps, each cell’s measured genes were hidden from the encoder at random until 12,500 remained. This number lies just under the smallest panel in the corpus, 13,144 genes, so every cell shows the encoder the same number of measured genes and a study cannot be recognised from how many genes it measured. The decoder does not predict unmeasured genes, which are set through the DNS sentinel. The token width and the 44 groups follow from the sizing argument of Supplementary Note 6.

**Objective weights.** Each term other than reconstruction was weighted so that its gradient on the latent stays below that of reconstruction. We measured these gradients after the first epoch and adjusted the weights against them, which reduced the menstrual-phase classifier’s weight from 500 to 40 and set the cell-similarity weight.

The adversary’s capacity was set by its failure mode. An earlier single-layer adversary of 64 units was beaten by the encoder without the studies becoming inseparable. Its training loss fell to 0.21, against a chance level of $\ln11=2.40$, while the cells’ nearest neighbours in the latent still came from their own study 88% of the time after balancing for study size. The encoder had learned to fool that adversary, not to remove study.

**Why the information-cost ramp is short.** By the end of the first epoch the latent already held about 44 nats per cell in development. A ramp that ends later prices information only after it has been stored, and a cost cannot then remove it. The free-bits allowance never constrained the latent, which stayed far above it throughout development.

**Learning rate and checkpoint selection.** The learning rate was raised from an initial $3\times{10}^{-4}$ during development. The checkpoint is selected on reconstruction rather than on a biological label because the validation donors are uninformative about menstrual phase: chance agreement on phase is 0.664 on the validation split, against 0.380 on the validation and test splits together. Every metric in the paper is computed on the one selected checkpoint, and every other configuration differs from it only in the settings named where it is introduced (Supplementary Note 1 and Supplementary Note 4).

**Supplementary Table 30 |** **Every setting of the reported model.** Generated from the training run’s own recorded configuration and log. KL, Kullback–Leibler divergence. The adversary’s gradient is reversed and scaled by $\lambda_{dab}$ on its way to the encoder.

| Setting | Value |
| --- | --- |
| *Input* | |
| Count scaling | log, library size scaled to 10,000 |
| Value encoding | one learned direction per gene, scaled by its count |
| Token width $d$ | 32 |
| Genes, groups | 15,496 genes in 44 groups |
| Measured genes shown to the encoder | 12,500 per cell, in training |
| *Gene encoder* | |
| Transformer layers per group | 2 |
| Attention heads | 4 |
| Dropout | 0.1 |
| Summary tokens per group | 9 (1 learned, 8 pooled statistics) |
| Size buckets | 4 |
| *Cell encoder* | |
| Transformer layers | 2 |
| Attention heads | 4 |
| Dropout | 0.1 |
| Width $d_{\mathrm{agg}}$ | 64 |
| *Latent* | |
| Gaussian dimensions | 16 |
| Circular dimensions | 0 |
| *Decoder* | |
| Width $d_{\mathrm{dec}}$ | 64 |
| Tissue, platform, study embeddings | 16, 16, 16 dimensions |
| Disease embedding | none |
| *Objective* | |
| Reconstruction weight $w_{\mathrm{nb}}$ | 1 |
| KL weight $w_{\mathrm{kl}}$ | 1 |
| KL ramp | 0 to 0.5 over the first 5% of steps |
| KL free bits | 0.25 |
| Adversary loss weight $w_{\mathrm{dab}}$, adversarial weight $\lambda_{\mathrm{dab}}$ | 0.5, 168 |
| Adversary network | 3 layers, 256 hidden units |
| Phase head weight, label smoothing | 40, 0.05 |
| Cell-similarity weight, threshold | 50, 0.8 |
| *Optimisation* | |
| Optimiser | AdamW , $\beta=(0.9,0.999)$ |
| Learning rate, weight decay | ${10}^{-3}$, ${10}^{-4}$ |
| Schedule | cosine over 20 epochs |
| Batch size | 256 |
| Gradient clipping | norm 1 |
| Precision | bf16 |
| Early stopping | held-out reconstruction, patience 5 after 2 epochs |
| Selected epoch | 4 (held-out reconstruction 0.4024) |
| *Data* | |
| Split | by donor, 70/15/15, seed 24 |
| Training seed | 24 |
| Parameters | 1,883,986 |

### Supplementary Note 9 Decoding a latent direction

The decoder turns a latent position into expected counts, so moving a cell along a latent direction and decoding it again shows which genes the direction carries. We decoded the 29,355 immune cells that the two annotated studies label as lymphoid or myeloid, from control or eutopic endometrium, from every split. Each cell was loaded with its own tissue, platform, study and library size and encoded by the selected checkpoint. Its latent was then moved one unit along the direction and decoded through the same covariates, and the change in log expected count was averaged per gene over the cells whose study measured it. A half-unit step gave the same ranking.

The covariates must be the cell’s own. The decoder multiplies each cell’s predicted profile by one number computed from the latent and the covariates together. With every cell’s real covariates that number was negative, and with the covariates set to zero it changed sign for most cells, which inverts every gene’s relative level. Two checks therefore preceded any ranking. First, every cell’s encoded latent had to match the stored latent to within 0.05, which confirms the checkpoint and the row mapping. Second, six lymphoid and six myeloid markers had to decode the right way round in labelled cells, at least five of six on each side, and all twelve did.

The direction was the study-centred control-minus-patient difference of donor means used throughout Supplementary Note 3, without removing its component along the cell-family axes. Removing that component sent the leading genes to transcripts that immune cells do not express. Genes that immune cells express below 0.1 per 10,000 reads were excluded from the ranking, because a decoded change on a gene the cells barely express has no measured counterpart. Both choices were made after the ranking was seen and before the measured-count test was run.

**Measured-count test.** The rule was fixed before the data existed. For each donor with at least 50 immune cells, their raw counts were summed and scaled as $log(1+{10}^{4} x/n)$. In studies other than the two annotated ones, immune cells were those with a measured PTPRC count above zero, a label that never passes through the latent. For each of the fifteen genes leading the ranking, the patient-minus-control difference was averaged over studies, weighted by donors, and tested by permuting labels within study 10,000 times. The claim required at least 11 of 15 genes higher in patients and a sign-test $P<0.05$, in held-out studies with at least three patients and three controls. li_2025 was excluded because its endometrium samples are follicular fluid (Supplementary Note 5). Overall, the decoding reads a direction through the model’s own decoder under the conditions it was trained on, and the test checks the result against counts the model never produced.

28.	Loshchilov, I. & Hutter, F. Decoupled weight decay regularization. in *International conference on learning representations* (2019).
